# Vanuatu is an emerging center of ant diversity and a biogeographic transition zone in the South Pacific

**DOI:** 10.64898/2026.12.04.771312

**Authors:** Kyle W. Gray, Edward O. Wilson, Donna Kalfatak, Simone C. Cappellari-Rabeling, Christian Rabeling

**Affiliations:** Department of Integrative Taxonomy and Biodiversity Insects, Institute of Biology, University of Hohenheim, Stuttgart 70599, Germany; KomBioTa – Center for Biodiversity and Integrative Taxonomy Research, University of Hohenheim & State Museum of Natural History, Stuttgart 70599, Germany; Museum of Comparative Zoology, Harvard University, Cambridge 02138, USA; Department of Environment and Conservation, Ministry of Climate Change Adaptation, Meteorology & Geo-Hazards, Port Vila 9063, Vanuatu; Department of Plant Evolutionary Biology, Institute of Biology, University of Hohenheim, Stuttgart 70599, Germany

**Keywords:** Ants, biodiversity, elevational gradient, endemism, Formicidae, island biogeography, phylogenomics, South Pacific, species-area relationship, Vanuatu

## Abstract

**Aim:** The South Pacific region consists of thousands of islands, making it one of the most geologically complex and biologically unique regions on Earth. Vanuatu is an understudied archipelago situated at a faunal crossroads in the southwestern Pacific. Our limited knowledge of Vanuatu’s biodiversity hinders a comprehensive understanding of regional biogeographic, ecological, and evolutionary patterns and processes. Here, we characterize the diversity, biogeography, and evolution of Vanuatu’s ant fauna for the first time and place it in a regional biogeographic and evolutionary context.

**Location:** Vanuatu.

**Taxon:** Ants (Hymenoptera: Formicidae).

**Methods:** We systematically sampled the islands Efate and Espiritu Santo and incorporated previous occurrence records of Vanuatuan ants. We then inferred a species-level ant phylogeny using ultraconserved element (UCE) loci to identify *in situ* divergences of endemic species, evaluate island-emergence hypotheses, and explore elevational community structure. We also used a regional species-area relationship curve to assess whether Vanuatu’s ant fauna matches diversity expectations for the region and evaluated its biogeographic position using distance-decay of Jaccard dissimilarities, Principal Coordinates Analysis, and Permutational Multivariate Analysis of Variance of regional ant assemblages.

**Results:** These analyses increased the known Vanuatuan ant diversity from 52 to 131 species and identified 49 putative endemic lineages. The UCE phylogeny revealed *in situ* divergences consistent with a minimum “terrestrial age” of Vanuatu of ∼4 Ma. Ant species richness and phylogenetic diversity peaked in mid elevations, whereas high elevations supported the greatest rates of endemism. Vanuatu’s ant fauna conforms to regional species-area expectations and biogeographic analyses of regional ant assemblages indicate that Vanuatu represents a geographically predictable transitional region.

**Main conclusions:** Vanuatu is an emerging center of ant diversity in the South Pacific shaped by recent dispersal, *in situ* speciation, and elevational structuring. Vanuatu’s position as a biogeographic transition zone highlights the archipelago’s importance for understanding South Pacific biogeography.

## Introduction

The South Pacific consists of thousands of islands that vary widely in size, topography, age, and degree of isolation, making it one of the most geologically complex and biologically unique regions on Earth (Keppel et al., 2009). The interplay of these geological factors has generated exceptionally high levels of biodiversity and endemism, much of which is now threatened due to rapid environmental change and human disturbance, making these islands priority systems for both research and conservation (Fernández-Palacios et al., 2021; Schrader et al., 2024). Island systems in the South Pacific have also played a central role in advancing ecological and evolutionary theory, most notably by contributing to the development of the Theory of Island Biogeography (TIB) (MacArthur & Wilson, 1967; Warren et al., 2015; Whittaker et al., 2017). Among the most important insights of the TIB are the roles of immigration, extinction, and the *in situ* origin of endemic lineages in shaping the species-area relationship (SAR) (Losos & Schluter, 2000; MacArthur & Wilson, 1967), the well-established pattern in which species richness increases predictably with area. Although islands in the South Pacific have long served as model systems in ecology and evolution, several archipelagos remain understudied limiting our understanding of regional biogeographic, ecological, and evolutionary processes as well as conservation priorities. One such archipelago is Vanuatu, which is situated between New Caledonia, the Solomon Islands, and Fiji (Figure 1). Because of its geographic position, Vanuatu’s biota reflects the convergence of multiple colonization pathways, forming what has been described as a “faunal crossroads” (Diamond & Marshall, 1976; Heads, 2013; Keppel et al., 2009).

**Figure 1.**
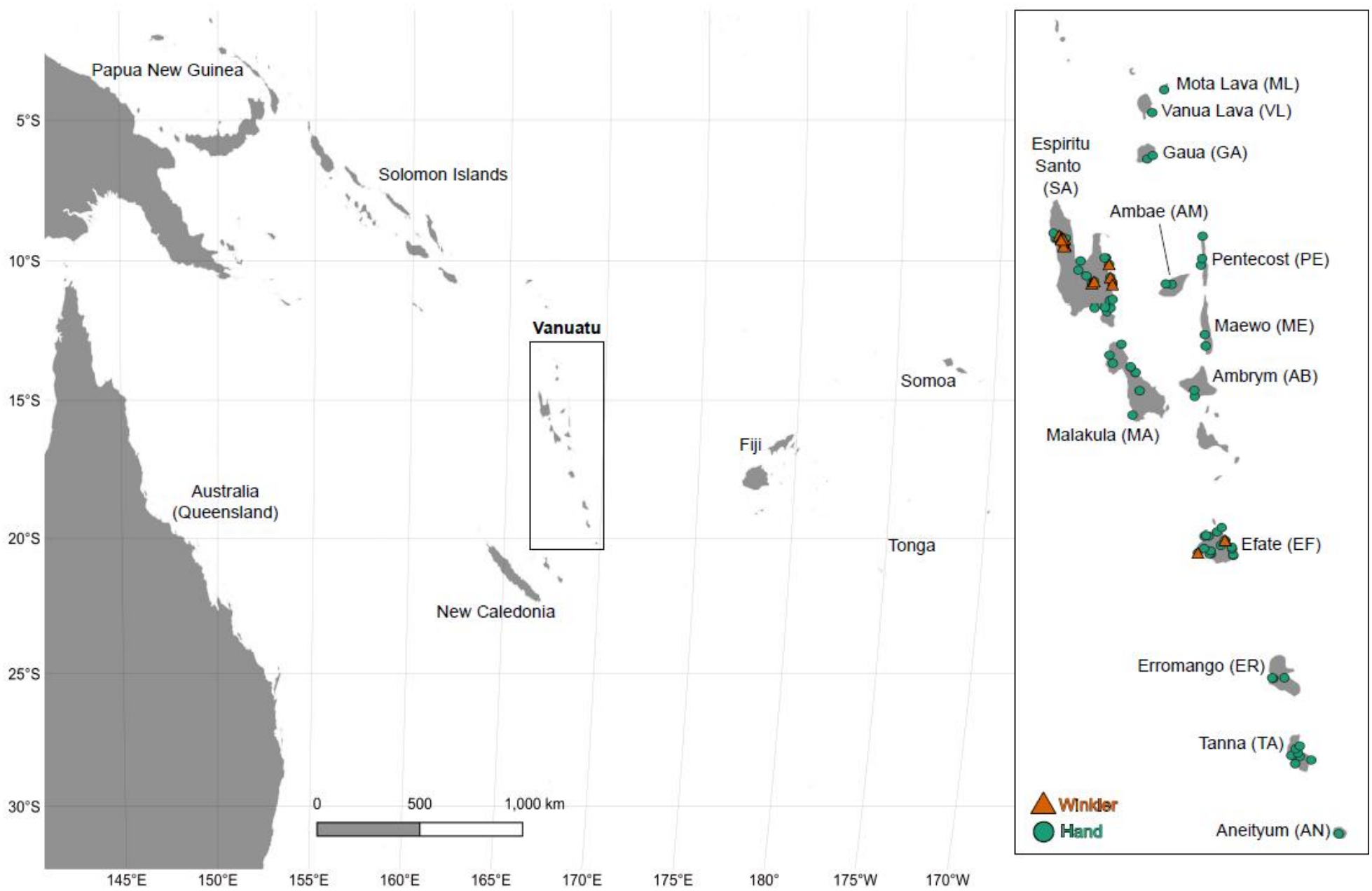
Southwest Pacific region with inset map showing sampled ant communities in Vanuatu as part of this study. Orange triangles indicate Winkler leaf-litter samples and green circles indicate hand collections.

Like most island systems in the South Pacific, Vanuatu has a rich and complex geological history that has greatly influenced its biota. Today, Vanuatu comprises three spatially and temporally overlapping geological provinces referred to as the western, eastern, and central belts (Carney et al., 1985; Greene et al., 1994). The western belt, consisting of Espiritu Santo, Malakula, and the Torres Islands, is the oldest and developed during the lower Eocene to middle Miocene (33–14 Ma). The eastern belt, consisting of Pentecost and Maewo, developed during the upper Miocene and lower Pliocene (23–3 Ma). The central belt, which includes Efate and many other islands, is geologically young with much of its landmass forming within the past 1 million years (Stewart et al., 2010). Geological evidence also indicates that Vanuatu was once part of the “Vitiaz Arc,” a relatively continuous island-arc system during the Oligocene and Miocene (∼25–12 Ma) that formerly connected the Solomon Islands, Vanuatu, Fiji, and Tonga (Hall, 2002). Most fragmentation of the Vitiaz Arc occurred around 12–10 Ma ago, with Vanuatu, Fiji, and Tonga separating more recently between 8–4 Ma ago (Gill et al., 2022). Adding further complexity, fluctuating sea levels over time mean that much of Vanuatu’s present-day landmass has been exposed for only the past ∼2 million years (Carney et al., 1985; Greene et al., 1994; Keppel et al., 2009). This relatively young “terrestrial age,” i.e., the time since land emerged above sea level and was capable to support terrestrial ecosystems, suggests that Vanuatu’s biota is mostly a product of recent dispersal rather than persistence from older arc fragments. Moreover, Vanuatu’s central geographic position between multiple source regions was hypothesized to promote frequent colonization and species turnover, potentially causing high extinction rates before endemic species can arise *in situ* (Diamond & Marshall, 1976). Consequently, the biodiversity of Vanuatu was long considered depauperate relative to its predicted species richness based on the accumulative size of the archipelago (Darlington, 1948; Gressit, 1961). However, in recent decades targeted sampling across diverse taxa has revealed that Vanuatu harbors a much richer biota than originally thought (Bouchet, Le Guyader, & Pascal, 2011; Plunkett et al., 2022; Zielske et al., 2014), and at least one study has shown that its fauna conforms to regional species-area expectations (Hamilton et al., 2009). Together, these recent findings indicate that Vanuatu is not biologically impoverished but instead represents an underexplored archipelago with substantial potential for biodiversity discovery, making it a key system for further study to better understand biogeographic and evolutionary patterns and processes shaping biodiversity in the South Pacific.

Ants (Hymenoptera, Formicidae) are suitable indicators of broader ecosystem biodiversity and processes because they are abundant, diverse, and ecologically pervasive insects (Agosti et al., 2000; Hölldobler & Wilson, 1990). Current knowledge of Vanuatuan ant diversity comes from studies investigating broad regional biogeographic patterns (Clouse et al., 2015; Matos-Maraví et al., 2018; Wilson, 1961), individual species descriptions (Clouse et al., 2016; Gray et al., in-press; Taylor, 2018), studies on invasive or introduced species (Jourdan et al., 2002; Sarnat et al., 2014), and a single study of an arboreal ant community on Espiritu Santo (Corbara, 2011). However, no systematic effort has been made to characterize the diversity, biogeography, and evolutionary history of Vanuatuan ants. As a result, only 52 species are currently reported from Vanuatu, far fewer than in neighboring archipelagos such as the Solomon Islands (225 species) and Fiji (179 species) (AntWeb, 2026; Sarnat & Economo, 2012; Sarnat et al., 2013). A recent global analysis of ant biogeography even predicted that Vanuatu represents a “missing center” of ant diversity in the South Pacific (Kass et al., 2022). Moreover, species-area relationship expectations derived from other South Pacific archipelagos indicate that Vanuatu should support roughly three times the ant species richness currently documented (see methods and results sections). Therefore, our understanding of the diversity, biogeography, and evolution of one of the planet’s dominant insect groups in one of the most biologically distinctive regions remains fragmented. Addressing this gap is essential for identifying Vanuatu’s role within South Pacific biogeography and for understanding how its ant fauna has assembled through time.

Here, we characterize the diversity, biogeography, and evolutionary history of Vanuatu’s ant fauna for the first time and place it in a regional biogeographic context. First, we applied an integrative framework that combined traditional taxonomy with phylogenomics of ultraconserved element (UCE) loci to delimit Vanuatuan ant species and used these phylogenies to evaluate potential *in situ* origins of endemic species. We then used the resulting species-level dataset together with a time-calibrated UCE phylogeny to test proposed island emergence times and estimate the “terrestrial age” of two major Vanuatuan islands, Efate and Espiritu Santo. To assess ecological structuring of Vanuatuan ant communities, we examined elevational patterns of species richness and phylogenetic diversity on Espiritu Santo, the largest island in Vanuatu. Finally, we constructed an ant SAR curve across major southwestern Pacific archipelagos then analyzed patterns of faunal turnover to place Vanuatu’s ant assemblage within a broader biogeographic context. Together, these analyses provide the first comprehensive framework for understanding how evolutionary history, island geology, and ecological gradients jointly shape the assembly of Vanuatu’s ant fauna, establishing a foundation for future research on South Pacific island biogeography.

## Methods

### Data sources, specimen identification, and applied species concept

The underlying dataset is based on approximately 10,000 ant specimens and 2,583 unique occurrence records spanning 75 localities and 13 islands (Figure 1; Appendix S1, Dataset S1). Most specimens and occurrence records are from systematic surveys that took place in 2011 and 2012 on the islands Efate and Espiritu Santo that were collected via “Winkler” sampling of 1-m^2^ leaf litter plots. These specimens are deposited in the ant collection at the Museum of Comparative Zoology Collection (MCZC) at Harvard University, Cambridge, Massachusetts, USA and in Christian Rabeling’s Collection (CRC) at the University of Hohenheim, Stuttgart, Germany. Additional specimens from the MCZC and AntWeb were also used in this study that were all collected by hand. All field sampling as part of this study was assisted and approved by the government of Vanuatu. The regional and Vanuatuan sampling map was created using QGIS Desktop 3.34.14 using map projection Equal Earth Asia-Pacific (EPSG:8859) (Figure 1).

We identified ant species by using regional keys that focus on the ants of Fiji (Sarnat & Economo, 2012), Polynesia (Wilson & Taylor, 1967), Micronesia (Clouse, 2007), Australia (Shattuck, 1999), images from AntWeb (AntWeb, 2026), and numerous regional studies (Appendix S2, Methods S1). For seemingly undescribed Vanuatuan ant species, we assigned a temporary morphospecies name consisting of “spVAN” then a two-digit code. By combining the morphological species identification and hypotheses as well as the results of the UCE phylogenies, we apply the phylogenetic species concept where we consider a species distinct when it possesses a derived morphological trait and is monophyletic.

### Taxon sampling and data generation for UCE molecular phylogenies

Representative specimens from all Vanuatuan ant morphospecies available in our collections at the time of DNA extraction were included in the taxon sampling to infer a population-level phylogeny of each ant subfamily (Total: n = 463 samples; Amblyoponinae: n = 7, Dolichoderinae: n = 22, Dorylinae: n = 6, Formicinae: n = 90, Myrmicinae: n = 252, Ponerinae: n = 75, and Proceratiinae: n = 11) (Appendix S2, Table S1). We used ant workers for non-destructive DNA extraction unless species were only represented by queens or males. We followed well-established pipelines to capture, amplify, and process UCEs for ants, which are versatile molecular markers (Branstetter et al., 2017; Faircloth, 2016; Faircloth et al., 2012; see Appendix S2, Methods S2). Summary statistics for the UCE alignments were estimated using AMAS (Borowiec, 2016).

### Phylogenetic analyses of UCEs and divergence dating inference

To validate morphospecies hypotheses, we inferred a population-level and maximum-likelihood phylogeny using IQ-TREE2 (Minh et al., 2020) for each ant subfamily. We partitioned each subfamily alignment by UCE loci and used ModelFinder to identify the best-fit nucleotide substitution model for each partition (Kalyaanamoorthy et al., 2017). We then used the individual UCE loci phylogenies to infer a coalescent phylogeny with ASTRAL-III (Zhang et al., 2018). For the ASTRAL coalescent phylogeny, branch support is assessed by concordance across individual UCE locus phylogenies for each quadripartition around the branch (local posterior probability or “LPP”) where we considered 0.95–1 as strong support. Because subfamily-specific alignments were analyzed without outgroups, the resulting phylogenies were unrooted. Therefore, we used the mid-point root option in FigTree v1.4.4 (Rambaut, 2018) as a visual tool to identify morphospecies that formed monophyletic clusters. We then chose one representative per validated morphospecies to infer a species-level phylogeny of Vanuatuan ants with the primary objectives of identifying and dating *in situ* divergences of endemic species. Our criteria for possible *in situ* divergences were endemics being inferred as a clade and sharing a derived trait or set of traits. To infer the species-level phylogeny, we used the same approach as the subfamily-specific alignments. To serve as outgroup samples for phylogenetic inference, we included members of the leptanilloid ant clade because these ant subfamilies are not present in Vanuatu (Borowiec et al., 2025; Romiguier et al., 2022). We then used the topology of the resulting species-level phylogeny to estimate divergence times between species using a Bayesian approximate likelihood approach with the software MCMCTree from the package PAML v4.10.8 (Yang, 2007) (Appendix S2, Methods S3). We applied a “gene shopping” approach to identify UCE loci for unpartitioned downstream analysis that balance criteria of clock-likeness and information content using the R script “kinda_date.R” (Borowiec et al., 2025). Based on a recent phylogenetic study focusing on the backbone phylogeny of the ants (Borowiec et al., 2025), we set a secondary calibration of 118–136 Ma to the node separating the leptanilloid and formicoid+poneroid clades. We performed four independent MCMCTree runs with a burn-in of 1,000,000, a sampling frequency of 100, and a total of 30,000 samples. We confirmed convergence in the MCMC chains using the software Tracer v1.7.2 when ESS values > 200 (Rambaut et al., 2018).

### Biodiversity and phylogenetic diversity analyses

To explore how ant diversity is distributed in Vanuatu, we focused on comparing species richness and phylogenetic diversity across elevations on Espiritu Santo using the Winkler leaf-litter samples only. We first plotted species richness of endemic, introduced, and widespread native species separately across elevations then used a generalized additive model to visualize the relationship using the R package “ggplot2” and function *geom_smooth(method = “gam”)* (Wickham, 2016). We then tested whether the proportion of endemic species (endemic species richness/total species richness) increased with elevation using a binomial generalized linear model with a logit link using the R package “glm” and function *glm(family = binomial)* (R Core Team, 2024).

To statistically compare ant species richness and phylogenetic diversity across elevations on Espiritu Santo, we binned elevations into the following bands: (i) lowland forest (0–200 meters with 26 samples); (ii) low-montane forest (200–600 meters with 22 samples); (iii) mid-montane forest (600–900 meters with 67 samples); and (iv) upper montane/cloud forest (900–1311 meters with 70 samples). We then used the R package “iNEXT” (Hsieh et al., 2016) to generate sample-based rarefaction curves of species richness (q = 0) to account for uneven sampling effort across elevational bands. For the generation of rarefaction curves, we used an incidence-based estimation approach (datatype = “incidence_raw”) with 100 replications (nboot = 100). Using the species-level and time-calibrated phylogeny, we then compared phylogenetic diversity metrics of ant communities on Espiritu Santo across elevational bands using the R package “picante” (Kembel et al., 2010) at equal sampling effort (n = 20 samples was chosen due to low-montane forests [200–600 m] being the least sampled at 22 samples). Specifically, we focused on comparing Faith’s phylogenetic diversity (Faith’s PD), the sum of branch lengths of co-occurring species, and mean pairwise distance (MPD), the average phylogenetic distance between all possible pairs of species in a community.

### Constructing a regional ant species-area relationship curve

To evaluate whether Vanuatu’s updated ant species richness conforms to regional diversity expectations, we constructed an ant species-area relationship (SAR) curve for proximal island groups near Vanuatu. We compiled total land area (km²) for the Solomon Islands, New Caledonia, Fiji, Vanuatu, Samoa, and Tonga using online resources (https://www.geodatos.net/en) and obtained ant species richness for each archipelago from AntWeb records. The SAR was modeled using the standard power-law form S=cA^z^, where S is species richness, A is archipelago area, and c and z are fitted constants (MacArthur & Wilson, 1967). Because this relationship is linear on log-log scales, we fitted a linear regression of the form log S=log c+zlogA (MacArthur & Wilson, 1967). We then used the fitted model to predict expected ant species richness for Vanuatu that would be consistent with the regional ant SAR curve. We compared the pre-study and updated Vanuatu ant species richness values to determine whether Vanuatu previously represented an outlier due to under sampling and whether the revised estimate now aligns with regional expectations.

### Model-based evaluation of Vanuatu’s biogeographic affinities using widespread ant species

We evaluated Vanuatu’s regional biogeographic affinities using widespread native ant species, defined as taxa occurring in at least two Pacific regions. Species occurrences were compiled from our Vanuatu surveys and curated regional checklists for Papua New Guinea, Australia (Queensland only), Solomon Islands, New Caledonia, Fiji, Tonga, and Samoa from AntWeb (Appendix S1, Dataset S2). Because subspecies are inconsistently recognized across Pacific ant faunae, all records were standardized to the species level. Pairwise compositional differences among regions were quantified by the Jaccard dissimilarity index using the R package “vegan” with function *vegdist(method = “jaccard”)* (Oksanen et al., 2024). To visualize multivariate patterns of ant faunal similarity, we performed a Principal Coordinates Analysis (PCoA) on the Jaccard dissimilarity matrix using the R package “stats” with function *cmdscale* (R Core Team, 2024).

To evaluate competing hypotheses about Vanuatu’s biogeographic affinities, we tested a series of biogeographic models that grouped selected South Pacific regions into different faunal provinces. Because traditional biogeographic labels such as “Melanesia” and “Polynesia” vary in their definitions, we used strict geographic groupings to avoid imposing boundaries on the data. For this study, the “southwestern Pacific” includes Australia (Queensland only), Papua New Guinea, the Solomon Islands, and New Caledonia, and the “central Pacific” includes Fiji, Samoa, and Tonga. The considered biogeographic models included two-region models (model A: New Caledonia distinct from all other regions/model B: southwestern & central Pacific); three-region models (model C: Vanuatu part of southwestern Pacific, New Caledonia distinct, & central Pacific/model D: southwestern Pacific, New Caledonia distinct, & Vanuatu part of central Pacific); four-region models (model E: southwestern Pacific, Solomon Islands distinct, New Caledonia distinct, & Vanuatu part of central Pacific/model F: southwestern Pacific, New Caledonia distinct, Vanuatu distinct, & central Pacific); five-region model (model G: southwestern Pacific, Solomon Islands distinct, Vanuatu distinct, New Caledonia distinct, & central Pacific); and a six-region model (model H: all regions distinct except Tonga+Somoa). For each model, we applied an analysis of Permutational Multivariate Analysis of Variance (PERMANOVA) using R package “vegan” function *adonis2* with 999 permutations to quantify the proportion of variance in Jaccard dissimilarity explained by the proposed regional grouping (R²) and to assess statistical significance. The final model was selected at the point where further subdividing regions produced only marginal gains in explanatory power, providing a balance between model fit and avoiding unnecessary over-partitioning.

### Distance-decay analysis of regional ant assemblages

To evaluate whether faunal similarity among southwestern Pacific regions declines predictably with geographic distance, we quantified distance-decay relationships using the same Jaccard dissimilarity matrix described above (Nekola & White, 1999; Soininen et al., 2007). Pairwise distances (km) between regional centroids were calculated using the R package “geosphere” function *distHaversine* (Hijmans et al., 2026). We then performed a Mantel test comparing the geographic distance matrix with the Jaccard dissimilarity matrix using the R package “vegan” function *mantel* with 999 permutations to quantify the strength and significance of the correlation between spatial separation and faunal turnover. We additionally modeled the relationship between geographic distance and Jaccard dissimilarity using simple linear regression to visualize the distance-decay trend. To aid interpretation, we plotted Jaccard dissimilarity against geographic distance, overlaid the fitted regression line, and annotated each point by region pair to identify where Vanuatu falls relative to other southwestern Pacific comparisons. This analysis allowed us to determine whether Vanuatu’s faunal distinctiveness is consistent with expectations based on geographic distance alone.

## Results

### Significant increase in the known Vanuatuan ant diversity

Our integrative analyses resulted in a significant increase of the known Vanuatuan ant diversity from 52 species, 30 genera, and 4 subfamilies to 131 species, 52 genera, and 8 subfamilies. Of the 131 ant species, 49 species are widespread natives (∼37%), 33 species were likely introduced by human activities (∼25%), and 49 species are considered endemic to the archipelago (∼37%) of which 44 species are newly discovered endemic species (see Appendix S2, Table S2 for species list).

### Summary statistics of UCE datasets

Following sequencing, assembly, and alignment of UCE loci, we calculated summary statistics for the alignment used to infer the species-level phylogeny that consisted of one sample per validated morphospecies. For this UCE alignment, it included 1,932 UCE loci from 117 putative taxa cumulating in 1,835,842 bp with 62.8% parsimony informative sites and 18.8% missing data (see Appendix S2, Tables S3 & S4 for additional summary statistics).

### Phylogenomics of UCEs validate morphospecies hypotheses

The subfamily phylogenies supported the presence of at least 113 monophyletic and morphologically distinct ant species in Vanuatu (Appendix S2, Figures S1–S7). The remaining 18 species were not available at the time of DNA extraction and phylogenetic analysis. All morphospecies were inferred to be monophyletic except *Colobopsis conithorax* and *C. conithorax* “yellow morph”, which we refer to as *C. conithorax*, *Nylanderia glabrior* and *N. vaga*, which we refer to as *N. vaga-glabrior*, as well as *Turneria dahlii* and *T. pacifica*, which we refer to as *T. dahlii-pacifica*. These are morphologically variable taxa that require further taxonomic study.

### Phylogenomics of UCEs reveal in situ origins of endemic species that coincide with island emergences

The 50 UCE loci used for time-calibrating the phylogeny included 113 validated morphospecies plus 7 outgroup samples and was 39,911 bp in length (Figure 2; Appendix S2, Table S5). Overall tree topology was well supported except for a few nodes representing relationships between genera and species in the Myrmicinae subfamily as well as subfamily relationships in the poneroid clade. Our phylogenetic approach inferred Proceratiinae as sister to Amblyoponinae+Ponerinae but with low support (LPP = 0.43). The current consensus is that Ponerinae is sister to all other poneroid group subfamilies (Borowiec et al., 2025; Romiguier et al., 2022). This is likely an artifact of our low taxon coverage across the ant tree of life. Even so, divergence time posterior densities of ancestral nodes such as between subfamilies and genera overlapped with existing estimates showing that these divergence estimates are congruent with current estimates (Borowiec et al., 2025; Romiguier et al., 2022).

**Figure 2.**
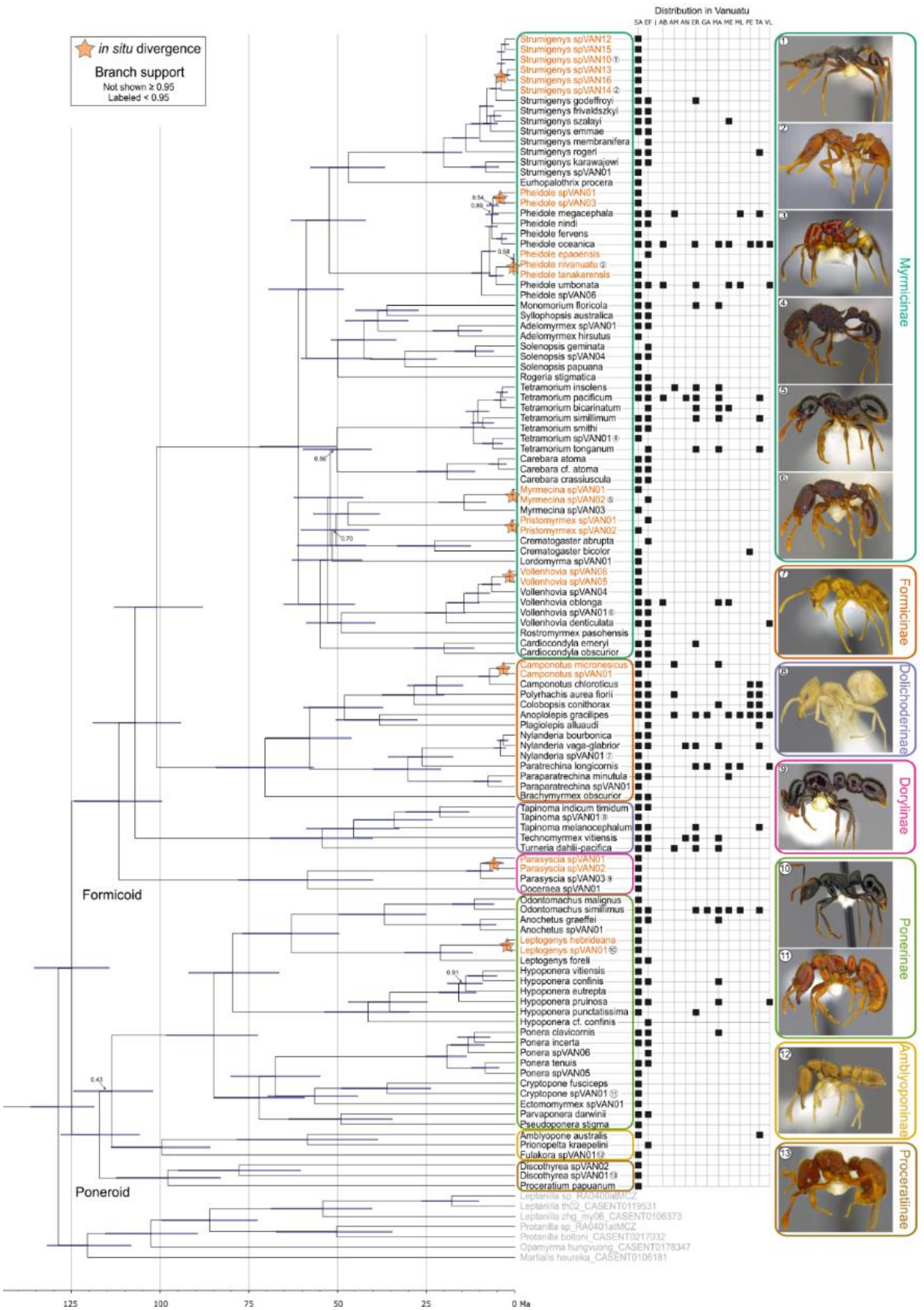
A time-calibrated and species-level UCE phylogeny of Vanuatuan ants including 113 of the 131 species across 7 of the 8 subfamilies. Node bars indicate the 95% highest posterior density. Orange stars and tip labels indicate *in situ* origin and divergence events. Tip labels with “spVAN” indicate newly discovered endemic species. Island distribution data is given for each species. See Figure 1 for island abbreviations (all islands to the right of the pipe symbol “|” have not received systematic sampling and are considered under sampled). The imaged specimens (not to scale) show newly discovered species for each ant subfamily demarcated by colored boxes. The numbers on the imaged specimens correspond to the numbers on the tips of the phylogeny. Scale in millions of years (Ma). Only branches with less than 0.95 LPP support are labeled.

The species-level and time-calibrated phylogeny revealed signals of *in situ* divergences and origins of endemic lineages in eight genera across three subfamilies: *Camponotus* (Formicinae), *Leptogenys* (Ponerinae), *Myrmecina* (Myrmicinae), *Parasyscia* (Dorylinae), *Pheidole* (Myrmicinae), *Pristomyrmex* (Myrmicinae), *Strumigenys* (Myrmicinae), and *Vollenhovia* (Myrmicinae) (Figure 2 with orange stars and tip labels; Appendix S2, Figure S8). Endemic species so far known to be restricted to Efate (*Myrmecina* spVAN02, *Pheidole epaoensis*, *Pristomyrmex* spVAN01) that were inferred to be sister-species to an endemic congeneric on Espiritu Santo (*Myrmecina* spVAN01, *Pheidole nivanuatu*, *Pristomyrmex* spVAN02), diverged less than 1 Ma ago. Specifically, *Myrmecina* spVAN01 and *M.* spVAN02 diverged 0.62 Ma ago (95% highest posterior density 1.0–0.30 Ma), *Pheidole nivanuatu* and *P. epaoensis* diverged 0.37 Ma ago (95% highest posterior density 0.57–0.20 Ma), *Pristomyrmex* spVAN01 and *P.* spVAN02 diverged 0.85 Ma ago (95% highest posterior density 1.35–0.42 Ma). Hence, these divergence events suggest that Efate’s biota is young with a maximum age of 1 Ma, coinciding with geological estimates of Efate’s origin approximately 1 Ma ago.

All endemic origins and *in situ* divergences on Espiritu Santo were inferred to be older than the *in situ* divergences on Efate with estimates ranging between 6–2 Ma ago. *Parasyscia* spVAN01 and *P.* spVAN02 diverged 5.97 Ma ago (95% highest posterior density 9.01–3.25), *Pheidole* spVAN01 and *P.* spVAN03 diverged 4.27 Ma ago (95% highest posterior density 6.03–2.68), a six species clade of *Strumigenys* began diverging 3.93 Ma ago (95% highest posterior density 5.08–2.89), *Camponotus micronesicus* and *C.* spVAN01 diverged 3.31 Ma ago (95% highest posterior density 5.06–1.81 Ma), *Leptogenys hebrideana* and *L.* spVAN01 diverged 2.31 Ma ago (95% highest posterior density 3.67–1.22 Ma), and *Vollenhovia* spVAN05 and *V*. spVAN06 diverged 1.59 Ma ago (95% highest posterior density 2.47–0.81 Ma). Hence, *in situ* origins and divergences between Espiritu Santo endemic lineages had median ages and confidence intervals that coincided with, and in some cases exceeded, the geological estimates of the “terrestrial age” for the archipelago at ∼2 Ma.

### Mid-elevation forests harbor greatest species richness and phylogenetic diversity

Visualizing species richness of endemic and widespread native species revealed a distinct mid-domain peak in species richness across elevations (Figure 3A). Endemic and widespread native species both peaked in species richness between 700–800 meters while introduced species declined in species richness with increasing elevation (Figure 3A). Although total ant species richness decreased sharply at elevations greater than 1000 meters, a binomial GLM revealed that the proportion of endemic species increases significantly with elevation (β = 0.00145 ± 0.00034 SE, z = 4.32, p = 1.60 × 10⁻⁵) (Figure 3B).

**Figure 3.**
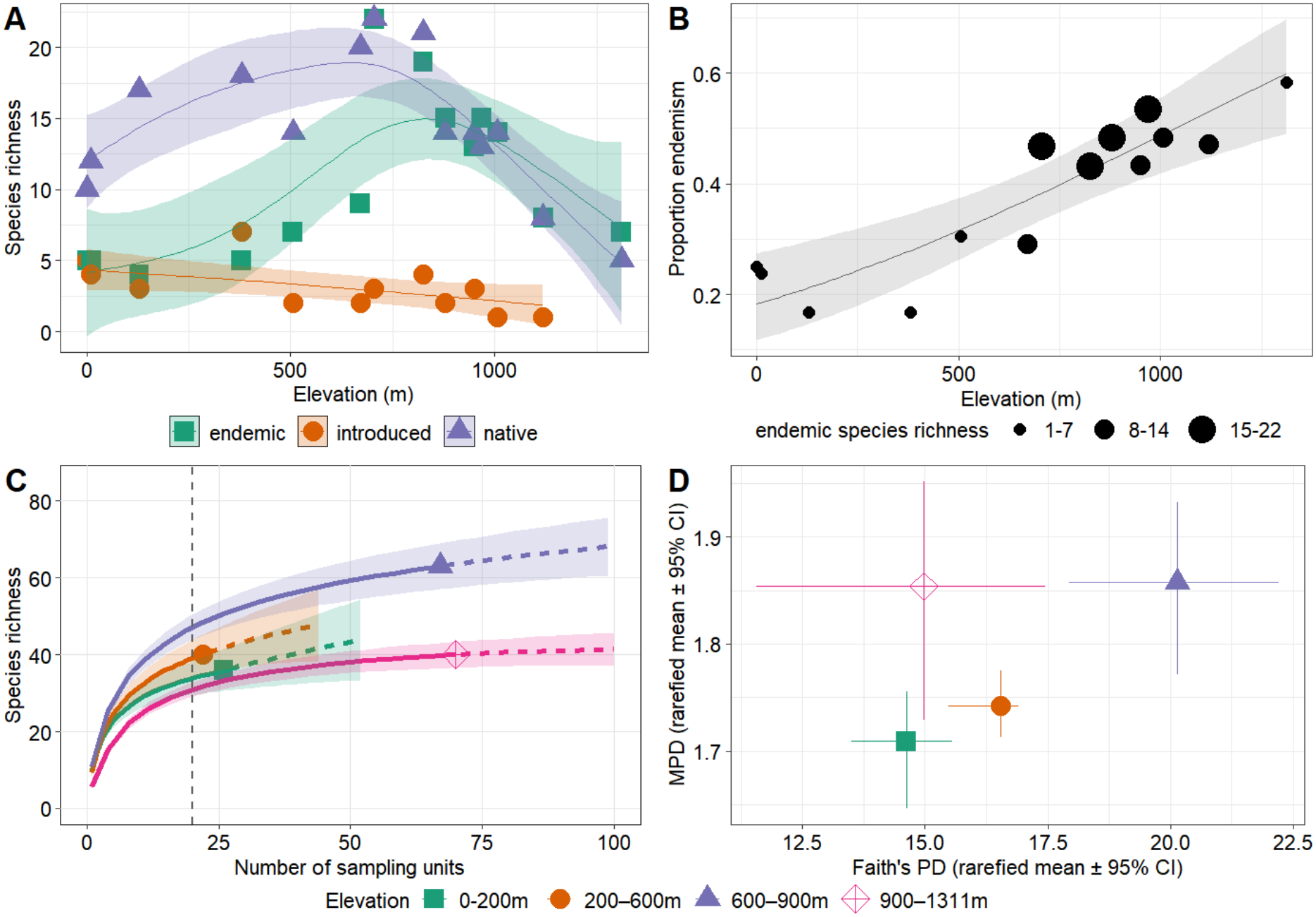
Biodiversity and biogeography of ant communities on Espiritu Santo based on Winkler leaf-litter sampling. Ant species richness (A) and proportion endemism (B) across elevations. Rarefaction curves comparing species richness across elevational bands (solid line is observed richness; dotted line is extrapolated richness) (C; vertical dashed line represents the rarefied sample comparison at n = 20). Phylogenetic diversity (Faith’s PD) and phylogenetic dispersion (MPD) across elevational bands at rarefied sample n = 20 (D). A & B have their own legends below the figure; C & D share the legend below the figure.

Sample-based rarefaction curves show that at equal sampling (n = 20) mid-montane forests (600– 900 m) harbor the greatest ant species richness (Figure 3C). In contrast, upper montane/cloud forests (900–1311 m) had the lowest species richness at the rarefied sample number (Figure 3C). Rarefied phylogenetic diversity revealed a similar but more nuanced pattern. Mid-montane ant communities (600– 900 m) were the most phylogenetically diverse and significantly more phylogenetically dispersed than lower elevations (Figure 3D). Although upper montane/cloud forests (900–1311 m) had similar phylogenetic diversity to lower elevations, these high elevation ant communities were significantly more phylogenetically dispersed compared to lower elevation communities (Figure 3D).

### Vanuatuan ant species richness follows regional diversity expectations

The regional SAR model revealed a strong positive relationship between island area and species richness (slope z = 0.44 ± 0.05 SE, t = 9.54, p = 0.0024) as well as explained a high proportion of the variance (R² = 0.97; adjusted R² = 0.96). Using this SAR model, we estimated a predicted mean richness of 139 species for Vanuatu (12,200 km²), with a 95% confidence interval ranging from 84 to 231 species. Although this interval is broad, reflecting the small number of regional archipelagos available for model fitting, the observed ant species richness of 131 species falls within this range and lies adjacent to the fitted regression line (Figure 4).

**Figure 4.**
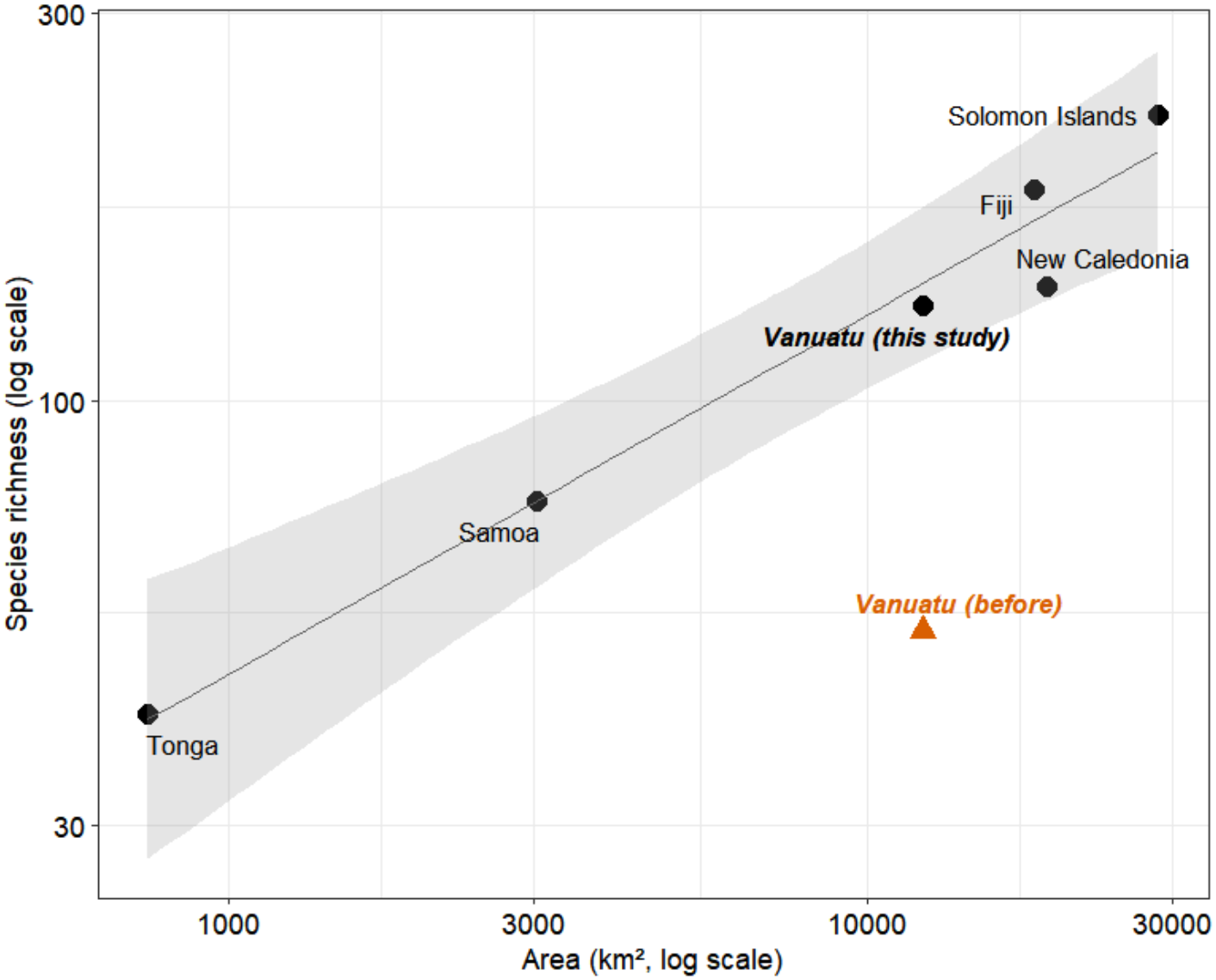
A regional species-area relationship curve (log-log scale) comparing cumulative land area of archipelagos and ant species richness with the 95% confidence interval shown in grey. The orange Vanuatu triangle represents Vanuatuan ant species richness prior to this study (“before” = 52 species) and the black Vanuatu circle represents the species richness with this study (“this study” = 131 species).

### Vanuatu occupies an intermediate and transitional biogeographical position

Jaccard dissimilarities showed clear geographic structure in widespread ant assemblages (Figure 5; Appendix S1, Dataset S2; Appendix S2, Figure S9). PCoA results mirrored these patterns, with regions arranged according to their geographic positions and Vanuatu occupying a central, transitional position between southwestern and central Pacific assemblages (Figure 5A). New Caledonia formed a distinct outlier, whereas the southwestern and central Pacific regions formed two partially overlapping clusters. PERMANOVA model fit increased from model A to model F (R² = 0.17–0.71), after which further subdivision produced only marginal gains while sharply reducing residual degrees of freedom (Table 1). Model F was therefore selected as the most parsimonious representation of regional affinities, identifying four faunal provinces: a southwestern Pacific region, New Caledonia, Vanuatu, and a central Pacific region. Distance-decay analysis revealed a strong positive relationship between geographic distance and faunal turnover (Mantel r = 0.72, p = 0.002), indicating that more distant regions exhibit greater compositional dissimilarity (Figure 5B). Vanuatu’s pairwise comparisons fell directly along or adjacent to the regional distance-decay trend, indicating that its faunal distinctiveness is consistent with expectations based on geographic distance.

**Figure 5.**
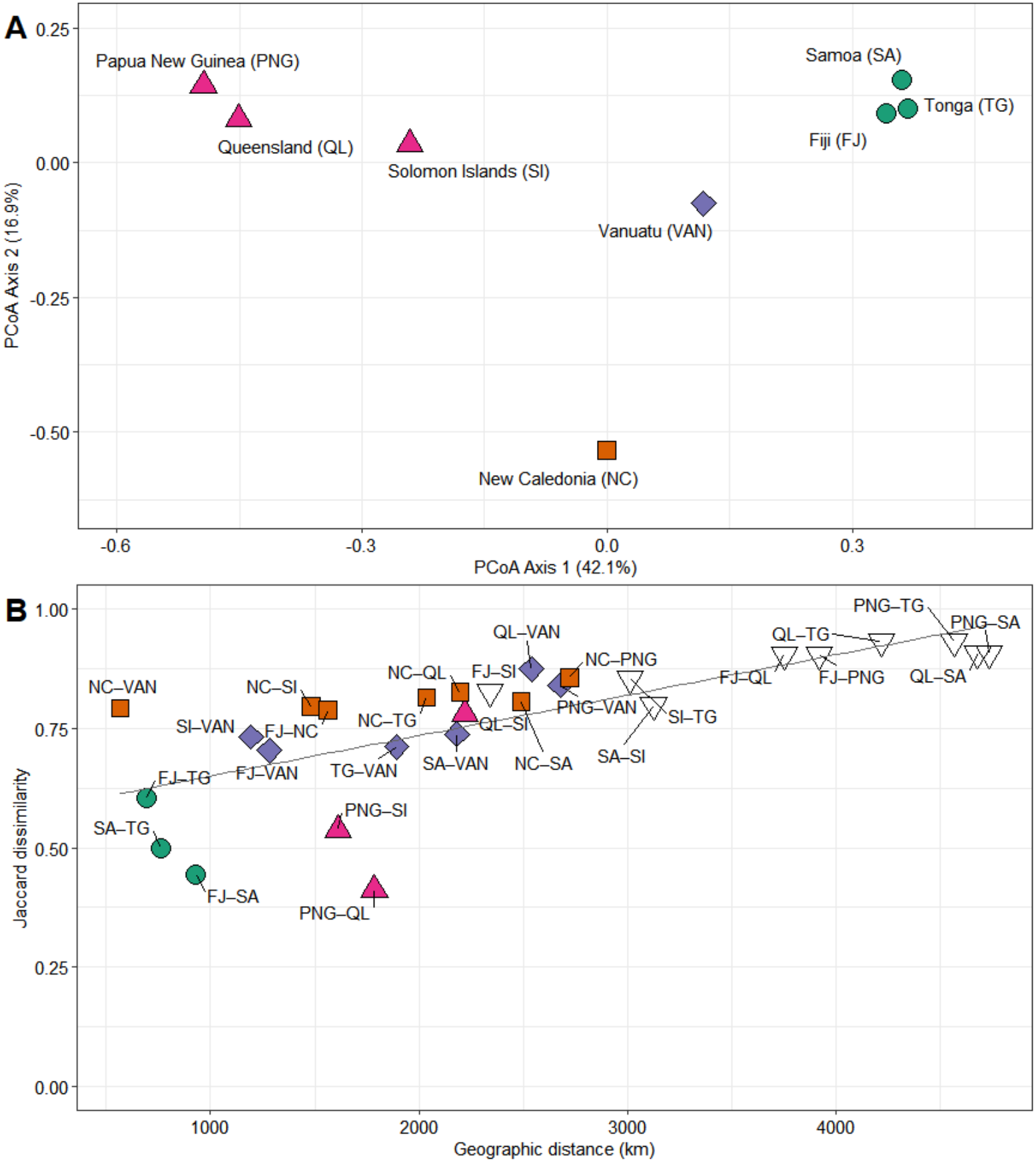
Principal Coordinates Analysis (PCoA) of Jaccard dissimilarities based on presence-absence matrix of widespread native ant species among eight southwestern and central Pacific regions (A). Point shapes and color represent statistically significant groups from ‘model F’ in Table 1. Distance-decay relationship between geographic distance and Jaccard dissimilarity for all unique regional comparisons (B). Points are labeled using the two-letter regional abbreviations from (A) that are colored and shaped according to the dominant biogeographic province represented in each pair (southwestern Pacific with pink triangle, central Pacific with green circle, New Caledonia with orange square, Vanuatu with purple diamond, or between-province comparisons with empty upside-down triangle). The trend line in (B) is derived from a linear regression to visualize the distance-decay trend.

**Table 1:** PERMANOVA results evaluating alternative regional groupings of widespread native ant assemblages across the southwestern and central Pacific. Each model represents a different hypothesized biogeographic structure. Reported values include degrees of freedom (df), R², F-statistics (F), and p-values based on Jaccard dissimilarities. Model F is bolded because it provides the most parsimonious and biologically interpretable regional structure, balancing explanatory power with residual degrees of freedom.

| Model | Regional grouping | df | R<sup>2</sup> | F | p-value |
|---|---|---|---|---|---|
| A | New Caledonia distinct; all others grouped | 1 | 0.165 | 1.186 | 0.271 |
| B | Southwestern (SW) Pacific; Central Pacific | 1 | 0.336 | 3.034 | 0.033* |
| C | Vanuatu in SW Pacific; New Caledonia distinct; Central Pacific | 2 | 0.514 | 2.645 | 0.010** |
| D | SW Pacific; New Caledonia distinct; Vanuatu in Central Pacific | 2 | 0.558 | 3.155 | 0.005** |
| E | SW Pacific; Solomon Islands distinct; New Caledonia distinct; Vanuatu in Central Pacific | 3 | 0.685 | 2.895 | 0.003** |
| **F** | **SW Pacific; New Caledonia distinct; Vanuatu distinct; Central Pacific** | **3** | **0.707** | **3.216** | **0.002\*\*** |
| G | SW Pacific; Solomon Islands distinct; Vanuatu distinct; New Caledonia distinct; Central Pacific | 4 | 0.834 | 3.759 | 0.004** |
| H | All regions distinct except Tonga + Samoa | 5 | 0.873 | 2.755 | 0.022* |

## Discussion

### Vanuatu is an emerging center of ant diversity that fulfills regional expectations

Prior to this study, Vanuatu was predicted to be a “missing center” of ant diversity because its observed ant species richness (52 species) was far below what would be expected based on its size and geographic position in the South Pacific (Kass et al, 2022). Our study increased the known Vanuatuan ant diversity from 52 to 131 species, and this updated species richness now falls squarely within the range predicted by a regional ant SAR curve (Figure 4). Of the 131 ant species, 49 are considered endemic to the archipelago (37.4% endemism rate). This endemism rate is comparable to the ant fauna of the Solomon Islands (74/224 ant species are endemic or 33%) but lower than that of New Caledonia (75/123 ant species are endemic or 61%) and Fiji (93/170 ant species are endemic or 54.7%) (AntWeb, 2026). In addition, our study extended the known distributions of 22 ant genera across four subfamilies. Together, these findings indicate that Vanuatu was indeed a missing center of ant diversity and that its ant fauna is far richer than originally recognized.

### Elevational gradients reveal distinct ant community structures

Our results reveal a mid-elevation peak (600–900 m) in both ant species richness and phylogenetic diversity on Espiritu Santo (Figure 3), consistent with classic elevational biodiversity patterns observed in other tropical montane ant communities and across diverse taxa (Colwell et al., 2004; Longino et al., 2019). Mid-elevation ant communities were also the most phylogenetically dispersed, indicating that these assemblages contain lineages with deeper evolutionary histories than at lower elevations. In contrast, low-elevation ant communities were the least species rich and least phylogenetically diverse (lowest Faith’s PD), as well as the most phylogenetically clustered (lowest MPD) and harbored the highest number of introduced species concentrated in a few closely related genera. The prevalence of these disturbance-tolerant introduced species reduces both native species richness and phylogenetic breadth, producing more shallow, homogenized assemblages. Although species richness and phylogenetic diversity declined from mid-elevations (600–900 m) to upper montane/cloud forests (900–1311 m), the proportion of endemic species consistently increased with elevation (Figure 3B), and these high-elevation ant communities are as phylogenetically dispersed as those at mid-elevations (Figure 3D). Together, these elevational patterns suggest that multiple assembly processes shape Espiritu Santo’s ant communities. Mid-elevation peaks likely arise from faunal overlap, habitat heterogeneity, and niche differentiation, whereas the increasing proportion of endemics at high elevations reflects the persistence of narrow-range, montane specialists adapted to cooler and more isolated environments (Colwell et al., 2004; Longino et al., 2019). These ecological dynamics underscore the importance of mid- to high-elevation forests on Espiritu Santo as critical biodiversity refugia. Moreover, low-elevations are increasingly dominated by introduced species, making the conservation of mid- to high-elevation forests essential for preserving Vanuatu’s biodiversity.

### Timing of in situ endemic origins inform the terrestrial ages of Efate and Espiritu Santo

Endemism and *in situ* diversification of endemics are notable features of island biotas worldwide (Losos & Ricklefs, 2009). Exploring the evolutionary history of island endemics provides key insights into the processes generating the local biodiversity and the “terrestrial age” of islands, i.e., the amount of time that emergent land has been able to support terrestrial ecosystems. Based on our species-level phylogeny interpreted within the context of the regional ant taxonomy, we identified endemic lineages in eight genera across three subfamilies that represent the first posited cases of *in situ* divergence events for Vanuatuan ants (Figure 2 with orange stars and tips). Several cases reflect allopatric divergence between Efate and Espiritu Santo, including sister-species pairs in *Myrmecina* (*M.* spVAN01 and *M.* spVAN02), *Pheidole* (*P. nivanuatu* and *P. epaoensis*), and *Pristomyrmex* (*P.* spVAN01 and *P.* spVAN02). For these cases, species divergences occurred after the development of Efate approximately 1 Ma ago coinciding with geological age estimates of the island (Stewart et al., 2010), indicating that Efate endemics represent relatively young, incipient species. There were also cases of *in situ* divergences confined to Espiritu Santo, which provided insight into the island’s terrestrial age. Geological studies suggest that most of Vanuatu’s present-day landmass, including Espiritu Santo, re-emerged only ∼2 Ma ago (Carney et al., 1985; Greene et al., 1994; Keppel et al., 2009). Several Espiritu Santo endemic divergences fall within this timeframe, with confidence intervals overlapping 2 Ma (e.g., *Camponotus micronesicus* and *C.* spVAN01, *Leptogenys hebrideana* and *L.* spVAN01, and *Vollenhovia* spVAN05 and *V.* spVAN06). Other divergences, however, were inferred to be slightly older (e.g., *Parasyscia* spVAN01 and *P*. spVAN02, *Pheidole* spVAN01 and *P.* spVAN03, and the *Strumigenys* spVAN10–16 clade). These older splits may reflect independent colonization events rather than diversification from a single ancestral lineage and therefore may not reliably estimate Espiritu Santo’s maximal terrestrial age. The most compelling indicator of *in situ* diversification is a speciose endemic clade restricted to a single island, as this pattern is more parsimoniously explained by local diversification than by the many extinction events that would otherwise be required (Losos & Parent, 2010). The clearest example of *in situ* diversification on Espiritu Santo is a novel clade of long-mandibulate *Strumigenys* species (*S.* spVAN10–16) occurring sympatrically in mid- to high-elevation forests, which began diverging ∼3.93 Ma ago. These species differ in size, coloration, and mandibular morphology, echoing the endemic radiation of *Strumigenys* in Fiji (Liu et al., 2020). Interestingly, the endemic damselfly genus *Vanuatubasis* also shows a diversification pulse on Espiritu Santo ∼4 Ma ago (Saxton et al., 2023), closely matching the divergence timing of the endemic *Strumigenys* clade. Overall, our results support both recent (<2 Ma) and slightly older (6–2 Ma) *in situ* divergences in Vanuatuan ants. When integrated with geological evidence and patterns from other taxa, these findings indicate that the terrestrial age of Espiritu Santo, and likely the entire archipelago, is relatively young with an estimate of approximately 4 million years.

### Vanuatu as a biogeographic transition zone

Due to Vanuatu’s geographic location, its biota is influenced by multiple colonization streams, with most lineages arriving from New Guinea, the Solomon Islands, and Australia to the west and additional contributions from Fiji and other island systems to the east (Clouse et al., 2015; Diamond & Marshall, 1976; Heads, 2013; Keppel et al., 2009). Although we do not infer dispersal routes directly, our analyses based on presence-absence patterns of widespread native ant species across the southwestern Pacific are consistent with this pattern. Vanuatu’s widespread native ant fauna shows its greatest similarity to the Solomon Islands and Fiji (Figure 5), reflecting both its central position and the long history of connectivity among these archipelagos. This structure aligns with the geological history of the “Vitiaz Arc,” which formed a chain of emergent and semi-emergent islands linking New Guinea, the Solomon Islands, Vanuatu, Fiji, and Tonga from the late Oligocene to the mid-Pliocene (∼25–4 Ma), providing a major stepping-stone dispersal corridor across the southwest Pacific (Heads, 2013; Matos-Maraví et al., 2018). Because Vanuatu and Fiji were among the last segments of this arc to separate (∼8–4 Ma) (Gill et al., 2022), they shared the longest period of geological continuity and thus the longest potential window for faunal exchange. However, the relatively young age of Vanuatu’s present-day landmass (∼4 Ma) and the shallow divergences of many native ant lineages (6–2 Ma) indicate that its modern assemblage reflects recent colonization rather than persistence from older arc fragments. This historical context helps explain Vanuatu’s position in our biogeographic analyses. Jaccard dissimilarities and the PCoA both place Vanuatu between the southwestern and central Pacific clusters (Figure 5), consistent with a fauna assembled from both major regions rather than exclusive affinity with either. The distance-decay analysis reinforces this interpretation with Vanuatu’s pairwise comparisons falling directly on or adjacent to the expected distance-decay trend, showing that its intermediate distinctiveness is geographically predictable rather than anomalous. Additionally, region pairs within the southwestern and central Pacific fall well below the regression line (e.g., Fiji–Samoa, Samoa–Tonga, Papua New Guinea–Solomon Islands, Papua New Guinea–Queensland), indicating greater similarity than expected for their geographic separation, whereas New Caledonia consistently falls above the line, reflecting its long-term isolation and Gondwanan origins. In fact, as of this study there is still no strong evidence for direct ant dispersal from New Caledonia to Vanuatu. Although distance-decay relationships are well documented (Nekola & White, 1999; Soininen et al., 2007), comparable analyses across Pacific archipelagos remain scarce, underscoring the novelty of our regional faunal turnover analysis. Together, these results show that Vanuatu is located at a biogeographic transition zone, and its ant fauna reflects multiple colonization streams shaped jointly by geography, geological history, regional dispersal corridors, and the archipelago’s relatively young terrestrial age. This transitional position makes Vanuatu a key system for understanding the broader biodiversity and biogeographic dynamics of the South Pacific.

### Conclusions and future directions

Our study provides the most comprehensive synthesis to date of Vanuatuan ant diversity, biogeography, and evolution, revealing numerous endemic lineages and demonstrating that the archipelago’s ant fauna is far richer than originally thought. Despite Vanuatu’s relatively young terrestrial age (∼4 Ma), its ant diversity aligns with regional species-area expectations. Mid- to high-elevation forests also harbor the greatest ant species richness, phylogenetic diversity, and concentration of endemic taxa. Because ants are strong indicators of broader ecological patterns, these findings suggest that other invertebrate groups, and likely plants and fungi as well, may show similar mid-elevation diversity peaks. Our biogeographic analyses further show that Vanuatu represents a distinct transitional assemblage linking the southwestern and central Pacific, shaped by its geography, colonization history, and geographic position within broader South Pacific dispersal networks. This transitional role makes Vanuatu an especially informative system for studying island biogeography and diversification across archipelagos. Future work will expand systematic ant sampling to additional Vanuatuan islands that remain poorly surveyed and to further test the relative contributions of inter-island dispersal and *in situ* diversification on current patterns of community composition. More broadly, continued biodiversity research in Vanuatu, one of the world’s underexplored tropical archipelagos, will be essential for advancing our understanding of the biogeography and evolutionary history of South Pacific biodiversity.

## Supporting information

Vanuatu ant occurrence dataset (Dataset S1) and regional ant dataset for analyses (Dataset S2).

## Acknowledgements

We first thank the Department of Environmental Protection and Conservation of Vanuatu for granting access to field study sites and permission to collect ants in Vanuatu, Kathleen M. Horton for providing essential help both in organizing travel and lodging for the 2011 Vanuatu field research expedition, as well as Ronny and the community of Penaoru for providing invaluable support and hospitality during the 2012 Vanuatu field research expedition. We are grateful to the curators/scientists at the following collections/universities for making specimens available for our study: Gareth Powell and Seth Bybee at Brigham Young University, Stefan Cover at Harvard University, and curators at AntWeb. We thank Dietrich Gotzek, Daniela Mera-Rodríguez, Samyuktha Senthil, Tobias Pfeifer, Max Härtel, Philipp Bauer, and David Grunicke for feedback on earlier versions of the manuscript. We thank Matthew Prebus, Sofia Reiland, and Cameron Ward for their assistance in generating the UCE sequences. This study was financially supported by a Junior Fellowship from the Society of Fellows at Harvard University, a Putnam Expedition Grant from the MCZ, the W. F. Milton and the A. L. Green Funds (Harvard University), the U.S. National Science Foundation (CAREER DEB1943626), the Social Insect Research Group and Graduate Research Support Program at Arizona State University, the University of Hohenheim, and the Carl-Zeiss-Foundation.

## Data Accesibility Statement

All data generated in this study are available in the Supporting Information section, a Dryad digital repository, and the National Center for Biotechnology Information (NCBI) database. All raw DNA sequence reads generated for this study have been deposited to the NCBI Sequence Read Archive (SRA) under BioProject PRJXXXXXXX [in-process of submitting and will share when available]. Additional raw reads included in this study were part of a previous study (Gray et al., 2026) and are deposited in the NCBI SRA under BioProject PRJNA1394312 (see for samples of *Pheidole epaoensis*, *P. nivanuatu*, and *P. tanakarensis* in Vanuatu). All aligned UCE contigs have been deposited to NCBI GenBank under BioProject PRJXXXXXXX with accession numbers XXXXX–XXXXX [in-process of submitting and will share when available]. The underlying Vanuatuan ant species occurrence and regional assemblage datasets are in Supporting Information, Appendix S1. Additional tables and figures are in Supporting Information, Appendix S2. R scripts and datasets used for the biodiversity and biogeography analyses in this study, as well as unaligned UCE loci per taxon and UCE alignments, are available in a Dryad digital repository: https://doi.org/10.5061/dryad.c2fqz61rb. Additional information is available upon request from the authors.

