## Supplementary methods, tables, figures. for "Vanuatu is an emerging center of ant diversity and a biogeographic transition zone in the South Pacific"

Appendix S2

Supporting information for

### Vanuatu is an emerging center of ant diversity and a biogeographic transition zone in the South Pacific


Kyle W. Gray, Edward O. Wilson, Donna Kalfatak, Simone C. Cappellari-Rabeling & Christian Rabeling


Prepared for *Journal of Biogeography*

**Contents:**


**Supplementary methods (pgs. 3–4)**

- **Methods S1:** Resources used to identify Vanuatuan ant species (pg. 3)
- **Methods S2:** Taxon sampling and data generation for UCE molecular phylogenies (pg. 3)
- **Methods S3:** Inferring a species-level and time-calibrated phylogeny with MCMCTree (pgs. 3–4)

**Supplementary tables (pgs. 5–44)**

- **Table S1:** DNA extraction specimen information (pgs. 5–21)
- **Table S2:** Vanuatu ant species list with status and island distribution (pgs. 22–24)
- **Table S3:** UCE summary statistics of individual samples (pgs. 25–41)
- **Table S4:** UCE summary statistics of subfamily alignments using AMAS (pg. 42)
- **Table S5:** Most clock-like UCE loci used as input for MCMCTree (pgs. 43–44)

**Supplementary figures (pgs. 45–53)**

- **Figure S1:** Population-level UCE phylogeny of Vanuatuan Amblyoponinae (pg. 45)
- **Figure S2:** Population-level UCE phylogeny of Vanuatuan Dolichoderinae (pg. 46)
- **Figure S3:** Population-level UCE phylogeny of Vanuatuan Dorylinae (pg. 47)

**Figure S4:** Population-level UCE phylogeny of Vanuatuan Formicinae (pg. 48)

**Figure S5:** Population-level UCE phylogeny of Vanuatuan Myrmicinae (pg. 49)

**Figure S6:** Population-level UCE phylogeny of Vanuatuan Ponerinae (pg. 50)

**Figure S7:** Population-level UCE phylogeny of Vanuatuan Proceratiinae (pg. 51)

**Figure S8:** Species-level and time-calibrated UCE phylogeny of Vanuatuan ants (pg. 52)

**Figure S9:** Jaccard dissimilarity matrix of widespread native ant species across the southwestern Pacific (pg. 53)

**Supplementary references (pgs. 54–56)**

### Supplementary methods

#### **Methods S1:** Resources used to identify Vanuatuan ant species

We identified ant species by using regional keys that focus on the ants of Fiji (Sarnat & Economo, 2012), Polynesia (Wilson & Taylor, 1967), Micronesia (Clouse, 2007), Australia (Shattuck, 1999), images from AntWeb (AntWeb, 2026), and numerous regional studies (Baroni Urbani & de Andrade, 2003; Bharti, Rilta, & Dhadwal, 2021; Bolton, 1977, 2000, 2007; Brown, 1978; Clouse et al., 2016; Jaitrong, Wiwatwitaya, & Yamane, 2020; Kugler, 1994; Leong, Guénard, Shiao, & Lin, 2019; Liu, Fischer, & Economo, 2015; Sarnat et al., 2019; Satria, Viet, & Eguchi, 2017; Schmidt & Shattuck, 2014; Seifert, Okita, & Heinze, 2017; Shattuck, 2008; Taylor, 1967; Wang, 2003; Zhou, Chen, & Chen, 2020). For seemingly undescribed Vanuatuan ant species, we assigned a temporary morphospecies name consisting of “spVAN” then a two-digit code. By combining the morphological species identification and hypotheses as well as the results of the UCE phylogenies, we apply the phylogenetic species concept where we consider a species distinct when it possesses a derived morphological trait and is monophyletic.

#### **Methods S2:** Taxon sampling and data generation for UCE molecular phylogenies

Representative specimens from all Vanuatuan ant morphospecies available in our collections at the time of DNA extraction were included in the taxon sampling to infer a population-level phylogeny of each ant subfamily (Total: $n = 463$ samples; Amblyoponinae: $n = 7$ samples, Dolichoderinae: $n = 22$ samples, Dorylinae: $n = 6$ samples, Formicinae: $n = 90$ samples, Myrmicinae: $n = 252$ samples, Ponerinae: $n = 75$ samples, and Proceratiinae: $n = 11$ samples). We used ant workers for DNA extraction unless species were only represented by queens or males. We extracted DNA non-destructively to retain voucher specimens using a DNeasy Blood and Tissue Kit (Qiagen), sheared to a target size of approximately 400–600 bp, and used a modified genomic DNA library preparation protocol (Kapa Hyper Prep Library Kit) with TruSeq-style dual indexing adapters (Glenn et al., 2019). After library preparation, we enriched the samples further and captured the UCEs using the Hym 2.5Kv2A RNA probe ant-specific bait (Branstetter et al., 2017) at 0.1X concentration (Daicel Arbor Biosciences). Four separate lanes were sent to Novogene Corporation Inc. (Sacramento, California, USA) for HiSeq PE150 sequencing. We processed the resulting demultiplexed reads using the PHYLUCE v1.7.3 pipeline (Faircloth, 2016), which included trimming adapter contamination and low-quality bases using Illumiprocessor, assembling contigs using SPAdes v3.15.3 (Bankevich et al., 2012), aligning with MAFFT using the no trim option (Katoh et al., 2009), and instead trimmed UCE loci using Gblocks (settings: b1= 0.5, b2 = 0.5, b3 = 12, b4 = 7) (Castresana, 2000). For downstream analyses, we used individual UCE locus alignments that included 90% taxon completeness. Summary statistics for each alignment were estimated using AMAS (Borowiec, 2016).

#### **Methods S3:** Inferring a species-level and time-calibrated phylogeny with MCMCTree

After the phylogenetic validation of each morphospecies, we chose one representative per morphospecies with high UCE contig counts to infer a species-level phylogeny of Vanuatuan ants with the primary objectives of identifying and dating *in situ* divergences of endemic species. Our criteria for possible *in situ* divergences were endemics being inferred as a clade and sharing a derived trait or set of traits. To infer the species-level phylogeny, we used the same approach as the subfamily-specific alignments. To serve as outgroup samples for phylogenetic inference, we included members of the leptanilloid ant clade because these ant subfamilies are not present in Vanuatu (Borowiec et al., 2025; Romiguier et al., 2022). We then used the topology of the resulting species-level phylogeny to estimate divergence times between species using a Bayesian approximate likelihood approach with the software MCMCTree from the package PAML v4.10.8 (Yang, 2007). We applied a “gene shopping” approach to identify UCE loci for unpartitioned downstream analysis that balance criteria of clock-likeness and information content using the R script “kinda_date.R” (Borowiec et al., 2025). Using this R script, we then concatenated 50 UCE loci with the lowest values in the column “Weighted_Sum_Ranks” for input into MCMCTree. The HKY85 substitution model was applied (model = 4), with among-site rate heterogeneity modeled using a discrete gamma distribution with five categories (ncatG = 5) and shape parameter $\alpha = 0.5$. Approximate likelihood calculations were used (usedata = 2) and a relaxed molecular clock with independent branch-specific rates was applied (clock = 2). The prior on the overall substitution rate followed a gamma distribution with shape 2 and scale 20 (rgene_gamma = 2 20). The prior on the variance of rate drift ($\sigma^2$) was specified using a gamma distribution with shape 1 and scale 10 (sigma2_gamma = 1 10). A birth-death process prior was used for the species-level phylogeny (BSparas = 1 1 0.1), with parameters corresponding to equal birth and death rates and a sampling fraction of 0.1. Based on a recent phylogenetic study focusing on the backbone phylogeny of the ants (Borowiec et al., 2025), we set a secondary calibration of 118–136 Ma to the node separating the leptanilloid and formicoid+poneroid clades. We decided not to set additional secondary calibrations due to our incomplete sampling of each subfamily. We performed four independent MCMCTree runs with a burn-in of 1,000,000, a sampling frequency of 100, and a total of 30,000 samples. We confirmed convergence in the MCMC chains using the software Tracer v1.7.2 when ESS values > 200 (Rambaut et al., 2018).

### Supplementary tables

**Table S1:** Information for Vanuatuan ant specimens used for DNA extraction and UCE amplification. Rows are alphabetized by the column ‘Sample name’. The column ‘Sample name’ corresponds to tip labels in the subfamily phylogenies (Figures S1–S7). Cells in ‘Samples name’ with an asterisk (*) were included in the alignment for the species-level and time-calibrated phylogeny (Figure S8). The ‘Taxon final’ column is the final species decision based on comparative morphology and the subfamily phylogenies. Note: cells in ‘Taxon final’ with a hyphenated species epithet are those that could be either of the currently described species and represent a morphologically variable taxon based on our analyses. The ‘Locality’ column is ordered by Country: Island; Locality.

| Unique identifier | Collection code | Subfamily | Sample name | Taxon final | Locality | Caste | Lat/Long | Elevation (m) |
|---|---|---|---|---|---|---|---|---|
| ASU-SIBR00001656 | CR111116-02-10 | Myrmicinae | Adelomyrmex_hirsutus_VAN001 | Adelomyrmex hirsutus | Vanuatu: Espiritu Santo; Mt. Tanakar (4.5 km NW Tatafo) | worker | 15.37 S 166.98 E | 705 |
| ASU-SIBR00001657 | CR120702-29-06 | Myrmicinae | Adelomyrmex_hirsutus_VAN002 | Adelomyrmex hirsutus | Vanuatu: Espiritu Santo; Mt. Voutemele (11 km SE Penaoru) | worker | 15.04 S 166.69 E | 825 |
| ASU-SIBR00001660 | CR120624-24-08 | Myrmicinae | Adelomyrmex_hirsutus_VAN004 | Adelomyrmex hirsutus | Vanuatu: Espiritu Santo; Mt. Saratsi (9 km E Penaoru) | worker | 14.98 S 166.66 E | 950 |
| ASU-SIBR00001658 | CR120620-06-06 | Myrmicinae | Adelomyrmex_hirsutus_VAN479* | Adelomyrmex hirsutus | Vanuatu: Espiritu Santo; Mt. Wutman (6 km E Penaoru) | worker | 14.97 S 166.66 E | 1007 |
| ASU-SIBR00001793 | CR120630-06-06 | Myrmicinae | Adelomyrmex_hirsutus_VAN480 | Adelomyrmex hirsutus | Vanuatu: Espiritu Santo; Cons. Site (5 km NE Penaoru) | worker | 14.95 S 166.63 E | 380 |
| ASU-SIBR00001663 | CR111101-04-04 | Myrmicinae | Adelomyrmex_spVAN01_VAN007 | Adelomyrmex spVAN01 | Vanuatu: Efate; 13 km W Port Vila | worker | 17.72 S 168.19 E | 80 |
| ASU-SIBR00001661 | CR111103-10-08 | Myrmicinae | Adelomyrmex_spVAN01_VAN481* | Adelomyrmex spVAN01 | Vanuatu: Efate; 3 km W Epao | worker | 17.62 S 168.47 E | 200 |
| ASU-SIBR00001664 | CR111111-03-03 | Myrmicinae | Adelomyrmex_spVAN01_VAN482 | Adelomyrmex spVAN01 | Vanuatu: Espiritu Santo; Blue Hole (21 km N Luganville) | worker | 15.31 S 167.17 E | 11 |
| ASU-SIBR00001666 | CR120613-02-04 | Myrmicinae | Adelomyrmex_spVAN01_VAN483 | Adelomyrmex spVAN01 | Vanuatu: Espiritu Santo; Oyster Isl. (16 km NNE Luganville) | worker | 15.38 S 167.19 E | 1 |
| ASU-SIBR00001668 | CR120619-02-04 | Myrmicinae | Adelomyrmex_spVAN01_VAN484 | Adelomyrmex spVAN01 | Vanuatu: Espiritu Santo; Mt. Wutman (6 km E Penaoru) | worker | 14.97 S 166.66 E | 968 |
| ASU-SIBR00001670 | CR120624-11-01 | Myrmicinae | Adelomyrmex_spVAN01_VAN485 | Adelomyrmex spVAN01 | Vanuatu: Espiritu Santo; Mt. Saratsi (9 km E Penaoru) | worker | 14.98 S 166.67 E | 1119 |
| ASU-SIBR00001674 | CR120624-01 | Amblyoponinae | Amblyopone_australis_VAN013 | Amblyopone australis | Vanuatu: Espiritu Santo; Mt. Saratsi (9 km E Penaoru) | worker | 14.97 S 166.69 E | 1431 |
| ASU-SIBR00001675 | CR120702-33 | Amblyoponinae | Amblyopone_australis_VAN014 | Amblyopone australis | Vanuatu: Espiritu Santo; Mt. Voutemele (11 km SE Penaoru) | worker | 15.04 S 166.68 E | 879 |
| ASU-SIBR00001672 | CR111114-31 | Amblyoponinae | Amblyopone_australis_VAN486* | Amblyopone australis | Vanuatu: Espiritu Santo; Mt. Tanakar (4.5 km NW Tatafo) | worker | 15.37 S 166.98 E | 705 |
| ASU-SIBR00001676 | CR120620-34 | Amblyoponinae | Amblyopone_australis_VAN487 | Amblyopone australis | Vanuatu: Espiritu Santo; Mt. Wutman (6 km E Penaoru) | worker | 14.97 S 166.66 E | 1007 |
| ASU-SIBR00001678 | CR111103-29 | Ponerinae | Anochetus_graeffei_VAN016* | Anochetus graeffei | Vanuatu: Efate; 3 km W Epao | worker | 17.62 S 168.47 E | 200 |
| ASU-SIBR00001679 | CR111101-04-02 | Ponerinae | Anochetus_graeffei_VAN017 | Anochetus graeffei | Vanuatu: Efate; 13 km W Port Vila | worker | 17.72 S 168.19 E | 80 |
| ASU-SIBR00001680 | CR111110-13-06 | Ponerinae | Anochetus_graeffei_VAN018 | Anochetus graeffei | Vanuatu: Espiritu Santo; Loru (8 km SE Hog Harbour) | worker | 15.2 S 167.15 E | 129 |

| | | | | | | | | |
|---|---|---|---|---|---|---|---|---|
| ASU-SIBR00001682 | CR120630-04-01 | Ponerinae | Anochetus_graeffei_VAN020 | Anochetus graeffei | Vanuatu: Espiritu Santo; Cons. Site (5 km NE Penaoru) | worker | 14.95 S 166.63 E | 380 |
| ASU-SIBR00001683 | CR120613-04-01 | Ponerinae | Anochetus_graeffei_VAN021 | Anochetus graeffei | Vanuatu: Espiritu Santo; Oyster Isl. (16 km NNE Luganville) | worker | 15.38 S 167.19 E | 1 |
| ASU-SIBR00001707 | BYU190507-04 | Ponerinae | Anochetus_graeffei_VAN022 | Anochetus graeffei | Vanuatu: Malakula; 4.3 km SE Litslits | queen | 16.14 S 167.47 E | 21 |
| ASU-SIBR00001681 | CR111114-01-07 | Ponerinae | Anochetus_spVAN01_VAN019* | Anochetus spVAN01 | Vanuatu: Espiritu Santo; Mt. Tanakar (4.5 km NW Tatafo) | worker | 15.37 S 166.98 E | 705 |
| ASU-SIBR00001708 | BYU190515-02 | Formicinae | Anoplolepis_gracilipes_VAN023 | Anoplolepis gracilipes | Vanuatu: Ambrym; 5.6 km NE Port Vato | worker | 16.3 S 168.09 E | 344 |
| ASU-SIBR00001709 | BYU190611-01 | Formicinae | Anoplolepis_gracilipes_VAN024 | Anoplolepis gracilipes | Vanuatu: Ambrym; 2.4 km SE Ulei | worker | 17.58 S 168.3 E | 27 |
| ASU-SIBR00001684 | CR111101-24 | Formicinae | Anoplolepis_gracilipes_VAN025 | Anoplolepis gracilipes | Vanuatu: Efate; Port Vila | worker | 17.73 S 168.31 E | 9 |
| ASU-SIBR00001685 | CR111103-33 | Formicinae | Anoplolepis_gracilipes_VAN026 | Anoplolepis gracilipes | Vanuatu: Efate; 3 km W Epao | worker | 17.62 S 168.47 E | 200 |
| ASU-SIBR00001710 | BYU180512-06 | Formicinae | Anoplolepis_gracilipes_VAN027 | Anoplolepis gracilipes | Vanuatu: Erromango; 0.7 km SE Unpongkor | worker | 18.82 S 169.03 E | 43 |
| ASU-SIBR00001687 | CR111112-01 | Formicinae | Anoplolepis_gracilipes_VAN028 | Anoplolepis gracilipes | Vanuatu: Espiritu Santo; Champagne Beach | worker | 15.14 S 167.12 E | 6 |
| ASU-SIBR00001686 | CR120630-07-11 | Formicinae | Anoplolepis_gracilipes_VAN029 | Anoplolepis gracilipes | Vanuatu: Espiritu Santo; Cons. Site (5 km NE Penaoru) | worker | 14.95 S 166.63 E | 380 |
| ASU-SIBR00001711 | BYU190523-01 | Formicinae | Anoplolepis_gracilipes_VAN030 | Anoplolepis gracilipes | Vanuatu: Maewo; 2 km S Marino | worker | 14.95 S 168.06 E | 21 |
| ASU-SIBR00001712 | BYU190528-03 | Formicinae | Anoplolepis_gracilipes_VAN031 | Anoplolepis gracilipes | Vanuatu: Pentecost; 0.6 km N Wali | worker | 15.91 S 168.19 E | 17 |
| ASU-SIBR00001713 | BYU190605-01 | Formicinae | Anoplolepis_gracilipes_VAN032* | Anoplolepis gracilipes | Vanuatu: Tanna; 4.5 km E Fetukai | worker | 19.42 S 169.35 E | 11 |
| ASU-SIBR00001688 | CR111031-07 | Formicinae | Brachymyrmex_obscurior_VAN034 | Brachymyrmex obscurior | Vanuatu: Efate; Port Vila | worker | 17.73 S 168.31 E | 9 |
| ASU-SIBR00001689 | CR111104-27 | Formicinae | Brachymyrmex_obscurior_VAN035 | Brachymyrmex obscurior | Vanuatu: Efate; 3.5 km NWW Epao | worker | 17.61 S 168.47 E | 241 |
| ASU-SIBR00001690 | CR111112-02 | Formicinae | Brachymyrmex_obscurior_VAN036 | Brachymyrmex obscurior | Vanuatu: Espiritu Santo; Champagne Beach | worker | 15.14 S 167.12 E | 6 |
| ASU-SIBR00001691 | CR111113-28 | Formicinae | Brachymyrmex_obscurior_VAN037* | Brachymyrmex obscurior | Vanuatu: Espiritu Santo; Butmas (19 km NW Luganville) | worker | 15.35 S 167 E | 505 |
| ASU-SIBR00001331 | CR111101-03-08 | Formicinae | Brachymyrmex_obscurior_VAN478 | Brachymyrmex obscurior | Vanuatu: Efate; 13 km W Port Vila | male | 17.72 S 168.19 E | 80 |
| ASU-SIBR00001695 | CR111102-09 | Formicinae | Camponotus_chloroticus_VAN038 | Camponotus chloroticus | Vanuatu: Efate; Port Vila | worker | 17.73 S 168.31 E | 9 |
| ASU-SIBR00001696 | CR111105-06 | Formicinae | Camponotus_chloroticus_VAN039 | Camponotus chloroticus | Vanuatu: Efate; Eton Beach (1 km N Eton) | worker | 17.74 S 168.56 E | 9 |
| ASU-SIBR00001698 | CR120623-03 | Formicinae | Camponotus_chloroticus_VAN040 | Camponotus chloroticus | Vanuatu: Espiritu Santo; Mt. Saratsi (2 km E Penaoru) | queen | 14.99 S 166.62 E | 468 |
| ASU-SIBR00001697 | CR111118-09 | Formicinae | Camponotus_chloroticus_VAN041 | Camponotus chloroticus | Vanuatu: Espiritu Santo; Turtle Isl. (11 km S Luganville) | worker | 15.61 S 167.15 E | 7 |
| ASU-SIBR00001714 | BYU190530-02 | Formicinae | Camponotus_chloroticus_VAN042 | Camponotus chloroticus | Vanuatu: Pentecost; 1.3 km SE Ranmawat | queen | 15.81 S 168.18 E | 95 |
| ASU-SIBR00001715 | BYU190602-02 | Formicinae | Camponotus_chloroticus_VAN043 | Camponotus chloroticus | Vanuatu: Tanna; 0.5 km SE Ipai | worker | 19.51 S 169.26 E | 118 |
| ASU-SIBR00001716 | BYU190605-02 | Formicinae | Camponotus_chloroticus_VAN044* | Camponotus chloroticus | Vanuatu: Tanna; 4.5 km E Fetukai | worker | 19.42 S 169.35 E | 11 |
| ASU-SIBR00001717 | BYU190515-01 | Formicinae | Camponotus_micronesicus_VAN045* | Camponotus micronesicus | Vanuatu: Ambrym; 5.6 km NE Port Vato | worker | 16.3 S 168.09 E | 344 |
| ASU-SIBR00001699 | CR111103-14 | Formicinae | Camponotus_micronesicus_VAN046 | Camponotus micronesicus | Vanuatu: Efate; 3 km W Epao | worker | 17.62 S 168.47 E | 200 |

| | | | | | | | | |
|---|---|---|---|---|---|---|---|---|
| ASU-SIBR00001773 | Wetterer_#329 | Formicinae | Camponotus_micronesicus_VAN047 | Camponotus micronesicus | Vanuatu: Efate; Samoa Point (1.3 km SW Port Havannah) | worker | 17.58 S 168.25 E | 43 |
| ASU-SIBR00001701 | CR111118-01 | Formicinae | Camponotus_micronesicus_VAN048 | Camponotus micronesicus | Vanuatu: Espiritu Santo; Turtle Isl. (11 km S Luganville) | worker | 15.61 S 167.15 E | 7 |
| ASU-SIBR00001700 | CR111113-21 | Formicinae | Camponotus_micronesicus_VAN049 | Camponotus micronesicus | Vanuatu: Espiritu Santo; Butmas (19 km NW Luganville) | worker | 15.35 S 167 E | 505 |
| ASU-SIBR00001702 | CR111111-01-01 | Formicinae | Camponotus_micronesicus_VAN050 | Camponotus micronesicus | Vanuatu: Espiritu Santo; Blue Hole (21 km N Luganville) | worker | 15.31 S 167.17 E | 11 |
| ASU-SIBR00001718 | BYU190507-03 | Formicinae | Camponotus_micronesicus_VAN051 | Camponotus micronesicus | Vanuatu: Malakula; 4.3 km SE Litslits | worker | 16.14 S 167.47 E | 21 |
| ASU-SIBR00001703 | CR111116-21 | Formicinae | Camponotus_spVAN01_VAN052* | Camponotus spVAN01 | Vanuatu: Espiritu Santo; Mt. Tanakar (4.5 km NW Tatafo) | worker | 15.37 S 166.98 E | 705 |
| ASU-SIBR00001704 | CR120625-43 | Formicinae | Camponotus_spVAN01_VAN053 | Camponotus spVAN01 | Vanuatu: Espiritu Santo; Mt. Saratsi (9 km E Penaoru) | worker | 14.98 S 166.66 E | 950 |
| ASU-SIBR00001705 | CR120620-43 | Formicinae | Camponotus_spVAN01_VAN054 | Camponotus spVAN01 | Vanuatu: Espiritu Santo; Mt. Wutman (6 km E Penaoru) | worker | 14.97 S 166.66 E | 1007 |
| ASU-SIBR00001706 | CR120702-37 | Formicinae | Camponotus_spVAN01_VAN055 | Camponotus spVAN01 | Vanuatu: Espiritu Santo; Mt. Voutemele (11 km SE Penaoru) | worker | 15.04 S 166.68 E | 879 |
| ASU-SIBR00001692 | CR111112-04 | Myrmicinae | Cardiocondyla_emeryi_VAN056* | Cardiocondyla emeryi | Vanuatu: Espiritu Santo; Champagne Beach | worker | 15.14 S 167.12 E | 6 |
| ASU-SIBR00001719 | BYU180512-05 | Myrmicinae | Cardiocondyla_emeryi_VAN057 | Cardiocondyla emeryi | Vanuatu: Erromango; 0.7 km SE Unpongkor | queen | 18.82 S 169.03 E | 43 |
| ASU-SIBR00001693 | CR111101-22 | Myrmicinae | Cardiocondyla_obscurior_VAN058 | Cardiocondyla obscurior | Vanuatu: Efate; Port Vila | worker | 17.73 S 168.31 E | 9 |
| ASU-SIBR00001694 | CR111111-02-08 | Myrmicinae | Cardiocondyla_obscurior_VAN059* | Cardiocondyla obscurior | Vanuatu: Espiritu Santo; Blue Hole (21 km N Luganville) | worker | 15.31 S 167.17 E | 11 |
| ASU-SIBR00001610 | CR111101-03-01 | Myrmicinae | Carebara_atoma_VAN061 | Carebara atoma | Vanuatu: Efate; 13 km W Port Vila | worker | 17.72 S 168.19 E | 80 |
| ASU-SIBR00001611 | CR120630-10-02 | Myrmicinae | Carebara_atoma_VAN062 | Carebara atoma | Vanuatu: Espiritu Santo; Cons. Site (5 km NE Penaoru) | worker | 14.95 S 166.63 E | 380 |
| ASU-SIBR00001612 | CR120624-36-05 | Myrmicinae | Carebara_atoma_VAN063 | Carebara atoma | Vanuatu: Espiritu Santo; Mt. Saratsi (9 km E Penaoru) | worker | 14.99 S 166.66 E | 671 |
| ASU-SIBR00001613 | CR120702-07-05 | Myrmicinae | Carebara_atoma_VAN064* | Carebara atoma | Vanuatu: Espiritu Santo; Mt. Voutemele (11 km SE Penaoru) | worker | 15.04 S 166.69 E | 825 |
| ASU-SIBR00001619 | CR120630-10-08 | Myrmicinae | Carebara_atoma_VAN070 | Carebara atoma | Vanuatu: Espiritu Santo; Cons. Site (5 km NE Penaoru) | queen | 14.95 S 166.63 E | 380 |
| ASU-SIBR00001620 | CR120624-33-11 | Myrmicinae | Carebara_atoma_VAN071 | Carebara atoma | Vanuatu: Espiritu Santo; Mt. Saratsi (9 km E Penaoru) | queen | 14.99 S 166.66 E | 671 |
| ASU-SIBR00001609 | CR111103-11-09 | Myrmicinae | Carebara_cf_atoma_VAN060 | Carebara cf_atoma | Vanuatu: Efate; 3 km W Epao | worker | 17.62 S 168.47 E | 200 |
| ASU-SIBR00001614 | CR111103-07-10 | Myrmicinae | Carebara_cf_atoma_VAN065 | Carebara cf_atoma | Vanuatu: Efate; 3 km W Epao | worker | 17.62 S 168.47 E | 200 |
| ASU-SIBR00001615 | CR111116-10-02 | Myrmicinae | Carebara_cf_atoma_VAN066 | Carebara cf_atoma | Vanuatu: Espiritu Santo; Mt. Tanakar (4.5 km NW Tatafo) | worker | 15.37 S 166.98 E | 705 |
| ASU-SIBR00001616 | CR120702-24-11 | Myrmicinae | Carebara_cf_atoma_VAN067 | Carebara cf_atoma | Vanuatu: Espiritu Santo; Mt. Voutemele (11 km SE Penaoru) | worker | 15.04 S 166.68 E | 879 |
| ASU-SIBR00001617 | CR120624-37-08 | Myrmicinae | Carebara_cf_atoma_VAN068 | Carebara cf_atoma | Vanuatu: Espiritu Santo; Mt. Saratsi (9 km E Penaoru) | worker | 14.99 S 166.66 E | 671 |
| ASU-SIBR00001618 | CR120630-05-07 | Myrmicinae | Carebara_cf_atoma_VAN069* | Carebara cf_atoma | Vanuatu: Espiritu Santo; Cons. Site (5 km NE Penaoru) | worker | 14.95 S 166.63 E | 380 |
| ASU-SIBR00001458 | CR111103-08-06 | Myrmicinae | Carebara_crassiuscula_VAN306* | Carebara crassiuscula | Vanuatu: Efate; 3 km W Epao | worker | 17.62 S 168.47 E | 200 |
| ASU-SIBR00001459 | CR111101-03-03 | Myrmicinae | Carebara_crassiuscula_VAN307 | Carebara crassiuscula | Vanuatu: Efate; 13 km W Port Vila | worker | 17.72 S 168.19 E | 80 |
| ASU-SIBR00001460 | CR120630-09-12 | Myrmicinae | Carebara_crassiuscula_VAN308 | Carebara crassiuscula | Vanuatu: Espiritu Santo; Cons. Site (5 km NE Penaoru) | worker | 14.95 S 166.63 E | 380 |

| | | | | | | | | |
|---|---|---|---|---|---|---|---|---|
| ASU-SIBR00001461 | CR111108-01-02 | Myrmicinae | Carebara_crassiuscula_VAN309 | Carebara crassiuscula | Vanuatu: Espiritu Santo; Loru (8 km SE Hog Harbour) | worker | 15.2 S 167.15 E | 129 |
| ASU-SIBR00001462 | CR120624-22-04 | Myrmicinae | Carebara_crassiuscula_VAN310 | Carebara crassiuscula | Vanuatu: Espiritu Santo; Mt. Saratsi (9 km E Penaoru) | worker | 14.98 S 166.66 E | 950 |
| ASU-SIBR00001463 | CR111116-15-09 | Myrmicinae | Carebara_crassiuscula_VAN311 | Carebara crassiuscula | Vanuatu: Espiritu Santo; Mt. Tanakar (4.5 km NW Tatafo) | worker | 15.37 S 166.98 E | 705 |
| ASU-SIBR00001464 | CR120702-28-10 | Myrmicinae | Carebara_crassiuscula_VAN312 | Carebara crassiuscula | Vanuatu: Espiritu Santo; Mt. Voutemele (11 km SE Penaoru) | worker | 15.04 S 166.68 E | 879 |
| ASU-SIBR00001626 | CR111104-14 | Formicinae | Colobopsis_cf_conithorax_yellowMorph_VAN072 | Colobopsis conithorax | Vanuatu: Efate; 3.5 km NWW Epao | worker | 17.61 S 168.47 E | 241 |
| ASU-SIBR00001627 | CR111105-07 | Formicinae | Colobopsis_cf_conithorax_yellowMorph_VAN073 | Colobopsis conithorax | Vanuatu: Efate; Eton Beach (1 km N Eton) | worker | 17.74 S 168.56 E | 9 |
| ASU-SIBR00001628 | CR120630-17 | Formicinae | Colobopsis_cf_conithorax_yellowMorph_VAN074 | Colobopsis conithorax | Vanuatu: Espiritu Santo; Cons. Site (5 km NE Penaoru) | worker | 14.95 S 166.63 E | 380 |
| ASU-SIBR00001629 | CR120623-01 | Formicinae | Colobopsis_cf_conithorax_yellowMorph_VAN075 | Colobopsis conithorax | Vanuatu: Espiritu Santo; Mt. Saratsi (2 km E Penaoru) | worker | 14.99 S 166.62 E | 468 |
| ASU-SIBR00001630 | CR111111-07 | Formicinae | Colobopsis_cf_conithorax_yellowMorph_VAN076 | Colobopsis conithorax | Vanuatu: Espiritu Santo; Blue Hole (21 km N Luganville) | worker | 15.31 S 167.17 E | 11 |
| ASU-SIBR00001631 | CR111114-37 | Formicinae | Colobopsis_cf_conithorax_yellowMorph_VAN077 | Colobopsis conithorax | Vanuatu: Espiritu Santo; Mt. Tanakar (4.5 km NW Tatafo) | worker | 15.37 S 166.98 E | 705 |
| ASU-SIBR00001722 | BYU190607-02 | Formicinae | Colobopsis_cf_conithorax_yellowMorph_VAN078 | Colobopsis conithorax | Vanuatu: Tanna; 0.3 km NE Nukneniel | worker | 19.58 S 169.31 E | 46 |
| ASU-SIBR00001775 | Wetterer_#314 | Formicinae | Colobopsis_cf_conithorax_yellowMorph_VAN497 | Colobopsis conithorax | Vanuatu: Efate; Pang Pang | worker | 17.67 S 168.54 E | 10 |
| ASU-SIBR00001621 | CR111104-30 | Formicinae | Colobopsis_conithorax_VAN079* | Colobopsis conithorax | Vanuatu: Efate; 3.5 km NWW Epao | worker | 17.61 S 168.47 E | 241 |
| ASU-SIBR00001622 | CR111105-15 | Formicinae | Colobopsis_conithorax_VAN080 | Colobopsis conithorax | Vanuatu: Efate; Eton Beach (1 km N Eton) | worker | 17.74 S 168.56 E | 9 |
| ASU-SIBR00001623 | CR111118-13 | Formicinae | Colobopsis_conithorax_VAN081 | Colobopsis conithorax | Vanuatu: Espiritu Santo; Luganville | worker | 15.51 S 167.18 E | 17 |
| ASU-SIBR00001624 | CR120620-33 | Formicinae | Colobopsis_conithorax_VAN082 | Colobopsis conithorax | Vanuatu: Espiritu Santo; Mt. Wutman (6 km E Penaoru) | worker | 14.97 S 166.66 E | 1007 |
| ASU-SIBR00001625 | CR120702-39 | Formicinae | Colobopsis_conithorax_VAN083 | Colobopsis conithorax | Vanuatu: Espiritu Santo; Mt. Voutemele (11 km SE Penaoru) | worker | 15.04 S 166.69 E | 825 |
| ASU-SIBR00001720 | BYU190528-03 | Formicinae | Colobopsis_conithorax_VAN084 | Colobopsis conithorax | Vanuatu: Pentecost; 0.6 km N Wali | queen | 15.91 S 168.19 E | 17 |
| ASU-SIBR00001721 | BYU190607-01 | Formicinae | Colobopsis_conithorax_VAN085 | Colobopsis conithorax | Vanuatu: Tanna; 0.3 km NE Nukneniel | worker | 19.58 S 169.31 E | 46 |
| ASU-SIBR00001774 | Wetterer_#313 | Formicinae | Colobopsis_conithorax_VAN496 | Colobopsis conithorax | Vanuatu: Efate; Pang Pang | worker | 17.67 S 168.54 E | 10 |
| ASU-SIBR00001632 | CR111104-26 | Myrmicinae | Crematogaster_abrupta_VAN086* | Crematogaster abrupta | Vanuatu: Efate; 3.5 km NWW Epao | worker | 17.61 S 168.47 E | 241 |
| ASU-SIBR00001723 | BYU190530-01 | Myrmicinae | Crematogaster_bicolor_VAN087* | Crematogaster bicolor | Vanuatu: Pentecost; 1.3 km SE Ranmawat | worker | 15.81 S 168.18 E | 95 |
| ASU-SIBR00001724 | BYU190530-01 | Myrmicinae | Crematogaster_bicolor_VAN088 | Crematogaster bicolor | Vanuatu: Pentecost; 1.3 km SE Ranmawat | worker | 15.81 S 168.18 E | 95 |
| ASU-SIBR00001634 | CR111116-19-08 | Ponerinae | Cryptopone_fusciceps_VAN089 | Cryptopone fusciceps | Vanuatu: Espiritu Santo; Mt. Tanakar (4.5 km NW Tatafo) | worker | 15.37 S 166.98 E | 705 |
| ASU-SIBR00001635 | CR120702-20-05 | Ponerinae | Cryptopone_fusciceps_VAN090* | Cryptopone fusciceps | Vanuatu: Espiritu Santo; Mt. Voutemele (11 km SE Penaoru) | worker | 15.04 S 166.69 E | 825 |
| ASU-SIBR00001636 | CR120624-29-06 | Ponerinae | Cryptopone_fusciceps_VAN091 | Cryptopone fusciceps | Vanuatu: Espiritu Santo; Mt. Saratsi (9 km E Penaoru) | worker | 14.98 S 166.66 E | 950 |
| ASU-SIBR00001633 | CR111110-11-13 | Ponerinae | Cryptopone_fusciceps_VAN092 | Cryptopone fusciceps | Vanuatu: Espiritu Santo; Loru (8 km SE Hog Harbour) | worker | 15.2 S 167.15 E | 129 |
| ASU-SIBR00001638 | CR120620-38 | Ponerinae | Cryptopone_spVAN01_VAN093* | Cryptopone spVAN01 | Vanuatu: Espiritu Santo; Mt. Wutman (6 km E Penaoru) | worker | 14.97 S 166.66 E | 1007 |

| | | | | | | | | |
|---|---|---|---|---|---|---|---|---|
| ASU-SIBR00001639 | CR120625-45 | Ponerinae | Cryptopone_spVAN01_VAN094 | Cryptopone spVAN01 | Vanuatu: Espiritu Santo; Mt. Saratsi (9 km E Penaoru) | worker | 14.98 S 166.66 E | 950 |
| ASU-SIBR00001646 | CR111116-14-01 | Proceratiinae | Discothyrea_spVAN01_VAN100 | Discothyrea spVAN01 | Vanuatu: Espiritu Santo; Mt. Tanakar (4.5 km NW Tatafo) | queen | 15.37 S 166.98 E | 705 |
| ASU-SIBR00001645 | CR120624-11 | Proceratiinae | Discothyrea_spVAN01_VAN101* | Discothyrea spVAN01 | Vanuatu: Espiritu Santo; Mt. Saratsi (9 km E Penaoru) | queen | 14.98 S 166.68 E | 1311 |
| ASU-SIBR00001640 | CR111116-08-03 | Proceratiinae | Discothyrea_spVAN02_VAN095 | Discothyrea spVAN02 | Vanuatu: Espiritu Santo; Mt. Tanakar (4.5 km NW Tatafo) | worker | 15.37 S 166.98 E | 705 |
| ASU-SIBR00001641 | CR120624-40-01 | Proceratiinae | Discothyrea_spVAN02_VAN096 | Discothyrea spVAN02 | Vanuatu: Espiritu Santo; Mt. Saratsi (9 km E Penaoru) | worker | 14.99 S 166.66 E | 671 |
| ASU-SIBR00001642 | CR120702-07-10 | Proceratiinae | Discothyrea_spVAN02_VAN097 | Discothyrea spVAN02 | Vanuatu: Espiritu Santo; Mt. Voutemele (11 km SE Penaoru) | worker | 15.04 S 166.69 E | 825 |
| ASU-SIBR00001643 | CR120620-12-04 | Proceratiinae | Discothyrea_spVAN02_VAN098* | Discothyrea spVAN02 | Vanuatu: Espiritu Santo; Mt. Wutman (6 km E Penaoru) | worker | 14.97 S 166.66 E | 1007 |
| ASU-SIBR00001644 | CR120630-09-14 | Proceratiinae | Discothyrea_spVAN02_VAN099 | Discothyrea spVAN02 | Vanuatu: Espiritu Santo; Cons. Site (5 km NE Penaoru) | worker | 14.95 S 166.63 E | 380 |
| ASU-SIBR00001649 | CR111116-13-01 | Ponerinae | Ectomomyrmex_spVAN01_VAN102 | Ectomomyrmex spVAN01 | Vanuatu: Espiritu Santo; Mt. Tanakar (4.5 km NW Tatafo) | worker | 15.37 S 166.98 E | 705 |
| ASU-SIBR00001650 | CR120702-25-06 | Ponerinae | Ectomomyrmex_spVAN01_VAN103 | Ectomomyrmex spVAN01 | Vanuatu: Espiritu Santo; Mt. Voutemele (11 km SE Penaoru) | worker | 15.04 S 166.68 E | 879 |
| ASU-SIBR00001647 | CR111114-04-01 | Ponerinae | Ectomomyrmex_spVAN01_VAN492* | Ectomomyrmex spVAN01 | Vanuatu: Espiritu Santo; Butmas (19 km NW Luganville) | worker | 15.35 S 167 E | 505 |
| ASU-SIBR00001648 | CR111116-04-02 | Ponerinae | Ectomomyrmex_spVAN01_VAN493 | Ectomomyrmex spVAN01 | Vanuatu: Espiritu Santo; Mt. Tanakar (4.5 km NW Tatafo) | worker | 15.37 S 166.98 E | 705 |
| ASU-SIBR00001651 | CR111116-05-04 | Myrmicinae | Eurhopalothrix_procera_VAN104 | Eurhopalothrix procera | Vanuatu: Espiritu Santo; Mt. Tanakar (4.5 km NW Tatafo) | worker | 15.37 S 166.98 E | 705 |
| ASU-SIBR00001652 | CR120620-16-05 | Myrmicinae | Eurhopalothrix_procera_VAN105* | Eurhopalothrix procera | Vanuatu: Espiritu Santo; Mt. Wutman (6 km E Penaoru) | worker | 14.97 S 166.66 E | 1007 |
| ASU-SIBR00001653 | CR120624-24-04 | Myrmicinae | Eurhopalothrix_procera_VAN106 | Eurhopalothrix procera | Vanuatu: Espiritu Santo; Mt. Saratsi (9 km E Penaoru) | worker | 14.98 S 166.66 E | 950 |
| ASU-SIBR00001654 | CR120702-17-15 | Myrmicinae | Eurhopalothrix_procera_VAN107 | Eurhopalothrix procera | Vanuatu: Espiritu Santo; Mt. Voutemele (11 km SE Penaoru) | queen | 15.04 S 166.69 E | 825 |
| ASU-SIBR00001386 | CR120702-07-07 | Amblyoponinae | Fulakora_spVAN01_VAN316 | Fulakora spVAN01 | Vanuatu: Espiritu Santo; Mt. Voutemele (11 km SE Penaoru) | worker | 15.04 S 166.69 E | 825 |
| ASU-SIBR00001387 | CR120702-24-07 | Amblyoponinae | Fulakora_spVAN01_VAN317* | Fulakora spVAN01 | Vanuatu: Espiritu Santo; Mt. Voutemele (11 km SE Penaoru) | worker | 15.04 S 166.68 E | 879 |
| ASU-SIBR00001577 | CR111101-09-04 | Ponerinae | Hypoponera_cf_confinis_VAN121* | Hypoponera cf_confinis | Vanuatu: Efate; 13 km W Port Vila | worker | 17.72 S 168.19 E | 80 |
| ASU-SIBR00001576 | CR111103-05-01 | Ponerinae | Hypoponera_confinis_VAN120* | Hypoponera confinis | Vanuatu: Efate; 3 km W Epao | worker | 17.62 S 168.47 E | 200 |
| ASU-SIBR00001578 | CR111113-03-05 | Ponerinae | Hypoponera_confinis_VAN122 | Hypoponera confinis | Vanuatu: Espiritu Santo; Butmas (19 km NW Luganville) | worker | 15.35 S 167 E | 505 |
| ASU-SIBR00001579 | CR120630-08-11 | Ponerinae | Hypoponera_confinis_VAN123 | Hypoponera confinis | Vanuatu: Espiritu Santo; Cons. Site (5 km NE Penaoru) | worker | 14.95 S 166.63 E | 380 |
| ASU-SIBR00001580 | CR111116-15-10 | Ponerinae | Hypoponera_eutrepta_VAN110* | Hypoponera eutrepta | Vanuatu: Espiritu Santo; Mt. Tanakar (4.5 km NW Tatafo) | worker | 15.37 S 166.98 E | 705 |
| ASU-SIBR00001570 | CR111103-59 | Ponerinae | Hypoponera_pruinosa_VAN111 | Hypoponera pruinosa | Vanuatu: Efate; 3 km W Epao | worker | 17.62 S 168.47 E | 200 |
| ASU-SIBR00001571 | CR111104-05-03 | Ponerinae | Hypoponera_pruinosa_VAN112 | Hypoponera pruinosa | Vanuatu: Efate; 3.5 km NWW Epao | worker | 17.61 S 168.47 E | 241 |
| ASU-SIBR00001572 | CR111114-48 | Ponerinae | Hypoponera_pruinosa_VAN113 | Hypoponera pruinosa | Vanuatu: Espiritu Santo; Mt. Tanakar (4.5 km NW Tatafo) | worker | 15.37 S 166.98 E | 705 |
| ASU-SIBR00001573 | CR120702-25-07 | Ponerinae | Hypoponera_pruinosa_VAN114* | Hypoponera pruinosa | Vanuatu: Espiritu Santo; Mt. Voutemele (11 km SE Penaoru) | worker | 15.04 S 166.68 E | 879 |
| ASU-SIBR00001801 | CR120619-04-07 | Ponerinae | Hypoponera_pruinosa_VAN116 | Hypoponera pruinosa | Vanuatu: Espiritu Santo; Mt. Wutman (6 km E Penaoru) | worker | 14.97 S 166.66 E | 968 |

| | | | | | | | | |
|---|---|---|---|---|---|---|---|---|
| ASU-SIBR00001575 | CR120630-09-05 | Ponerinae | Hypoponera_pruinosa_VAN117 | Hypoponera pruinosa | Vanuatu: Espiritu Santo; Cons. Site (5 km NE Penaoru) | worker | 14.95 S 166.63 E | 380 |
| ASU-SIBR00001581 | CR120630-05-02 | Ponerinae | Hypoponera_punctatissima_VAN118* | Hypoponera punctatissima | Vanuatu: Espiritu Santo; Cons. Site (5 km NE Penaoru) | worker | 14.95 S 166.63 E | 380 |
| ASU-SIBR00001725 | BYU180512-05 | Ponerinae | Hypoponera_punctatissima_VAN119 | Hypoponera punctatissima | Vanuatu: Erromango; 0.7 km SE Unpongkor | queen | 18.82 S 169.03 E | 43 |
| ASU-SIBR00001582 | CR120624-32-10 | Ponerinae | Hypoponera_vitiensis_VAN109* | Hypoponera vitiensis | Vanuatu: Espiritu Santo; Mt. Saratsi (9 km E Penaoru) | worker | 14.99 S 166.66 E | 671 |
| ASU-SIBR00001585 | CR111104-17 | Ponerinae | Leptogenys_foreli_VAN126* | Leptogenys foreli | Vanuatu: Efate; 3.5 km NWW Epao | worker | 17.61 S 168.47 E | 241 |
| ASU-SIBR00001586 | CR111110-19 | Ponerinae | Leptogenys_foreli_VAN127 | Leptogenys foreli | Vanuatu: Espiritu Santo; Loru (8 km SE Hog Harbour) | worker | 15.2 S 167.15 E | 129 |
| ASU-SIBR00001587 | CR111111-13 | Ponerinae | Leptogenys_foreli_VAN128 | Leptogenys foreli | Vanuatu: Espiritu Santo; Blue Hole (21 km N Luganville) | worker | 15.31 S 167.17 E | 11 |
| ASU-SIBR00001588 | CR111114-07-01 | Ponerinae | Leptogenys_hebrideana_VAN129* | Leptogenys hebrideana | Vanuatu: Espiritu Santo; Mt. Tanakar (4.5 km NW Tatafo) | worker | 15.37 S 166.98 E | 705 |
| ASU-SIBR00001589 | CR111110-07-06 | Ponerinae | Leptogenys_hebrideana_VAN130 | Leptogenys hebrideana | Vanuatu: Espiritu Santo; Loru (8 km SE Hog Harbour) | worker | 15.2 S 167.15 E | 129 |
| ASU-SIBR00001593 | CR120619-05-11 | Ponerinae | Leptogenys_hebrideana_VAN134 | Leptogenys hebrideana | Vanuatu: Espiritu Santo; Mt. Wutman (6 km E Penaoru) | worker | 14.97 S 166.66 E | 968 |
| ASU-SIBR00001590 | CR120624-17-04 | Ponerinae | Leptogenys_spVAN01_VAN131 | Leptogenys spVAN01 | Vanuatu: Espiritu Santo; Mt. Saratsi (9 km E Penaoru) | worker | 14.98 S 166.67 E | 1119 |
| ASU-SIBR00001591 | CR120702-16-01 | Ponerinae | Leptogenys_spVAN01_VAN132* | Leptogenys spVAN01 | Vanuatu: Espiritu Santo; Mt. Voutemele (11 km SE Penaoru) | worker | 15.04 S 166.69 E | 825 |
| ASU-SIBR00001592 | CR120620-04-01 | Ponerinae | Leptogenys_spVAN01_VAN133 | Leptogenys spVAN01 | Vanuatu: Espiritu Santo; Mt. Wutman (6 km E Penaoru) | worker | 14.97 S 166.66 E | 1007 |
| ASU-SIBR00001456 | CR111110-09-10 | Myrmicinae | Lordomyrma_spVAN01_VAN294* | Lordomyrma spVAN01 | Vanuatu: Espiritu Santo; Loru (8 km SE Hog Harbour) | queen | 15.2 S 167.15 E | 129 |
| ASU-SIBR00001594 | CR111103-40 | Myrmicinae | Monomorium_floricola_VAN135 | Monomorium floricola | Vanuatu: Efate; 3 km W Epao | worker | 17.62 S 168.47 E | 200 |
| ASU-SIBR00001595 | CR111101-09-08 | Myrmicinae | Monomorium_floricola_VAN136* | Monomorium floricola | Vanuatu: Efate; 13 km W Port Vila | worker | 17.72 S 168.19 E | 80 |
| ASU-SIBR00001596 | CR111116-01-06 | Myrmicinae | Monomorium_floricola_VAN137 | Monomorium floricola | Vanuatu: Espiritu Santo; Mt. Tanakar (4.5 km NW Tatafo) | worker | 15.37 S 166.98 E | 705 |
| ASU-SIBR00001597 | CR120624-29-04 | Myrmicinae | Monomorium_floricola_VAN138 | Monomorium floricola | Vanuatu: Espiritu Santo; Mt. Saratsi (9 km E Penaoru) | worker | 14.98 S 166.66 E | 950 |
| ASU-SIBR00001598 | CR111118-04 | Myrmicinae | Monomorium_floricola_VAN139 | Monomorium floricola | Vanuatu: Espiritu Santo; Turtle Isl. (11 kmS Luganville) | worker | 15.61 S 167.15 E | 7 |
| ASU-SIBR00001599 | CR120620-15-04 | Myrmicinae | Myrmecina_spVAN01_VAN143* | Myrmecina spVAN01 | Vanuatu: Espiritu Santo; Mt. Wutman (6 km E Penaoru) | worker | 14.97 S 166.66 E | 1007 |
| ASU-SIBR00001600 | CR120702-15-02 | Myrmicinae | Myrmecina_spVAN01_VAN144 | Myrmecina spVAN01 | Vanuatu: Espiritu Santo; Mt. Voutemele (11 km SE Penaoru) | worker | 15.04 S 166.69 E | 825 |
| ASU-SIBR00001601 | CR111111-04-07 | Myrmicinae | Myrmecina_spVAN01_VAN145 | Myrmecina spVAN01 | Vanuatu: Espiritu Santo; Blue Hole (21 km N Luganville) | worker | 15.31 S 167.17 E | 11 |
| ASU-SIBR00001602 | CR120624-35-04 | Myrmicinae | Myrmecina_spVAN01_VAN146 | Myrmecina spVAN01 | Vanuatu: Espiritu Santo; Mt. Saratsi (9 km E Penaoru) | worker | 14.99 S 166.66 E | 671 |
| ASU-SIBR00001603 | CR111116-04-03 | Myrmicinae | Myrmecina_spVAN01_VAN147 | Myrmecina spVAN01 | Vanuatu: Espiritu Santo; Mt. Tanakar (4.5 km NW Tatafo) | worker | 15.37 S 166.98 E | 705 |
| ASU-SIBR00001604 | CR111103-08-03 | Myrmicinae | Myrmecina_spVAN02_VAN148 | Myrmecina spVAN02 | Vanuatu: Efate; 3 km W Epao | worker | 17.62 S 168.47 E | 200 |
| ASU-SIBR00001605 | CR111104-08-05 | Myrmicinae | Myrmecina_spVAN02_VAN149* | Myrmecina spVAN02 | Vanuatu: Efate; 3.5 km NWW Epao | worker | 17.61 S 168.47 E | 241 |
| ASU-SIBR00001606 | CR111114-07-02 | Myrmicinae | Myrmecina_spVAN03_VAN150 | Myrmecina spVAN03 | Vanuatu: Espiritu Santo; Mt. Tanakar (4.5 km NW Tatafo) | worker | 15.37 S 166.98 E | 705 |
| ASU-SIBR00001607 | CR120619-09-05 | Myrmicinae | Myrmecina_spVAN03_VAN151* | Myrmecina spVAN03 | Vanuatu: Espiritu Santo; Mt. Wutman (6 km E Penaoru) | worker | 14.97 S 166.66 E | 968 |

| | | | | | | | | |
|---|---|---|---|---|---|---|---|---|
| ASU-SIBR00001608 | CR120624-29-01 | Myrmicinae | Myrmecina_spVAN03_VAN152 | Myrmecina spVAN03 | Vanuatu: Espiritu Santo; Mt. Saratsi (9 km E Penaoru) | worker | 14.98 S 166.66 E | 950 |
| ASU-SIBR00001545 | CR111118-06 | Formicinae | Nylanderia_bourbonica_VAN153* | Nylanderia bourbonica | Vanuatu: Espiritu Santo; Turtle Isl. (11 kmS Luganville) | worker | 15.61 S 167.15 E | 7 |
| ASU-SIBR00001726 | BYU180612-01 | Formicinae | Nylanderia_cf_bourbonica_VAN154 | Nylanderia bourbonica | Vanuatu: Efate; Devil's Point Rd. (1 km SW Mele Maat) | worker | 17.68 S 168.25 E | 13 |
| ASU-SIBR00001544 | CR111103-51 | Formicinae | Nylanderia_glabrior_VAN155 | Nylanderia vaga-glabrior | Vanuatu: Efate; 3 km W Epao | worker | 17.62 S 168.47 E | 200 |
| ASU-SIBR00001540 | CR120624-34-01 | Formicinae | Nylanderia_spVAN01_VAN158* | Nylanderia spVAN01 | Vanuatu: Espiritu Santo; Mt. Saratsi (9 km E Penaoru) | worker | 14.99 S 166.66 E | 671 |
| ASU-SIBR00001541 | CR120702-18-03 | Formicinae | Nylanderia_spVAN01_VAN159 | Nylanderia spVAN01 | Vanuatu: Espiritu Santo; Mt. Voutemele (11 km SE Penaoru) | worker | 15.04 S 166.69 E | 825 |
| ASU-SIBR00001542 | CR120620-13-01 | Formicinae | Nylanderia_spVAN01_VAN160 | Nylanderia spVAN01 | Vanuatu: Espiritu Santo; Mt. Wutman (6 km E Penaoru) | worker | 14.97 S 166.66 E | 1007 |
| ASU-SIBR00001727 | BYU180512-05 | Formicinae | Nylanderia_vaga_VAN156 | Nylanderia vaga-glabrior | Vanuatu: Erromango; 0.7 km SE Unpongkor | worker | 18.82 S 169.03 E | 43 |
| ASU-SIBR00001728 | BYU190603-01 | Formicinae | Nylanderia_vaga_VAN157 | Nylanderia vaga-glabrior | Vanuatu: Tanna; 0.6 km W Lowkahmal | worker | 19.45 S 169.31 E | 336 |
| ASU-SIBR00001535 | CR111103-34 | Formicinae | Nylanderia_vaga_VAN162 | Nylanderia vaga-glabrior | Vanuatu: Efate; 3 km W Epao | worker | 17.62 S 168.47 E | 200 |
| ASU-SIBR00001536 | CR111101-12 | Formicinae | Nylanderia_vaga_VAN163 | Nylanderia vaga-glabrior | Vanuatu: Efate; 13 km W Port Vila | worker | 17.72 S 168.19 E | 80 |
| ASU-SIBR00001538 | CR111116-07-02 | Formicinae | Nylanderia_vaga_VAN164 | Nylanderia vaga-glabrior | Vanuatu: Espiritu Santo; Mt. Tanakar (4.5 km NW Tatafo) | worker | 15.37 S 166.98 E | 705 |
| ASU-SIBR00001539 | CR120702-08-09 | Formicinae | Nylanderia_vaga_VAN165 | Nylanderia vaga-glabrior | Vanuatu: Espiritu Santo; Mt. Voutemele (11 km SE Penaoru) | worker | 15.04 S 166.69 E | 825 |
| ASU-SIBR00001537 | CR111113-10-09 | Formicinae | Nylanderia_vaga_VAN166* | Nylanderia vaga-glabrior | Vanuatu: Espiritu Santo; Butmas (19 km NW Luganville) | worker | 15.35 S 167 E | 505 |
| ASU-SIBR00001771 | Wetterer_#353 | Formicinae | Nylanderia_vaga_VAN167 | Nylanderia vaga-glabrior | Vanuatu: Tanna; Manuapen | worker | 19.55 S 169.48 E | 63 |
| ASU-SIBR00001551 | CR120610-01 | Ponerinae | Odontomachus_malignus_VAN169* | Odontomachus malignus | Vanuatu: Espiritu Santo; Oyster Isl. (16 km NNE Luganville) | worker | 15.38 S 167.19 E | 1 |
| ASU-SIBR00001547 | CR111103-02-02 | Ponerinae | Odontomachus_simillimus_VAN170 | Odontomachus simillimus | Vanuatu: Efate; 3 km W Epao | worker | 17.62 S 168.47 E | 200 |
| ASU-SIBR00001729 | BYU180512-04 | Ponerinae | Odontomachus_simillimus_VAN171 | Odontomachus simillimus | Vanuatu: Erromango; 0.7 km SE Unpongkor | queen | 18.82 S 169.03 E | 43 |
| ASU-SIBR00001548 | CR111110-09-02 | Ponerinae | Odontomachus_simillimus_VAN172 | Odontomachus simillimus | Vanuatu: Espiritu Santo; Loru (8 km SE Hog Harbour) | worker | 15.2 S 167.15 E | 129 |
| ASU-SIBR00001549 | CR120624-38-01 | Ponerinae | Odontomachus_simillimus_VAN173 | Odontomachus simillimus | Vanuatu: Espiritu Santo; Mt. Saratsi (9 km E Penaoru) | worker | 14.99 S 166.66 E | 671 |
| ASU-SIBR00001550 | CR111114-46 | Ponerinae | Odontomachus_simillimus_VAN174* | Odontomachus simillimus | Vanuatu: Espiritu Santo; Mt. Tanakar (4.5 km NW Tatafo) | worker | 15.37 S 166.98 E | 705 |
| ASU-SIBR00001776 | CR120702-09-01 | Ponerinae | Odontomachus_simillimus_VAN175 | Odontomachus simillimus | Vanuatu: Espiritu Santo; Mt. Voutemele (11 km SE Penaoru) | worker | 15.04 S 166.69 E | 825 |
| ASU-SIBR00001730 | BYU180608-01 | Ponerinae | Odontomachus_simillimus_VAN176 | Odontomachus simillimus | Vanuatu: Gaua; 3.5 km SW Avira | worker | 14.25 S 167.57 E | 221 |
| ASU-SIBR00001731 | BYU190522-01 | Ponerinae | Odontomachus_simillimus_VAN177 | Odontomachus simillimus | Vanuatu: Maewo; 0.4 km SW Baitora | worker | 15.21 S 168.11 E | 22 |
| ASU-SIBR00001732 | BYU180524-01 | Ponerinae | Odontomachus_simillimus_VAN178 | Odontomachus simillimus | Vanuatu: Malakula; 4.5 km SE Litslits | worker | 16.15 S 167.47 E | 44 |
| ASU-SIBR00001768 | Wetterer_#351 | Ponerinae | Odontomachus_simillimus_VAN179 | Odontomachus simillimus | Vanuatu: Tanna; Manuapen | worker | 19.55 S 169.48 E | 63 |
| ASU-SIBR00001395 | CR111116-13-02 | Dorylinae | Ooceraea_spVAN01_VAN379* | Ooceraea spVAN01 | Vanuatu: Espiritu Santo; Mt. Tanakar (4.5 km NW Tatafo) | worker | 15.37 S 166.98 E | 705 |
| ASU-SIBR00001543 | CR111113-12 | Formicinae | Paraparatrechina_minutula_VAN161 | Paraparatrechina minutula | Vanuatu: Espiritu Santo; Butmas (19 km NW Luganville) | queen | 15.35 S 167 E | 505 |

| | | | | | | | | |
|---|---|---|---|---|---|---|---|---|
| ASU-SIBR00001552 | CR111103-06-05 | Formicinae | Paraparatrechina_minutula_VAN180 | Paraparatrechina minutula | Vanuatu: Efate; 3 km W Epao | worker | 17.62 S 168.47 E | 200 |
| ASU-SIBR00001553 | CR111101-05-12 | Formicinae | Paraparatrechina_minutula_VAN181 | Paraparatrechina minutula | Vanuatu: Efate; 13 km W Port Vila | worker | 17.72 S 168.19 E | 80 |
| ASU-SIBR00001554 | CR111111-02-07 | Formicinae | Paraparatrechina_minutula_VAN182 | Paraparatrechina minutula | Vanuatu: Espiritu Santo; Blue Hole (21 km N Luganville) | worker | 15.31 S 167.17 E | 11 |
| ASU-SIBR00001555 | CR120624-36-06 | Formicinae | Paraparatrechina_minutula_VAN183* | Paraparatrechina minutula | Vanuatu: Espiritu Santo; Mt. Saratsi (9 km E Penaoru) | worker | 14.99 S 166.66 E | 671 |
| ASU-SIBR00001558 | CR120620-16-04 | Formicinae | Paraparatrechina_minutula_VAN184 | Paraparatrechina minutula | Vanuatu: Espiritu Santo; Mt. Wutman (6 km E Penaoru) | worker | 14.97 S 166.66 E | 1007 |
| ASU-SIBR00001556 | CR111116-16-02 | Formicinae | Paraparatrechina_minutula_VAN185 | Paraparatrechina minutula | Vanuatu: Espiritu Santo; Mt. Tanakar (4.5 km NW Tatafo) | worker | 15.37 S 166.98 E | 705 |
| ASU-SIBR00001557 | CR120702-29-11 | Formicinae | Paraparatrechina_minutula_VAN186 | Paraparatrechina minutula | Vanuatu: Espiritu Santo; Mt. Voutemele (11 km SE Penaoru) | worker | 15.04 S 166.68 E | 879 |
| ASU-SIBR00001777 | Malkin_19580820 | Formicinae | Paraparatrechina_minutula_VAN187 | Paraparatrechina minutula | Vanuatu: Maewo; Nasava (above Nasava) | worker | 15.15 S 168.12 E | NA |
| ASU-SIBR00001561 | CR120625-56 | Formicinae | Paraparatrechina_minutula_VAN190 | Paraparatrechina minutula | Vanuatu: Espiritu Santo; Mt. Saratsi (9 km E Penaoru) | worker | 14.98 S 166.66 E | 950 |
| ASU-SIBR00001559 | CR120702-28-08 | Formicinae | Paraparatrechina_spVAN01_VAN188* | Paraparatrechina spVAN01 | Vanuatu: Espiritu Santo; Mt. Voutemele (11 km SE Penaoru) | worker | 15.04 S 166.68 E | 879 |
| ASU-SIBR00001560 | CR120619-03-02 | Formicinae | Paraparatrechina_spVAN01_VAN189 | Paraparatrechina spVAN01 | Vanuatu: Espiritu Santo; Mt. Wutman (6 km E Penaoru) | worker | 14.97 S 166.66 E | 968 |
| ASU-SIBR00001562 | CR111116-11-11 | Dorylinae | Parasyscia_spVAN01_VAN191* | Parasyscia spVAN01 | Vanuatu: Espiritu Santo; Mt. Tanakar (4.5 km NW Tatafo) | worker | 15.37 S 166.98 E | 705 |
| ASU-SIBR00001564 | CR120619-05-10 | Dorylinae | Parasyscia_spVAN02_VAN192 | Parasyscia spVAN02 | Vanuatu: Espiritu Santo; Mt. Wutman (6 km E Penaoru) | worker | 14.97 S 166.66 E | 968 |
| ASU-SIBR00001563 | CR120702-02-03 | Dorylinae | Parasyscia_spVAN02_VAN193* | Parasyscia spVAN02 | Vanuatu: Espiritu Santo; Mt. Voutemele (11 km SE Penaoru) | worker | 15.04 S 166.69 E | 825 |
| ASU-SIBR00001566 | CR120702-31 | Dorylinae | Parasyscia_spVAN03_VAN194 | Parasyscia spVAN03 | Vanuatu: Espiritu Santo; Mt. Voutemele (11 km SE Penaoru) | worker | 15.04 S 166.68 E | 879 |
| ASU-SIBR00001565 | CR120702-10-07 | Dorylinae | Parasyscia_spVAN03_VAN494* | Parasyscia spVAN03 | Vanuatu: Espiritu Santo; Mt. Voutemele (11 km SE Penaoru) | worker | 15.04 S 166.69 E | 825 |
| ASU-SIBR00001567 | CR111102-16 | Formicinae | Paratrechina_longicornis_VAN195* | Paratrechina longicornis | Vanuatu: Efate; 0.9 km SW Ulei | worker | 17.57 S 168.27 E | 83 |
| ASU-SIBR00001568 | CR111031-05 | Formicinae | Paratrechina_longicornis_VAN196 | Paratrechina longicornis | Vanuatu: Efate; Port Vila | worker | 17.73 S 168.31 E | 9 |
| ASU-SIBR00001733 | BYU180512-05 | Formicinae | Paratrechina_longicornis_VAN197 | Paratrechina longicornis | Vanuatu: Erromango; 0.7 km SE Unpongkor | worker | 18.82 S 169.03 E | 43 |
| ASU-SIBR00001569 | CR120624-25-09 | Formicinae | Paratrechina_longicornis_VAN198 | Paratrechina longicornis | Vanuatu: Espiritu Santo; Mt. Saratsi (9 km E Penaoru) | worker | 14.98 S 166.66 E | 950 |
| ASU-SIBR00001734 | BYU190523-01 | Formicinae | Paratrechina_longicornis_VAN199 | Paratrechina longicornis | Vanuatu: Maewo; 3 km S Marino | worker | 14.95 S 168.06 E | 21 |
| ASU-SIBR00001498 | CR111101-06-09 | Ponerinae | Parvaponera_darwinii_VAN279* | Parvaponera darwinii | Vanuatu: Efate; 13 km W Port Vila | queen | 17.72 S 168.19 E | 80 |
| ASU-SIBR00001499 | CR120617-01 | Ponerinae | Parvaponera_darwinii_VAN280 | Parvaponera darwinii | Vanuatu: Espiritu Santo; Unity Park (Luganville) | queen | 15.51 S 167.17 E | 5 |
| ASU-SIBR00001509 | CR111103-07-02 | Myrmicinae | Pheidole_epaoensis_VAN218* | Pheidole epaoensis | Vanuatu: Efate; 3 km W Epao | worker | 17.62 S 168.47 E | 200 |
| ASU-SIBR00001764 | Wetterer_#272 | Myrmicinae | Pheidole_epaoensis_VAN219 | Pheidole epaoensis | Vanuatu: Efate; Worowloa (Port Vila) | worker | 17.66 S 168.43 E | NA |
| ASU-SIBR00001507 | Malkin_19580822 | Myrmicinae | Pheidole_fervens_VAN200* | Pheidole fervens | Vanuatu: Espiritu Santo; NA | worker | NA | NA |
| ASU-SIBR00001735 | BYU190515-03 | Myrmicinae | Pheidole_megacephala_VAN201 | Pheidole megacephala | Vanuatu: Ambrym; 5.6 km NE Port Vato | worker | 16.3 S 168.09 E | 344 |
| ASU-SIBR00001508 | CR111101-26 | Myrmicinae | Pheidole_megacephala_VAN202* | Pheidole megacephala | Vanuatu: Efate; 13 km W Port Vila | worker | 17.72 S 168.19 E | 80 |

| | | | | | | | | |
|---|---|---|---|---|---|---|---|---|
| ASU-SIBR00001522 | CR111103-01-14 | Myrmicinae | Pheidole_nindi_VAN226 | Pheidole nindi | Vanuatu: Efate; 3 km W Epao | worker | 17.62 S 168.47 E | 200 |
| ASU-SIBR00001523 | CR111102-20 | Myrmicinae | Pheidole_nindi_VAN227 | Pheidole nindi | Vanuatu: Efate; 0.9 km SW Ulei | worker | 17.57 S 168.27 E | 83 |
| ASU-SIBR00001524 | CR111110-02-06 | Myrmicinae | Pheidole_nindi_VAN228* | Pheidole nindi | Vanuatu: Espiritu Santo; Loru (8 km SE Hog Harbour) | worker | 15.2 S 167.15 E | 129 |
| ASU-SIBR00001525 | CR111116-47 | Myrmicinae | Pheidole_nindi_VAN229 | Pheidole nindi | Vanuatu: Espiritu Santo; Mt. Tanakar (4.5 km NW Tatafo) | worker | 15.37 S 166.98 E | 705 |
| ASU-SIBR00001751 | CR120702-27-14 | Myrmicinae | Pheidole_nindi_VAN230 | Pheidole nindi | Vanuatu: Espiritu Santo; Mt. Voutemele (11 km SE Penaoru) | worker | 15.04 S 166.68 E | 879 |
| ASU-SIBR00001526 | CR120624-33-03 | Myrmicinae | Pheidole_nindi_VAN231 | Pheidole nindi | Vanuatu: Espiritu Santo; Mt. Saratsi (9 km E Penaoru) | worker | 14.99 S 166.66 E | 671 |
| ASU-SIBR00001527 | CR120620-17-02 | Myrmicinae | Pheidole_nindi_VAN232 | Pheidole nindi | Vanuatu: Espiritu Santo; Mt. Wutman (6 km E Penaoru) | worker | 14.97 S 166.66 E | 1007 |
| ASU-SIBR00001530 | CR120624-16 | Myrmicinae | Pheidole_nivanuatu_VAN235 | Pheidole nivanuatu | Vanuatu: Espiritu Santo; Mt. Saratsi (9 km E Penaoru) | worker | 14.99 S 166.66 E | 1431 |
| ASU-SIBR00001531 | CR111116-02-03 | Myrmicinae | Pheidole_nivanuatu_VAN236 | Pheidole nivanuatu | Vanuatu: Espiritu Santo; Mt. Tanakar (4.5 km NW Tatafo) | worker | 15.37 S 166.98 E | 705 |
| ASU-SIBR00001532 | CR120702-22-06 | Myrmicinae | Pheidole_nivanuatu_VAN237 | Pheidole nivanuatu | Vanuatu: Espiritu Santo; Mt. Voutemele (11 km SE Penaoru) | worker | 15.04 S 166.68 E | 879 |
| ASU-SIBR00001533 | CR120630-04-06 | Myrmicinae | Pheidole_nivanuatu_VAN238* | Pheidole nivanuatu | Vanuatu: Espiritu Santo; Cons. Site (5 km NE Penaoru) | worker | 14.95 S 166.63 E | 380 |
| ASU-SIBR00001762 | Malkin_19580906 | Myrmicinae | Pheidole_oceanica_VAN205 | Pheidole oceanica | Vanuatu: Ambae; Duin Dui | worker | 15.37 S 167.75 E | 101 |
| ASU-SIBR00001500 | CR111103-11-16 | Myrmicinae | Pheidole_oceanica_VAN206 | Pheidole oceanica | Vanuatu: Efate; 3 km W Epao | worker | 17.62 S 168.47 E | 200 |
| ASU-SIBR00001501 | CR111101-06-06 | Myrmicinae | Pheidole_oceanica_VAN207 | Pheidole oceanica | Vanuatu: Efate; 13 km W Port Vila | worker | 17.72 S 168.19 E | 80 |
| ASU-SIBR00001502 | CR120630-11 | Myrmicinae | Pheidole_oceanica_VAN208* | Pheidole oceanica | Vanuatu: Espiritu Santo; Cons. Site (5 km NE Penaoru) | worker | 14.95 S 166.63 E | 380 |
| ASU-SIBR00001503 | CR111108-01-07 | Myrmicinae | Pheidole_oceanica_VAN209 | Pheidole oceanica | Vanuatu: Espiritu Santo; Loru (8 km SE Hog Harbour) | worker | 15.2 S 167.15 E | 129 |
| ASU-SIBR00001504 | CR111114-47 | Myrmicinae | Pheidole_oceanica_VAN210 | Pheidole oceanica | Vanuatu: Espiritu Santo; Mt. Tanakar (4.5 km NW Tatafo) | worker | 15.37 S 166.98 E | 705 |
| ASU-SIBR00001505 | CR120625-53 | Myrmicinae | Pheidole_oceanica_VAN211 | Pheidole oceanica | Vanuatu: Espiritu Santo; Mt. Saratsi (9 km E Penaoru) | worker | 14.98 S 166.66 E | 950 |
| ASU-SIBR00001506 | CR120702-20-03 | Myrmicinae | Pheidole_oceanica_VAN212 | Pheidole oceanica | Vanuatu: Espiritu Santo; Mt. Voutemele (11 km SE Penaoru) | worker | 15.04 S 166.69 E | 825 |
| ASU-SIBR00001761 | Malkin_19580904 | Myrmicinae | Pheidole_oceanica_VAN213 | Pheidole oceanica | Vanuatu: Maewo; Nasava (above Nasava) | worker | 15.15 S 168.12 E | NA |
| ASU-SIBR00001759 | Malkin_19580915 | Myrmicinae | Pheidole_oceanica_VAN214 | Pheidole oceanica | Vanuatu: Malakula; Amok (Amokh) | worker | 16.06 S 167.23 E | 520 |
| ASU-SIBR00001736 | BYU190528-01 | Myrmicinae | Pheidole_oceanica_VAN215 | Pheidole oceanica | Vanuatu: Pentecost; 0.6 km N Wali | worker | 15.91 S 168.19 E | 17 |
| ASU-SIBR00001760 | Malkin_19580808 | Myrmicinae | Pheidole_oceanica_VAN216 | Pheidole oceanica | Vanuatu: Vanua Lava; Sola | worker | 13.88 S 167.55 E | 20 |
| ASU-SIBR00001521 | CR120624-15 | Myrmicinae | Pheidole_spVAN01_VAN225* | Pheidole spVAN01 | Vanuatu: Espiritu Santo; Mt. Saratsi (9 km E Penaoru) | worker | 14.98 S 166.68 E | 1311 |
| ASU-SIBR00001528 | CR111116-16-07 | Myrmicinae | Pheidole_spVAN03_VAN233* | Pheidole spVAN03 | Vanuatu: Espiritu Santo; Mt. Tanakar (4.5 km NW Tatafo) | worker | 15.37 S 166.98 E | 705 |
| ASU-SIBR00001529 | CR111116-30 | Myrmicinae | Pheidole_spVAN03_VAN234 | Pheidole spVAN03 | Vanuatu: Espiritu Santo; Mt. Tanakar (4.5 km NW Tatafo) | worker | 15.37 S 166.98 E | 705 |
| ASU-SIBR00001534 | CR120616-03 | Myrmicinae | Pheidole_spVAN06_VAN250* | Pheidole spVAN06 | Vanuatu: Espiritu Santo; Oyster Isl. (16 km NNE Luganville) | queen | 15.38 S 167.19 E | 1 |
| ASU-SIBR00001510 | CR120630-10-03 | Myrmicinae | Pheidole_tanakarensis_VAN220 | Pheidole tanakarensis | Vanuatu: Espiritu Santo; Cons. Site (5 km NE Penaoru) | worker | 14.95 S 166.63 E | 380 |

| | | | | | | | | |
|---|---|---|---|---|---|---|---|---|
| ASU-SIBR00001511 | CR120625-54 | Myrmicinae | Pheidole_tanakarensis_VAN221* | Pheidole tanakarensis | Vanuatu: Espiritu Santo; Mt. Saratsi (9 km E Penaoru) | worker | 14.98 S 166.66 E | 950 |
| ASU-SIBR00001512 | CR111116-43 | Myrmicinae | Pheidole_tanakarensis_VAN222 | Pheidole tanakarensis | Vanuatu: Espiritu Santo; Mt. Tanakar (4.5 km NW Tatafo) | worker | 15.37 S 166.98 E | 705 |
| ASU-SIBR00001513 | CR120702-04-03 | Myrmicinae | Pheidole_tanakarensis_VAN223 | Pheidole tanakarensis | Vanuatu: Espiritu Santo; Mt. Voutemele (11 km SE Penaoru) | worker | 15.04 S 166.69 E | 825 |
| ASU-SIBR00001737 | BYU190515-02 | Myrmicinae | Pheidole_umbonata_VAN239 | Pheidole umbonata | Vanuatu: Ambrym; 5.6 km NE Port Vato | worker | 16.3 S 168.09 E | 344 |
| ASU-SIBR00001514 | CR111103-07-01 | Myrmicinae | Pheidole_umbonata_VAN240 | Pheidole umbonata | Vanuatu: Efate; 3 km W Epao | worker | 17.62 S 168.47 E | 200 |
| ASU-SIBR00001515 | CR111101-08-07 | Myrmicinae | Pheidole_umbonata_VAN241 | Pheidole umbonata | Vanuatu: Efate; 13 km W Port Vila | worker | 17.72 S 168.19 E | 80 |
| ASU-SIBR00001738 | BYU180512-06 | Myrmicinae | Pheidole_umbonata_VAN242 | Pheidole umbonata | Vanuatu: Erromango; 0.7 km SE Unpongkor | worker | 18.82 S 169.03 E | 43 |
| ASU-SIBR00001516 | CR120630-09-10 | Myrmicinae | Pheidole_umbonata_VAN243* | Pheidole umbonata | Vanuatu: Espiritu Santo; Cons. Site (5 km NE Penaoru) | worker | 14.95 S 166.63 E | 380 |
| ASU-SIBR00001517 | CR120702-30-09 | Myrmicinae | Pheidole_umbonata_VAN244 | Pheidole umbonata | Vanuatu: Espiritu Santo; Mt. Voutemele (11 km SE Penaoru) | worker | 15.04 S 166.68 E | 879 |
| ASU-SIBR00001518 | CR120624-16-01 | Myrmicinae | Pheidole_umbonata_VAN245 | Pheidole umbonata | Vanuatu: Espiritu Santo; Mt. Saratsi (9 km E Penaoru) | worker | 14.98 S 166.67 E | 1119 |
| ASU-SIBR00001520 | CR120620-30-08 | Myrmicinae | Pheidole_umbonata_VAN247 | Pheidole umbonata | Vanuatu: Espiritu Santo; Mt. Wutman (6 km E Penaoru) | worker | 14.97 S 166.66 E | 1007 |
| ASU-SIBR00001767 | Malkin_19580904 | Myrmicinae | Pheidole_umbonata_VAN248 | Pheidole umbonata | Vanuatu: Maewo; Nasava (above Nasava) | worker | 15.15 S 168.12 E | NA |
| ASU-SIBR00001766 | Malkin_19580808 | Myrmicinae | Pheidole_umbonata_VAN249 | Pheidole umbonata | Vanuatu: Vanua Lava; Sola | worker | 13.88 S 167.55 E | 20 |
| ASU-SIBR00001473 | Wetterer_#270 | Formicinae | Plagiolepis_alluaudi_VAN251 | Plagiolepis alluaudi | Vanuatu: Efate; Worowloa (Port Vila) | worker | 17.66 S 168.43 E | NA |
| ASU-SIBR00001474 | Wetterer_#349 | Formicinae | Plagiolepis_alluaudi_VAN252* | Plagiolepis alluaudi | Vanuatu: Tanna; S ash plain (locality uncertain) | worker | NA | NA |
| ASU-SIBR00001739 | BYU190515-05 | Formicinae | Polyrhachis_aurea_fiorii_VAN253 | Polyrhachis aurea_fiorii | Vanuatu: Ambrym; 5.6 km NE Port Vato | queen | 16.3 S 168.09 E | 344 |
| ASU-SIBR00001475 | CR111103-38 | Formicinae | Polyrhachis_aurea_fiorii_VAN254* | Polyrhachis aurea_fiorii | Vanuatu: Efate; 3 km W Epao | worker | 17.62 S 168.47 E | 200 |
| ASU-SIBR00001476 | CR111105-17 | Formicinae | Polyrhachis_aurea_fiorii_VAN255 | Polyrhachis aurea_fiorii | Vanuatu: Efate; Eton Beach (1km N Eton) | worker | 17.74 S 168.56 E | 9 |
| ASU-SIBR00001477 | CR120623-02 | Formicinae | Polyrhachis_aurea_fiorii_VAN256 | Polyrhachis aurea_fiorii | Vanuatu: Espiritu Santo; Mt. Saratsi (2 km E Penaoru) | worker | 14.99 S 166.62 E | 468 |
| ASU-SIBR00001478 | CR111116-19-02 | Formicinae | Polyrhachis_aurea_fiorii_VAN257 | Polyrhachis aurea_fiorii | Vanuatu: Espiritu Santo; Mt. Tanakar (4.5 km NW Tatafo) | worker | 15.37 S 166.98 E | 705 |
| ASU-SIBR00001479 | CR120702-38 | Formicinae | Polyrhachis_aurea_fiorii_VAN258 | Polyrhachis aurea_fiorii | Vanuatu: Espiritu Santo; Mt. Voutemele (11 km SE Penaoru) | worker | 15.04 S 166.68 E | 879 |
| ASU-SIBR00001740 | BYU190528-03 | Formicinae | Polyrhachis_aurea_fiorii_VAN259 | Polyrhachis aurea_fiorii | Vanuatu: Pentecost; 0.6 km N Wali | queen | 15.91 S 168.19 E | 17 |
| ASU-SIBR00001741 | BYU190603-02 | Formicinae | Polyrhachis_aurea_fiorii_VAN260 | Polyrhachis aurea_fiorii | Vanuatu: Tanna; 0.6 km W Lowkahmal | queen | 19.45 S 169.31 E | 336 |
| ASU-SIBR00001574 | CR120624-33-01 | Ponerinae | Ponera_clavicornis_VAN115 | Ponera clavicornis | Vanuatu: Espiritu Santo; Mt. Saratsi (9 km E Penaoru) | worker | 14.99 S 166.66 E | 671 |
| ASU-SIBR00001480 | CR111104-08-13 | Ponerinae | Ponera_clavicornis_VAN261* | Ponera clavicornis | Vanuatu: Efate; 3.5 km NWW Epao | worker | 17.61 S 168.47 E | 241 |
| ASU-SIBR00001482 | CR111110-03-05 | Ponerinae | Ponera_clavicornis_VAN262 | Ponera clavicornis | Vanuatu: Espiritu Santo; Loru (8 km SE Hog Harbour) | worker | 15.2 S 167.15 E | 129 |
| ASU-SIBR00001481 | CR111116-04-08 | Ponerinae | Ponera_clavicornis_VAN263 | Ponera clavicornis | Vanuatu: Espiritu Santo; Mt. Tanakar (4.5 km NW Tatafo) | worker | 15.37 S 166.98 E | 705 |
| ASU-SIBR00001483 | CR120702-27-06 | Ponerinae | Ponera_clavicornis_VAN264 | Ponera clavicornis | Vanuatu: Espiritu Santo; Mt. Voutemele (11 km SE Penaoru) | worker | 15.04 S 166.68 E | 879 |

| | | | | | | | | |
|---|---|---|---|---|---|---|---|---|
| ASU-SIBR00001484 | CR120624-24-02 | Ponerinae | Ponera_clavicornis_VAN265 | Ponera clavicornis | Vanuatu: Espiritu Santo; Mt. Saratsi (9 km E Penaoru) | worker | 14.98 S 166.66 E | 950 |
| ASU-SIBR00001485 | CR120619-01-04 | Ponerinae | Ponera_clavicornis_VAN266 | Ponera clavicornis | Vanuatu: Espiritu Santo; Mt. Wutman (6 km E Penaoru) | worker | 14.97 S 166.66 E | 968 |
| ASU-SIBR00001583 | CR111116-14-03 | Ponerinae | Ponera_incerta_VAN124 | Ponera incerta | Vanuatu: Espiritu Santo; Mt. Tanakar (4.5 km NW Tatafo) | worker | 15.37 S 166.98 E | 705 |
| ASU-SIBR00001486 | CR111101-05-08 | Ponerinae | Ponera_incerta_VAN267 | Ponera incerta | Vanuatu: Efate; 13 km W Port Vila | worker | 17.72 S 168.19 E | 80 |
| ASU-SIBR00001487 | CR120619-01-05 | Ponerinae | Ponera_incerta_VAN268* | Ponera incerta | Vanuatu: Espiritu Santo; Mt. Wutman (6 km E Penaoru) | worker | 14.97 S 166.66 E | 968 |
| ASU-SIBR00001488 | CR120624-25-03 | Ponerinae | Ponera_incerta_VAN269 | Ponera incerta | Vanuatu: Espiritu Santo; Mt. Saratsi (9 km E Penaoru) | worker | 14.98 S 166.66 E | 950 |
| ASU-SIBR00001489 | CR120702-27-07 | Ponerinae | Ponera_incerta_VAN270 | Ponera incerta | Vanuatu: Espiritu Santo; Mt. Voutemele (11 km SE Penaoru) | worker | 15.04 S 166.68 E | 879 |
| ASU-SIBR00001490 | CR111111-03-04 | Ponerinae | Ponera_incerta_VAN271 | Ponera incerta | Vanuatu: Espiritu Santo; Blue Hole (21 km N Luganville) | worker | 15.31 S 167.17 E | 11 |
| ASU-SIBR00001491 | CR111116-12-10 | Ponerinae | Ponera_incerta_VAN272 | Ponera incerta | Vanuatu: Espiritu Santo; Mt. Tanakar (4.5 km NW Tatafo) | worker | 15.37 S 166.98 E | 705 |
| ASU-SIBR00001495 | CR120624-04-01 | Ponerinae | Ponera_spVAN05_VAN276* | Ponera spVAN05 | Vanuatu: Espiritu Santo; Mt. Saratsi (9 km E Penaoru) | worker | 14.98 S 166.68 E | 1311 |
| ASU-SIBR00001496 | CR120620-27-04 | Ponerinae | Ponera_spVAN05_VAN277 | Ponera spVAN05 | Vanuatu: Espiritu Santo; Mt. Wutman (6 km E Penaoru) | worker | 14.97 S 166.66 E | 1007 |
| ASU-SIBR00001494 | CR120624-22-09 | Ponerinae | Ponera_spVAN05_VAN498 | Ponera spVAN05 | Vanuatu: Espiritu Santo; Mt. Saratsi (9 km E Penaoru) | worker | 14.98 S 166.66 E | 950 |
| ASU-SIBR00001497 | CR111104-20 | Ponerinae | Ponera_spVAN06_VAN278* | Ponera spVAN06 | Vanuatu: Efate; 3.5 km NWW Epao | worker | 17.61 S 168.47 E | 241 |
| ASU-SIBR00001492 | CR111103-05-05 | Ponerinae | Ponera_tenuis_VAN273 | Ponera tenuis | Vanuatu: Efate; 3 km W Epao | worker | 17.62 S 168.47 E | 200 |
| ASU-SIBR00001493 | CR111116-19-13 | Ponerinae | Ponera_tenuis_VAN274* | Ponera tenuis | Vanuatu: Espiritu Santo; Mt. Tanakar (4.5 km NW Tatafo) | worker | 15.37 S 166.98 E | 705 |
| ASU-SIBR00001438 | CR111103-11-01 | Amblyoponinae | Prionopelta_kraepelini_VAN281* | Prionopelta kraepelini | Vanuatu: Efate; 3 km W Epao | worker | 17.62 S 168.47 E | 200 |
| ASU-SIBR00001441 | CR111103-01-05 | Myrmicinae | Pristomyrmex_spVAN01_VAN283 | Pristomyrmex spVAN01 | Vanuatu: Efate; 3 km W Epao | worker | 17.62 S 168.47 E | 200 |
| ASU-SIBR00001442 | CR111101-01-04 | Myrmicinae | Pristomyrmex_spVAN01_VAN284 | Pristomyrmex spVAN01 | Vanuatu: Efate; 13 km W Port Vila | worker | 17.72 S 168.19 E | 80 |
| ASU-SIBR00001440 | CR111104-08-06 | Myrmicinae | Pristomyrmex_spVAN01_VAN495* | Pristomyrmex spVAN01 | Vanuatu: Efate; 3.5 km NWW Epao | worker | 17.61 S 168.47 E | 241 |
| ASU-SIBR00001443 | CR111111-05-09 | Myrmicinae | Pristomyrmex_spVAN02_VAN285 | Pristomyrmex spVAN02 | Vanuatu: Espiritu Santo; Blue Hole (21 km N Luganville) | worker | 15.31 S 167.17 E | 11 |
| ASU-SIBR00001444 | CR120630-09-07 | Myrmicinae | Pristomyrmex_spVAN02_VAN286* | Pristomyrmex spVAN02 | Vanuatu: Espiritu Santo; Cons. Site (5 km NE Penaoru) | worker | 14.95 S 166.63 E | 380 |
| ASU-SIBR00001445 | CR120624-30-03 | Proceratiinae | Proceratium_papuanum_VAN287 | Proceratium papuanum | Vanuatu: Espiritu Santo; Mt. Saratsi (9 km E Penaoru) | worker | 14.98 S 166.66 E | 950 |
| ASU-SIBR00001446 | CR111116-20-02 | Proceratiinae | Proceratium_papuanum_VAN288* | Proceratium papuanum | Vanuatu: Espiritu Santo; Mt. Tanakar (4.5 km NW Tatafo) | worker | 15.37 S 166.98 E | 705 |
| ASU-SIBR00001448 | CR120702-05-08 | Proceratiinae | Proceratium_papuanum_VAN289 | Proceratium papuanum | Vanuatu: Espiritu Santo; Mt. Voutemele (11 km SE Penaoru) | worker | 15.04 S 166.69 E | 825 |
| ASU-SIBR00001447 | CR120620-12-07 | Proceratiinae | Proceratium_papuanum_VAN290 | Proceratium papuanum | Vanuatu: Espiritu Santo; Mt. Wutman (6 km E Penaoru) | worker | 14.97 S 166.66 E | 1007 |
| ASU-SIBR00001449 | CR111111-06 | Ponerinae | Pseudoponera_stigma_VAN292 | Pseudoponera stigma | Vanuatu: Espiritu Santo; Blue Hole (21 km N Luganville) | worker | 15.31 S 167.17 E | 11 |
| ASU-SIBR00001450 | CR111114-32 | Ponerinae | Pseudoponera_stigma_VAN293* | Pseudoponera stigma | Vanuatu: Espiritu Santo; Mt. Tanakar (4.5 km NW Tatafo) | worker | 15.37 S 166.98 E | 705 |
| ASU-SIBR00001451 | CR111103-07-04 | Myrmicinae | Rogeria_stigmatica_VAN295 | Rogeria stigmatica | Vanuatu: Efate; 3 km W Epao | worker | 17.62 S 168.47 E | 200 |

| | | | | | | | | |
|---|---|---|---|---|---|---|---|---|
| ASU-SIBR00001452 | CR111103-11-02 | Myrmicinae | Rogeria_stigmatica_VAN296* | Rogeria stigmatica | Vanuatu: Efate; 3 km W Epao | worker | 17.62 S 168.47 E | 200 |
| ASU-SIBR00001453 | CR111108-02-06 | Myrmicinae | Rogeria_stigmatica_VAN297 | Rogeria stigmatica | Vanuatu: Espiritu Santo; Loru (8 km SE Hog Harbour) | worker | 15.2 S 167.15 E | 129 |
| ASU-SIBR00001454 | CR120624-34-06 | Myrmicinae | Rogeria_stigmatica_VAN298 | Rogeria stigmatica | Vanuatu: Espiritu Santo; Mt. Saratsi (9 km E Penaoru) | worker | 14.99 S 166.66 E | 671 |
| ASU-SIBR00001455 | CR111116-20-03 | Myrmicinae | Rogeria_stigmatica_VAN299 | Rogeria stigmatica | Vanuatu: Espiritu Santo; Mt. Tanakar (4.5 km NW Tatafo) | worker | 15.37 S 166.98 E | 705 |
| ASU-SIBR00001457 | CR111103-53 | Myrmicinae | Rostromyrmex_pasohensis_VAN300* | Rostromyrmex pasohensis | Vanuatu: Efate; 3 km W Epao | worker | 17.62 S 168.47 E | 200 |
| ASU-SIBR00001465 | CR111105-16 | Myrmicinae | Solenopsis_geminata_VAN301* | Solenopsis geminata | Vanuatu: Efate; Eton Beach (1 km N Eton) | worker | 17.74 S 168.56 E | 9 |
| ASU-SIBR00001466 | CR111102-08 | Myrmicinae | Solenopsis_geminata_VAN302 | Solenopsis geminata | Vanuatu: Efate; Port Vila | worker | 17.73 S 168.31 E | 9 |
| ASU-SIBR00001467 | CR120630-06-02 | Myrmicinae | Solenopsis_papuana_VAN303* | Solenopsis papuana | Vanuatu: Espiritu Santo; Cons. Site (5 km NE Penaoru) | worker | 14.95 S 166.63 E | 380 |
| ASU-SIBR00001468 | CR120624-37-09 | Myrmicinae | Solenopsis_papuana_VAN304 | Solenopsis papuana | Vanuatu: Espiritu Santo; Mt. Saratsi (9 km E Penaoru) | worker | 14.99 S 166.66 E | 671 |
| ASU-SIBR00001469 | CR120702-18-05 | Myrmicinae | Solenopsis_papuana_VAN305 | Solenopsis papuana | Vanuatu: Espiritu Santo; Mt. Voutemele (11 km SE Penaoru) | worker | 15.04 S 166.69 E | 825 |
| ASU-SIBR00001470 | CR111103-06-04 | Myrmicinae | Solenopsis_spVAN04_VAN313* | Solenopsis spVAN04 | Vanuatu: Efate; 3 km W Epao | worker | 17.62 S 168.47 E | 200 |
| ASU-SIBR00001471 | CR111113-10-10 | Myrmicinae | Solenopsis_spVAN04_VAN314 | Solenopsis spVAN04 | Vanuatu: Espiritu Santo; Butmas (19 km NW Luganville) | worker | 15.35 S 167 E | 505 |
| ASU-SIBR00001472 | CR120613-03-02 | Myrmicinae | Solenopsis_spVAN04_VAN315 | Solenopsis spVAN04 | Vanuatu: Espiritu Santo; Oyster Isl. (16 km NNE Luganville) | worker | 15.38 S 167.19 E | 1 |
| ASU-SIBR00001380 | CR111103-11-08 | Myrmicinae | Strumigenys_emmae_VAN318 | Strumigenys emmae | Vanuatu: Efate; 3 km W Epao | worker | 17.62 S 168.47 E | 200 |
| ASU-SIBR00001381 | CR111101-06-03 | Myrmicinae | Strumigenys_emmae_VAN319 | Strumigenys emmae | Vanuatu: Efate; 13 km W Port Vila | worker | 17.72 S 168.19 E | 80 |
| ASU-SIBR00001382 | CR111111-03-13 | Myrmicinae | Strumigenys_emmae_VAN320 | Strumigenys emmae | Vanuatu: Espiritu Santo; Blue Hole (21 km N Luganville) | worker | 15.31 S 167.17 E | 11 |
| ASU-SIBR00001383 | CR120613-01-04 | Myrmicinae | Strumigenys_emmae_VAN321* | Strumigenys emmae | Vanuatu: Espiritu Santo; Oyster Isl. (16 km NNE Luganville) | worker | 15.38 S 167.19 E | 1 |
| ASU-SIBR00001369 | CR111103-06-13 | Myrmicinae | Strumigenys_frivaldszkyi_VAN322* | Strumigenys frivaldszkyi | Vanuatu: Efate; 3 km W Epao | worker | 17.62 S 168.47 E | 200 |
| ASU-SIBR00001370 | CR120624-39-10 | Myrmicinae | Strumigenys_frivaldszkyi_VAN323 | Strumigenys frivaldszkyi | Vanuatu: Espiritu Santo; Mt. Saratsi (9 km E Penaoru) | worker | 14.99 S 166.66 E | 671 |
| ASU-SIBR00001371 | CR111114-07-06 | Myrmicinae | Strumigenys_frivaldszkyi_VAN324 | Strumigenys frivaldszkyi | Vanuatu: Espiritu Santo; Mt. Tanakar (4.5 km NW Tatafo) | worker | 15.37 S 166.98 E | 705 |
| ASU-SIBR00001372 | CR120702-19-05 | Myrmicinae | Strumigenys_frivaldszkyi_VAN325 | Strumigenys frivaldszkyi | Vanuatu: Espiritu Santo; Mt. Voutemele (11 km SE Penaoru) | worker | 15.04 S 166.69 E | 825 |
| ASU-SIBR00001373 | CR111111-03-12 | Myrmicinae | Strumigenys_frivaldszkyi_VAN326 | Strumigenys frivaldszkyi | Vanuatu: Espiritu Santo; Blue Hole (21 km N Luganville) | worker | 15.31 S 167.17 E | 11 |
| ASU-SIBR00001374 | CR120620-07-03 | Myrmicinae | Strumigenys_frivaldszkyi_VAN327 | Strumigenys frivaldszkyi | Vanuatu: Espiritu Santo; Mt. Wutman (6 km E Penaoru) | worker | 14.97 S 166.66 E | 1007 |
| ASU-SIBR00001335 | CR120624-23-01 | Myrmicinae | Strumigenys_frivaldszkyi_VAN489 | Strumigenys frivaldszkyi | Vanuatu: Espiritu Santo; Mt. Saratsi (9 km E Penaoru) | queen | 14.98 S 166.66 E | 950 |
| ASU-SIBR00001355 | CR111103-01-10 | Myrmicinae | Strumigenys_godeffroyi_VAN328* | Strumigenys godeffroyi | Vanuatu: Efate; 3 km W Epao | worker | 17.62 S 168.47 E | 200 |
| ASU-SIBR00001742 | BYU180512-02 | Myrmicinae | Strumigenys_godeffroyi_VAN329 | Strumigenys godeffroyi | Vanuatu: Erromango; 2.1 km SE Unpongkor | worker | 18.83 S 169.04 E | 210 |
| ASU-SIBR00001357 | CR120624-38-06 | Myrmicinae | Strumigenys_godeffroyi_VAN331 | Strumigenys godeffroyi | Vanuatu: Espiritu Santo; Mt. Saratsi (9 km E Penaoru) | worker | 14.99 S 166.66 E | 671 |
| ASU-SIBR00001358 | CR111116-09-09 | Myrmicinae | Strumigenys_godeffroyi_VAN332 | Strumigenys godeffroyi | Vanuatu: Espiritu Santo; Mt. Tanakar (4.5 km NW Tatafo) | worker | 15.37 S 166.98 E | 705 |

| | | | | | | | | |
|---|---|---|---|---|---|---|---|---|
| ASU-SIBR00001359 | CR120702-04-06 | Myrmicinae | Strumigenys_godeffroyi_VAN333 | Strumigenys godeffroyi | Vanuatu: Espiritu Santo; Mt. Voutemele (11 km SE Penaoru) | worker | 15.04 S 166.69 E | 825 |
| ASU-SIBR00001360 | CR111111-04-12 | Myrmicinae | Strumigenys_godeffroyi_VAN334 | Strumigenys godeffroyi | Vanuatu: Espiritu Santo; Blue Hole (21 km N Luganville) | worker | 15.31 S 167.17 E | 11 |
| ASU-SIBR00001352 | CR111103-65 | Myrmicinae | Strumigenys_karawajewi_VAN335* | Strumigenys karawajewi | Vanuatu: Efate; 3 km W Epao | worker | 17.62 S 168.47 E | 200 |
| ASU-SIBR00001353 | CR111113-09-11 | Myrmicinae | Strumigenys_karawajewi_VAN336 | Strumigenys karawajewi | Vanuatu: Espiritu Santo; Butmas (19 km NW Luganville) | worker | 15.35 S 167 E | 505 |
| ASU-SIBR00001354 | CR111101-07-08 | Myrmicinae | Strumigenys_membranifera_VAN337* | Strumigenys membranifera | Vanuatu: Efate; 13 km W Port Vila | worker | 17.72 S 168.19 E | 80 |
| ASU-SIBR00001375 | CR111103-08-02 | Myrmicinae | Strumigenys_rogeri_VAN338* | Strumigenys rogeri | Vanuatu: Efate; 3 km W Epao | worker | 17.62 S 168.47 E | 200 |
| ASU-SIBR00001376 | CR111101-02-02 | Myrmicinae | Strumigenys_rogeri_VAN339 | Strumigenys rogeri | Vanuatu: Efate; 13 km W Port Vila | worker | 17.72 S 168.19 E | 80 |
| ASU-SIBR00001377 | CR111108-01-10 | Myrmicinae | Strumigenys_rogeri_VAN340 | Strumigenys rogeri | Vanuatu: Espiritu Santo; Loru (8 km SE Hog Harbour) | worker | 15.2 S 167.15 E | 129 |
| ASU-SIBR00001378 | CR120613-02-03 | Myrmicinae | Strumigenys_rogeri_VAN341 | Strumigenys rogeri | Vanuatu: Espiritu Santo; Oyster Isl. (16 km NNE Luganville) | worker | 15.38 S 167.19 E | 1 |
| ASU-SIBR00001379 | CR111113-08-02 | Myrmicinae | Strumigenys_rogeri_VAN342 | Strumigenys rogeri | Vanuatu: Espiritu Santo; Butmas (19 km NW Luganville) | worker | 15.35 S 167 E | 505 |
| ASU-SIBR00001743 | BYU180503-01 | Myrmicinae | Strumigenys_rogeri_VAN343 | Strumigenys rogeri | Vanuatu: Tanna; 0.5 km SE Ipai | queen | 19.51 S 169.26 E | 121 |
| ASU-SIBR00001347 | CR111103-06-16 | Myrmicinae | Strumigenys_spVAN01_VAN344 | Strumigenys spVAN01 | Vanuatu: Efate; 3 km W Epao | worker | 17.62 S 168.47 E | 200 |
| ASU-SIBR00001348 | CR120624-22-03 | Myrmicinae | Strumigenys_spVAN01_VAN345 | Strumigenys spVAN01 | Vanuatu: Espiritu Santo; Mt. Saratsi (9 km E Penaoru) | worker | 14.98 S 166.66 E | 950 |
| ASU-SIBR00001349 | CR111116-10-03 | Myrmicinae | Strumigenys_spVAN01_VAN346* | Strumigenys spVAN01 | Vanuatu: Espiritu Santo; Mt. Tanakar (4.5 km NW Tatafo) | worker | 15.37 S 166.98 E | 705 |
| ASU-SIBR00001350 | CR120702-10-02 | Myrmicinae | Strumigenys_spVAN01_VAN347 | Strumigenys spVAN01 | Vanuatu: Espiritu Santo; Mt. Voutemele (11 km SE Penaoru) | worker | 15.04 S 166.69 E | 825 |
| ASU-SIBR00001351 | CR120619-09-04 | Myrmicinae | Strumigenys_spVAN01_VAN348 | Strumigenys spVAN01 | Vanuatu: Espiritu Santo; Mt. Wutman (6 km E Penaoru) | worker | 14.97 S 166.66 E | 968 |
| ASU-SIBR00001384 | CR120624-10-01 | Myrmicinae | Strumigenys_spVAN10_VAN349* | Strumigenys spVAN10 | Vanuatu: Espiritu Santo; Mt. Saratsi (9 km E Penaoru) | worker | 14.98 S 166.68 E | 1311 |
| ASU-SIBR00001385 | CR111114-09-09 | Myrmicinae | Strumigenys_spVAN10_VAN350 | Strumigenys spVAN10 | Vanuatu: Espiritu Santo; Mt. Tanakar (4.5 km NW Tatafo) | worker | 15.37 S 166.98 E | 705 |
| ASU-SIBR00001332 | CR120624-03-02 | Myrmicinae | Strumigenys_spVAN12_VAN351 | Strumigenys spVAN12 | Vanuatu: Espiritu Santo; Mt. Saratsi (9 km E Penaoru) | worker | 14.98 S 166.68 E | 1311 |
| ASU-SIBR00001333 | CR120702-29-03 | Myrmicinae | Strumigenys_spVAN12_VAN352* | Strumigenys spVAN12 | Vanuatu: Espiritu Santo; Mt. Voutemele (11 km SE Penaoru) | worker | 15.04 S 166.68 E | 879 |
| ASU-SIBR00001346 | CR120624-30-04 | Myrmicinae | Strumigenys_spVAN12_VAN363 | Strumigenys spVAN12 | Vanuatu: Espiritu Santo; Mt. Saratsi (9 km E Penaoru) | worker | 14.98 S 166.66 E | 950 |
| ASU-SIBR00001334 | CR120624-29-02 | Myrmicinae | Strumigenys_spVAN13_VAN353 | Strumigenys spVAN13 | Vanuatu: Espiritu Santo; Mt. Saratsi (9 km E Penaoru) | worker | 14.98 S 166.66 E | 950 |
| ASU-SIBR00001337 | CR111116-02-02 | Myrmicinae | Strumigenys_spVAN13_VAN354* | Strumigenys spVAN13 | Vanuatu: Espiritu Santo; Mt. Tanakar (4.5 km NW Tatafo) | worker | 15.37 S 166.98 E | 705 |
| ASU-SIBR00001338 | CR120702-17-02 | Myrmicinae | Strumigenys_spVAN13_VAN355 | Strumigenys spVAN13 | Vanuatu: Espiritu Santo; Mt. Voutemele (11 km SE Penaoru) | worker | 15.04 S 166.69 E | 825 |
| ASU-SIBR00001339 | CR111113-07-12 | Myrmicinae | Strumigenys_spVAN13_VAN356 | Strumigenys spVAN13 | Vanuatu: Espiritu Santo; Butmas (19 km NW Luganville) | worker | 15.35 S 167 E | 505 |
| ASU-SIBR00001340 | CR120620-29-06 | Myrmicinae | Strumigenys_spVAN13_VAN357 | Strumigenys spVAN13 | Vanuatu: Espiritu Santo; Mt. Wutman (6 km E Penaoru) | worker | 14.97 S 166.66 E | 1007 |
| ASU-SIBR00001336 | CR120624-23-01 | Myrmicinae | Strumigenys_spVAN13_VAN488 | Strumigenys spVAN13 | Vanuatu: Espiritu Santo; Mt. Saratsi (9 km E Penaoru) | worker | 14.98 S 166.66 E | 950 |
| ASU-SIBR00001341 | CR111114-08-07 | Myrmicinae | Strumigenys_spVAN14_VAN358* | Strumigenys spVAN14 | Vanuatu: Espiritu Santo; Mt. Tanakar (4.5 km NW Tatafo) | worker | 15.37 S 166.98 E | 705 |

| | | | | | | | | |
|---|---|---|---|---|---|---|---|---|
| ASU-SIBR00001342 | CR120702-16-13 | Myrmicinae | Strumigenys_spVAN14_VAN359 | Strumigenys spVAN14 | Vanuatu: Espiritu Santo; Mt. Voutemele (11 km SE Penaoru) | worker | 15.04 S 166.69 E | 825 |
| ASU-SIBR00001344 | CR111114-01-14 | Myrmicinae | Strumigenys_spVAN15_VAN360 | Strumigenys spVAN15 | Vanuatu: Espiritu Santo; Mt. Tanakar (4.5 km NW Tatafo) | worker | 15.37 S 166.98 E | 705 |
| ASU-SIBR00001343 | CR111116-14-04 | Myrmicinae | Strumigenys_spVAN15_VAN361* | Strumigenys spVAN15 | Vanuatu: Espiritu Santo; Mt. Tanakar (4.5 km NW Tatafo) | worker | 15.37 S 166.98 E | 705 |
| ASU-SIBR00001345 | CR111114-03-10 | Myrmicinae | Strumigenys_spVAN16_VAN362* | Strumigenys spVAN16 | Vanuatu: Espiritu Santo; Mt. Tanakar (4.5 km NW Tatafo) | worker | 15.37 S 166.98 E | 705 |
| ASU-SIBR00001362 | CR111104-39 | Myrmicinae | Strumigenys_szalayi_VAN364 | Strumigenys szalayi | Vanuatu: Efate; 3.5 km NWW Epao | worker | 17.61 S 168.47 E | 241 |
| ASU-SIBR00001361 | CR111103-08-12 | Myrmicinae | Strumigenys_szalayi_VAN365 | Strumigenys szalayi | Vanuatu: Efate; 3 km W Epao | worker | 17.62 S 168.47 E | 200 |
| ASU-SIBR00001363 | CR120624-36-13 | Myrmicinae | Strumigenys_szalayi_VAN366 | Strumigenys szalayi | Vanuatu: Espiritu Santo; Mt. Saratsi (9 km E Penaoru) | worker | 14.99 S 166.66 E | 671 |
| ASU-SIBR00001364 | CR111116-20-08 | Myrmicinae | Strumigenys_szalayi_VAN367 | Strumigenys szalayi | Vanuatu: Espiritu Santo; Mt. Tanakar (4.5 km NW Tatafo) | worker | 15.37 S 166.98 E | 705 |
| ASU-SIBR00001365 | CR120702-14-04 | Myrmicinae | Strumigenys_szalayi_VAN368 | Strumigenys szalayi | Vanuatu: Espiritu Santo; Mt. Voutemele (11 km SE Penaoru) | worker | 15.04 S 166.69 E | 825 |
| ASU-SIBR00001366 | CR111111-02-02 | Myrmicinae | Strumigenys_szalayi_VAN369* | Strumigenys szalayi | Vanuatu: Espiritu Santo; Blue Hole (21 km N Luganville) | worker | 15.31 S 167.17 E | 11 |
| ASU-SIBR00001367 | CR120630-20 | Myrmicinae | Strumigenys_szalayi_VAN370 | Strumigenys szalayi | Vanuatu: Espiritu Santo; Cons. Site (5 km NE Penaoru) | worker | 14.95 S 166.63 E | 380 |
| ASU-SIBR00001368 | CR120619-10-02 | Myrmicinae | Strumigenys_szalayi_VAN371 | Strumigenys szalayi | Vanuatu: Espiritu Santo; Mt. Wutman (6 km E Penaoru) | worker | 14.97 S 166.66 E | 968 |
| ASU-SIBR00001388 | CR111104-03-08 | Myrmicinae | Syllophopsis_australica_VAN372* | Syllophopsis australica | Vanuatu: Efate; 3.5 km NWW Epao | worker | 17.61 S 168.47 E | 241 |
| ASU-SIBR00001389 | CR111101-07-03 | Myrmicinae | Syllophopsis_australica_VAN373 | Syllophopsis australica | Vanuatu: Efate; 13 km W Port Vila | worker | 17.72 S 168.19 E | 80 |
| ASU-SIBR00001390 | CR111111-12 | Myrmicinae | Syllophopsis_australica_VAN374 | Syllophopsis australica | Vanuatu: Espiritu Santo; Blue Hole (21 km N Luganville) | worker | 15.31 S 167.17 E | 11 |
| ASU-SIBR00001394 | CR111114-07-11 | Myrmicinae | Syllophopsis_australica_VAN375 | Syllophopsis australica | Vanuatu: Espiritu Santo; Mt. Tanakar (4.5 km NW Tatafo) | worker | 15.37 S 166.98 E | 705 |
| ASU-SIBR00001391 | CR120624-37-11 | Myrmicinae | Syllophopsis_australica_VAN376 | Syllophopsis australica | Vanuatu: Espiritu Santo; Mt. Saratsi (9 km E Penaoru) | worker | 14.99 S 166.66 E | 671 |
| ASU-SIBR00001392 | CR120702-27-03 | Myrmicinae | Syllophopsis_australica_VAN377 | Syllophopsis australica | Vanuatu: Espiritu Santo; Mt. Voutemele (11 km SE Penaoru) | worker | 15.04 S 166.68 E | 879 |
| ASU-SIBR00001393 | CR120620-29-04 | Myrmicinae | Syllophopsis_australica_VAN378 | Syllophopsis australica | Vanuatu: Espiritu Santo; Mt. Wutman (6 km E Penaoru) | worker | 14.97 S 166.66 E | 1007 |
| ASU-SIBR00001402 | CR111101-07-05 | Dolichoderinae | Tapinoma_indicum_timidum_VAN387* | Tapinoma indicum timidum | Vanuatu: Efate; 13 km W Port Vila | worker | 17.72 S 168.19 E | 80 |
| ASU-SIBR00001397 | CR111101-25 | Dolichoderinae | Tapinoma_indicum_timidum_VAN491 | Tapinoma indicum timidum | Vanuatu: Efate; 13 km W Port Vila | worker | 17.72 S 168.19 E | 80 |
| ASU-SIBR00001398 | CR111101-05-02 | Dolichoderinae | Tapinoma_melanocephalum_VAN380* | Tapinoma melanocephalum | Vanuatu: Efate; 13 km W Port Vila | worker | 17.72 S 168.19 E | 80 |
| ASU-SIBR00001399 | CR111105-05 | Dolichoderinae | Tapinoma_melanocephalum_VAN381 | Tapinoma melanocephalum | Vanuatu: Efate; Eton Beach (1 km N Eton) | worker | 17.74 S 168.56 E | 9 |
| ASU-SIBR00001744 | BYU180512-06 | Dolichoderinae | Tapinoma_melanocephalum_VAN382 | Tapinoma melanocephalum | Vanuatu: Erromango; 0.7 km SE Unpongkor | worker | 18.82 S 169.03 E | 43 |
| ASU-SIBR00001400 | CR111114-36 | Dolichoderinae | Tapinoma_melanocephalum_VAN383 | Tapinoma melanocephalum | Vanuatu: Espiritu Santo; Mt. Tanakar (4.5 km NW Tatafo) | worker | 15.37 S 166.98 E | 705 |
| ASU-SIBR00001401 | CR120629-03 | Dolichoderinae | Tapinoma_melanocephalum_VAN384 | Tapinoma melanocephalum | Vanuatu: Espiritu Santo; Penaoru River (beach 6 km S Penaoru) | worker | 14.98 S 166.6 E | 1 |
| ASU-SIBR00001745 | BYU190603-03 | Dolichoderinae | Tapinoma_melanocephalum_VAN385 | Tapinoma melanocephalum | Vanuatu: Tanna; 0.6 km W Lowkahmal | worker | 19.45 S 169.31 E | 336 |
| ASU-SIBR00001396 | CR111101-25 | Dolichoderinae | Tapinoma_melanocephalum_VAN490 | Tapinoma melanocephalum | Vanuatu: Efate; 13 km W Port Vila | worker | 17.72 S 168.19 E | 80 |

| | | | | | | | | |
|---|---|---|---|---|---|---|---|---|
| ASU-SIBR00001403 | CR111118-10 | Dolichoderinae | Tapinoma_spVAN01_VAN386* | Tapinoma spVAN01 | Vanuatu: Espiritu Santo; Turtle Isl. (11 km S Luganville) | worker | 15.61 S 167.15 E | 7 |
| ASU-SIBR00001405 | CR111105-03 | Dolichoderinae | Technomyrmex_vitiensis_VAN389* | Technomyrmex vitiensis | Vanuatu: Efate; Eton Beach (1 km N Eton) | worker | 17.74 S 168.56 E | 9 |
| ASU-SIBR00001406 | CR120702-40 | Dolichoderinae | Technomyrmex_vitiensis_VAN390 | Technomyrmex vitiensis | Vanuatu: Espiritu Santo; Mt. Voutemele (11 km SE Penaoru) | worker | 15.04 S 166.68 E | 879 |
| ASU-SIBR00001407 | CR120629-02 | Dolichoderinae | Technomyrmex_vitiensis_VAN391 | Technomyrmex vitiensis | Vanuatu: Espiritu Santo; Penaoru River (beach 6 km S Penaoru) | worker | 14.98 S 166.6 E | 1 |
| ASU-SIBR00001408 | CR120623-05 | Dolichoderinae | Technomyrmex_vitiensis_VAN392 | Technomyrmex vitiensis | Vanuatu: Espiritu Santo; Mt. Saratsi (2 km E Penaoru) | worker | 14.99 S 166.62 E | 468 |
| ASU-SIBR00001409 | CR120620-47 | Dolichoderinae | Technomyrmex_vitiensis_VAN393 | Technomyrmex vitiensis | Vanuatu: Espiritu Santo; Mt. Wutman (6 km E Penaoru) | worker | 14.97 S 166.66 E | 1007 |
| ASU-SIBR00001410 | CR111101-02-10 | Myrmicinae | Tetramorium_bicarinatum_VAN396* | Tetramorium bicarinatum | Vanuatu: Efate; 13 km W Port Vila | worker | 17.72 S 168.19 E | 80 |
| ASU-SIBR00001746 | BYU190505-01 | Myrmicinae | Tetramorium_bicarinatum_VAN400 | Tetramorium bicarinatum | Vanuatu: Malakula; 0.5 km NW Lakatoro | worker | 16.1 S 167.41 E | 30 |
| ASU-SIBR00001747 | BYU190518-01 | Myrmicinae | Tetramorium_insolens_VAN395 | Tetramorium insolens | Vanuatu: Ambrym; 3.8 km NW Maranata | worker | 16.35 S 168.09 E | 13 |
| ASU-SIBR00001425 | CR111103-19 | Myrmicinae | Tetramorium_insolens_VAN397 | Tetramorium insolens | Vanuatu: Efate; 3 km W Epao | worker | 17.62 S 168.47 E | 200 |
| ASU-SIBR00001426 | CR120702-41 | Myrmicinae | Tetramorium_insolens_VAN398* | Tetramorium insolens | Vanuatu: Espiritu Santo; Mt. Voutemele (11 km SE Penaoru) | worker | 15.04 S 166.68 E | 879 |
| ASU-SIBR00001427 | CR120620-45 | Myrmicinae | Tetramorium_insolens_VAN399 | Tetramorium insolens | Vanuatu: Espiritu Santo; Mt. Wutman (6 km E Penaoru) | worker | 14.97 S 166.66 E | 1007 |
| ASU-SIBR00001779 | Wetterer_#308 | Myrmicinae | Tetramorium_insolens_VAN402 | Tetramorium insolens | Vanuatu: Efate; Eton Blue Hole | worker | 17.75 S 168.56 E | 17 |
| ASU-SIBR00001415 | CR111103-36 | Myrmicinae | Tetramorium_pacificum_VAN404 | Tetramorium pacificum | Vanuatu: Efate; 3 km W Epao | worker | 17.62 S 168.47 E | 200 |
| ASU-SIBR00001416 | CR111105-14 | Myrmicinae | Tetramorium_pacificum_VAN405 | Tetramorium pacificum | Vanuatu: Efate; Eton Beach (1km N Eton) | worker | 17.74 S 168.56 E | 9 |
| ASU-SIBR00001749 | BYU180512-05 | Myrmicinae | Tetramorium_pacificum_VAN406 | Tetramorium pacificum | Vanuatu: Erromango; 0.7 km SE Unpongkor | worker | 18.82 S 169.03 E | 43 |
| ASU-SIBR00001417 | CR120702-36 | Myrmicinae | Tetramorium_pacificum_VAN407* | Tetramorium pacificum | Vanuatu: Espiritu Santo; Mt. Voutemele (11 km SE Penaoru) | worker | 15.04 S 166.68 E | 879 |
| ASU-SIBR00001418 | CR111108-05 | Myrmicinae | Tetramorium_pacificum_VAN408 | Tetramorium pacificum | Vanuatu: Espiritu Santo; Loru (8 km SE Hog Harbour) | worker | 15.2 S 167.15 E | 129 |
| ASU-SIBR00001419 | CR111114-25 | Myrmicinae | Tetramorium_pacificum_VAN409 | Tetramorium pacificum | Vanuatu: Espiritu Santo; Butmas (19 km NW Luganville) | worker | 15.35 S 167 E | 505 |
| ASU-SIBR00001780 | Wetterer_#345 | Myrmicinae | Tetramorium_pacificum_VAN410 | Tetramorium pacificum | Vanuatu: Tanna; S ash plain (locality uncertain) | worker | NA | NA |
| ASU-SIBR00001411 | CR111101-05-03 | Myrmicinae | Tetramorium_simillimum_VAN411* | Tetramorium simillimum | Vanuatu: Efate; 13 km W Port Vila | worker | 17.72 S 168.19 E | 80 |
| ASU-SIBR00001412 | CR111102-02 | Myrmicinae | Tetramorium_simillimum_VAN412 | Tetramorium simillimum | Vanuatu: Efate; 0.9 km SW Ulei | worker | 17.57 S 168.27 E | 83 |
| ASU-SIBR00001750 | BYU180512-03 | Myrmicinae | Tetramorium_simillimum_VAN413 | Tetramorium simillimum | Vanuatu: Erromango; 0.7 km SE Unpongkor | worker | 18.82 S 169.03 E | 43 |
| ASU-SIBR00001413 | 120613-04-02 | Myrmicinae | Tetramorium_simillimum_VAN414 | Tetramorium simillimum | Vanuatu: Espiritu Santo; Oyster Isl. (16 km NNE Luganville) | worker | 15.38 S 167.19 E | 1 |
| ASU-SIBR00001752 | BYU190507-02 | Myrmicinae | Tetramorium_simillimum_VAN415 | Tetramorium simillimum | Vanuatu: Malakula; 4.3 km SE Litslits | worker | 16.14 S 167.47 E | 21 |
| ASU-SIBR00001778 | Wetterer_#339 | Myrmicinae | Tetramorium_simillimum_VAN416 | Tetramorium simillimum | Vanuatu: Tanna; Manuapen | worker | 19.55 S 169.48 E | 63 |
| ASU-SIBR00001429 | CR111101-23 | Myrmicinae | Tetramorium_smithi_VAN422* | Tetramorium smithi | Vanuatu: Efate; Port Vila | worker | 17.73 S 168.31 E | 9 |
| ASU-SIBR00001428 | CR111112-03 | Myrmicinae | Tetramorium_smithi_VAN423 | Tetramorium smithi | Vanuatu: Espiritu Santo; Champagne Beach | worker | 15.14 S 167.12 E | 6 |

| | | | | | | | | |
|---|---|---|---|---|---|---|---|---|
| ASU-SIBR00001420 | CR111116-10-07 | Myrmicinae | Tetramorium_spVAN01_VAN417 | Tetramorium spVAN01 | Vanuatu: Espiritu Santo; Mt. Tanakar (4.5 km NW Tatafo) | worker | 15.37 S 166.98 E | 705 |
| ASU-SIBR00001421 | CR120702-08-01 | Myrmicinae | Tetramorium_spVAN01_VAN418 | Tetramorium spVAN01 | Vanuatu: Espiritu Santo; Mt. Voutemele (11 km SE Penaoru) | worker | 15.04 S 166.69 E | 825 |
| ASU-SIBR00001422 | CR120624-32-05 | Myrmicinae | Tetramorium_spVAN01_VAN419* | Tetramorium spVAN01 | Vanuatu: Espiritu Santo; Mt. Saratsi (9 km E Penaoru) | worker | 14.99 S 166.66 E | 671 |
| ASU-SIBR00001423 | CR120620-18-04 | Myrmicinae | Tetramorium_spVAN01_VAN420 | Tetramorium spVAN01 | Vanuatu: Espiritu Santo; Mt. Wutman (6 km E Penaoru) | worker | 14.97 S 166.66 E | 1007 |
| ASU-SIBR00001424 | CR120613-04-05 | Myrmicinae | Tetramorium_spVAN01_VAN421 | Tetramorium spVAN01 | Vanuatu: Espiritu Santo; Oyster Isl. (16 km NNE Luganville) | worker | 15.38 S 167.19 E | 1 |
| ASU-SIBR00001781 | Wetterer_#336 | Myrmicinae | Tetramorium_tonganum_VAN424 | Tetramorium tonganum | Vanuatu: Efate; Tagabe (Port Vila) | worker | 17.71 S 168.32 E | 27 |
| ASU-SIBR00001414 | CR111103-02-04 | Myrmicinae | Tetramorium_tonganum_VAN425* | Tetramorium tonganum | Vanuatu: Efate; 3 km W Epao | worker | 17.62 S 168.47 E | 200 |
| ASU-SIBR00001782 | Wetterer_#351 | Myrmicinae | Tetramorium_tonganum_VAN426 | Tetramorium tonganum | Vanuatu: Tanna; Manuapen | worker | 19.55 S 169.48 E | 63 |
| ASU-SIBR00001748 | BYU180512-06 | Myrmicinae | Tetramorium_tonganum_VAN427 | Tetramorium tonganum | Vanuatu: Erromango; 0.7 km SE Unpongkor | worker | 18.82 S 169.03 E | 43 |
| ASU-SIBR00001430 | CR111103-13 | Dolichoderinae | Turneria_dahlii_VAN428 | Turneria dahlii-pacifica | Vanuatu: Efate; 3 km W Epao | worker | 17.62 S 168.47 E | 200 |
| ASU-SIBR00001431 | CR111101-28 | Dolichoderinae | Turneria_dahlii_VAN429* | Turneria dahlii-pacifica | Vanuatu: Efate; 13 km W Port Vila | worker | 17.72 S 168.19 E | 80 |
| ASU-SIBR00001432 | CR111114-27 | Dolichoderinae | Turneria_dahlii_VAN431 | Turneria dahlii-pacifica | Vanuatu: Espiritu Santo; Butmas (19 km NW Luganville) | worker | 15.35 S 167 E | 505 |
| ASU-SIBR00001433 | CR111118-11 | Dolichoderinae | Turneria_dahlii_VAN432 | Turneria dahlii-pacifica | Vanuatu: Espiritu Santo; Turtle Isl. (11 kmS Luganville) | worker | 15.61 S 167.15 E | 7 |
| ASU-SIBR00001434 | CR120630-14 | Dolichoderinae | Turneria_dahlii_VAN433 | Turneria dahlii-pacifica | Vanuatu: Espiritu Santo; Cons. Site (5 km NE Penaoru) | worker | 14.95 S 166.63 E | 380 |
| ASU-SIBR00001436 | CR111118-12 | Dolichoderinae | Turneria_pacifica_VAN436 | Turneria dahlii-pacifica | Vanuatu: Espiritu Santo; Turtle Isl. (11 kmS Luganville) | worker | 15.61 S 167.15 E | 7 |
| ASU-SIBR00001437 | CR111111-08 | Dolichoderinae | Turneria_pacifica_VAN437 | Turneria dahlii-pacifica | Vanuatu: Espiritu Santo; Blue Hole (21 km N Luganville) | worker | 15.31 S 167.17 E | 11 |
| ASU-SIBR00001312 | CR111104-07-04 | Myrmicinae | Vollenhovia_denticulata_VAN438* | Vollenhovia denticulata | Vanuatu: Efate; 3.5 km NWW Epao | worker | 17.61 S 168.47 E | 241 |
| ASU-SIBR00001313 | CR111103-08-08 | Myrmicinae | Vollenhovia_denticulata_VAN439 | Vollenhovia denticulata | Vanuatu: Efate; 3 km W Epao | worker | 17.62 S 168.47 E | 200 |
| ASU-SIBR00001315 | CR120624-27-05 | Myrmicinae | Vollenhovia_denticulata_VAN440 | Vollenhovia denticulata | Vanuatu: Espiritu Santo; Mt. Saratsi (9 km E Penaoru) | worker | 14.98 S 166.66 E | 950 |
| ASU-SIBR00001314 | CR120702-12-07 | Myrmicinae | Vollenhovia_denticulata_VAN441 | Vollenhovia denticulata | Vanuatu: Espiritu Santo; Mt. Voutemele (11 km SE Penaoru) | worker | 15.04 S 166.69 E | 825 |
| ASU-SIBR00001787 | Malkin_19580906 | Myrmicinae | Vollenhovia_oblonga_VAN443 | Vollenhovia oblonga | Vanuatu: Ambae; Duin Dui | worker | 15.37 S 167.75 E | 101 |
| ASU-SIBR00001788 | Malkin_19580808 | Myrmicinae | Vollenhovia_oblonga_VAN444 | Vollenhovia oblonga | Vanuatu: Ambae; Bankaharijitoa | worker | 15.37 S 167.81 E | NA |
| ASU-SIBR00001786 | Wetterer_#309 | Myrmicinae | Vollenhovia_oblonga_VAN445 | Vollenhovia oblonga | Vanuatu: Efate; Eton Blue Hole | worker | 17.75 S 168.56 E | 17 |
| ASU-SIBR00001316 | CR111103-20 | Myrmicinae | Vollenhovia_oblonga_VAN446 | Vollenhovia oblonga | Vanuatu: Efate; 3 km W Epao | worker | 17.62 S 168.47 E | 200 |
| ASU-SIBR00001317 | CR111110-09-06 | Myrmicinae | Vollenhovia_oblonga_VAN447* | Vollenhovia oblonga | Vanuatu: Espiritu Santo; Loru (8 km SE Hog Harbour) | worker | 15.2 S 167.15 E | 129 |
| ASU-SIBR00001318 | CR120613-05-02 | Myrmicinae | Vollenhovia_oblonga_VAN448 | Vollenhovia oblonga | Vanuatu: Espiritu Santo; Oyster Isl. (16 km NNE Luganville) | worker | 15.38 S 167.19 E | 1 |
| ASU-SIBR00001319 | CR120625-46 | Myrmicinae | Vollenhovia_oblonga_VAN449 | Vollenhovia oblonga | Vanuatu: Espiritu Santo; Mt. Saratsi (9 km E Penaoru) | worker | 14.98 S 166.66 E | 950 |
| ASU-SIBR00001320 | CR120620-42 | Myrmicinae | Vollenhovia_oblonga_VAN450 | Vollenhovia oblonga | Vanuatu: Espiritu Santo; Mt. Wutman (6 km E Penaoru) | worker | 14.97 S 166.66 E | 1007 |

| | | | | | | | | |
|---|---|---|---|---|---|---|---|---|
| ASU-SIBR00001321 | CR111116-45 | Myrmicinae | Vollenhovia_oblonga_VAN451 | Vollenhovia oblonga | Vanuatu: Espiritu Santo; Mt. Tanakar (4.5 km NW Tatafo) | worker | 15.37 S 166.98 E | 705 |
| ASU-SIBR00001322 | CR120702-27-10 | Myrmicinae | Vollenhovia_oblonga_VAN452 | Vollenhovia oblonga | Vanuatu: Espiritu Santo; Mt. Voutemele (11 km SE Penaoru) | worker | 15.04 S 166.68 E | 879 |
| ASU-SIBR00001790 | Malkin_19580914 | Myrmicinae | Vollenhovia_oblonga_VAN453 | Vollenhovia oblonga | Vanuatu: Maewo; Nasava (above Nasava) | worker | 15.15 S 168.12 E | NA |
| ASU-SIBR00001789 | Malkin_19580915 | Myrmicinae | Vollenhovia_oblonga_VAN454 | Vollenhovia oblonga | Vanuatu: Malakula; Amok (Amokh) | worker | 16.06 S 167.23 E | 520 |
| ASU-SIBR00001753 | BYU190507-01 | Myrmicinae | Vollenhovia_oblonga_VAN455 | Vollenhovia oblonga | Vanuatu: Malakula; 4.3 km SE Litslits | queen | 16.14 S 167.47 E | 21 |
| ASU-SIBR00001791 | Malkin_19580808 | Myrmicinae | Vollenhovia_oblonga_VAN456 | Vollenhovia oblonga | Vanuatu: Vanua Lava; Sola | worker | 13.88 S 167.55 E | 20 |
| ASU-SIBR00001301 | CR111103-06-03 | Myrmicinae | Vollenhovia_spVAN01_VAN457 | Vollenhovia spVAN01 | Vanuatu: Efate; 3 km W Epao | worker | 17.62 S 168.47 E | 200 |
| ASU-SIBR00001302 | CR111104-03-03 | Myrmicinae | Vollenhovia_spVAN01_VAN458 | Vollenhovia spVAN01 | Vanuatu: Efate; 3.5 km NWW Epao | worker | 17.61 S 168.47 E | 241 |
| ASU-SIBR00001303 | CR111110-01-07 | Myrmicinae | Vollenhovia_spVAN01_VAN459* | Vollenhovia spVAN01 | Vanuatu: Espiritu Santo; Loru (8 km SE Hog Harbour) | worker | 15.2 S 167.15 E | 129 |
| ASU-SIBR00001306 | CR120613-05-03 | Myrmicinae | Vollenhovia_spVAN01_VAN460 | Vollenhovia spVAN01 | Vanuatu: Espiritu Santo; Oyster Isl. (16 km NNE Luganville) | worker | 15.38 S 167.19 E | 1 |
| ASU-SIBR00001307 | CR120624-25-04 | Myrmicinae | Vollenhovia_spVAN01_VAN461 | Vollenhovia spVAN01 | Vanuatu: Espiritu Santo; Mt. Saratsi (9 km E Penaoru) | worker | 14.98 S 166.66 E | 950 |
| ASU-SIBR00001308 | CR120619-09-07 | Myrmicinae | Vollenhovia_spVAN01_VAN462 | Vollenhovia spVAN01 | Vanuatu: Espiritu Santo; Mt. Wutman (6 km E Penaoru) | worker | 14.97 S 166.66 E | 968 |
| ASU-SIBR00001309 | CR120620-48 | Myrmicinae | Vollenhovia_spVAN01_VAN463 | Vollenhovia spVAN01 | Vanuatu: Espiritu Santo; Mt. Wutman (6 km E Penaoru) | worker | 14.97 S 166.66 E | 1007 |
| ASU-SIBR00001310 | CR111116-19-07 | Myrmicinae | Vollenhovia_spVAN01_VAN464 | Vollenhovia spVAN01 | Vanuatu: Espiritu Santo; Mt. Tanakar (4.5 km NW Tatafo) | worker | 15.37 S 166.98 E | 705 |
| ASU-SIBR00001304 | CR111111-04-13 | Myrmicinae | Vollenhovia_spVAN01_VAN465 | Vollenhovia spVAN01 | Vanuatu: Espiritu Santo; Blue Hole (21 km N Luganville) | queen | 15.31 S 167.17 E | 11 |
| ASU-SIBR00001305 | CR111111-02-11 | Myrmicinae | Vollenhovia_spVAN01_VAN466 | Vollenhovia spVAN01 | Vanuatu: Espiritu Santo; Blue Hole (21 km N Luganville) | worker | 15.31 S 167.17 E | 11 |
| ASU-SIBR00001311 | CR120702-11-02 | Myrmicinae | Vollenhovia_spVAN01_VAN467 | Vollenhovia spVAN01 | Vanuatu: Espiritu Santo; Mt. Voutemele (11 km SE Penaoru) | worker | 15.04 S 166.69 E | 825 |
| ASU-SIBR00001323 | CR111110-02-09 | Myrmicinae | Vollenhovia_spVAN04_VAN468* | Vollenhovia spVAN04 | Vanuatu: Espiritu Santo; Loru (8 km SE Hog Harbour) | worker | 15.2 S 167.15 E | 129 |
| ASU-SIBR00001324 | CR120624-40-02 | Myrmicinae | Vollenhovia_spVAN04_VAN469 | Vollenhovia spVAN04 | Vanuatu: Espiritu Santo; Mt. Saratsi (9 km E Penaoru) | worker | 14.99 S 166.66 E | 671 |
| ASU-SIBR00001326 | CR111116-11-10 | Myrmicinae | Vollenhovia_spVAN04_VAN471 | Vollenhovia spVAN04 | Vanuatu: Espiritu Santo; Mt. Tanakar (4.5 km NW Tatafo) | worker | 15.37 S 166.98 E | 705 |
| ASU-SIBR00001327 | CR120702-23-04 | Myrmicinae | Vollenhovia_spVAN04_VAN472 | Vollenhovia spVAN04 | Vanuatu: Espiritu Santo; Mt. Voutemele (11 km SE Penaoru) | worker | 15.04 S 166.68 E | 879 |
| ASU-SIBR00001328 | CR120624-28-02 | Myrmicinae | Vollenhovia_spVAN05_VAN473 | Vollenhovia spVAN05 | Vanuatu: Espiritu Santo; Mt. Saratsi (9 km E Penaoru) | worker | 14.98 S 166.66 E | 950 |
| ASU-SIBR00001329 | CR120620-14-01 | Myrmicinae | Vollenhovia_spVAN05_VAN474 | Vollenhovia spVAN05 | Vanuatu: Espiritu Santo; Mt. Wutman (6 km E Penaoru) | worker | 14.97 S 166.66 E | 1007 |
| ASU-SIBR00001330 | CR120702-24-08 | Myrmicinae | Vollenhovia_spVAN05_VAN475* | Vollenhovia spVAN05 | Vanuatu: Espiritu Santo; Mt. Voutemele (11 km SE Penaoru) | worker | 15.04 S 166.68 E | 879 |
| ASU-SIBR00001325 | CR120619-07-06 | Myrmicinae | Vollenhovia_spVAN06_VAN470* | Vollenhovia spVAN06 | Vanuatu: Espiritu Santo; Mt. Wutman (6 km E Penaoru) | worker | 14.97 S 166.66 E | 968 |

**Table S2:** Vanuatu ant species list with status and island distribution as of this study. Species presence is indicated by X. Species marked with an asterisk (*) were available for DNA extraction and were included in the UCE phylogenies.

| Taxon final | Status | Ambae | Ambrym | Aneityum | Efate | Erromango | Espiritu Santo | Gaua | Maewo | Malakula | Mota Lava | Pentecost | Tanna | Vanua Lava |
|---|---|---|---|---|---|---|---|---|---|---|---|---|---|---|
| Adelomyrmex hirsutus* | native | | | | | | X | | | | | | | |
| Adelomyrmex spVAN01* | endemic | | | | X | | X | | | | | | | |
| Amblyopone australis* | native | | | | | | X | | | | | | X | |
| Anochetus graeffei* | native | | | | X | | X | | | X | | | | |
| Anochetus spVAN01* | endemic | | | | | | X | | | | | | | |
| Anoplolepis gracilipes* | introduced | | X | | X | X | X | X | X | | X | X | X | X |
| Brachymyrmex cordemoyi | introduced | | | | | | | | | | | | X | |
| Brachymyrmex obscurior* | introduced | | | | X | | X | | | | | | | |
| Camponotus chloroticus* | native | | | | X | | X | | | | | X | X | |
| Camponotus micronesicus* | native | | X | | X | | X | | | X | | | | |
| Camponotus spVAN01* | endemic | | | | | | X | | | | | | | |
| Cardiocondyla emeryi* | introduced | | | | X | X | X | | | | | | | |
| Cardiocondyla nuda | introduced | | | X | | | | | | | | | | |
| Cardiocondyla obscurior* | introduced | | | | X | | X | | | | | | | |
| Carebara atoma* | native | | | | X | | X | | | | | | | |
| Carebara cf. atoma* | native | | | | X | | X | | | | | | | |
| Carebara crassiuscula* | native | | | | X | | X | | | | | | | |
| Colobopsis conithorax* | native | | | | X | | X | | | X | | X | X | |
| Crematogaster abrupta* | native | | | | X | | | | | | | | | |
| Crematogaster bicolor* | introduced | | | | | | X | | | | | X | | |
| Cryptopone fusciceps* | native | | | | | | X | | | | | | | |
| Cryptopone spVAN01* | endemic | | | | | | X | | | | | | | |
| Discothyrea spVAN01* | endemic | | | | | | X | | | | | | | |
| Discothyrea spVAN02* | endemic | | | | | | X | | | | | | | |
| Ectomomyrmex spVAN01* | endemic | | | | | | X | | | | | | | |
| Eurhopalothrix procera* | native | | | | | | X | | | | | | | |
| Fulakora spVAN01* | endemic | | | | | | X | | | | | | | |
| Holcoponera spVAN01 | endemic | | | | | | X | | | | | | | |
| Hypoponera cf. confinis* | native | | | | X | | | | | | | | | |
| Hypoponera confinis* | native | | | | X | | X | | | X | | | | |
| Hypoponera eutrepta* | native | | | | | | X | | | | | | | |
| Hypoponera pruinosa* | native | | | | X | | X | | | X | | | | X |
| Hypoponera punctatissima* | introduced | | | | | X | X | | | | | | | |
| Hypoponera ragusai | introduced | | | | | | | | | | | | X | |
| Hypoponera vitiensis* | native | | | | | | X | | | | | | | |
| Iridomyrmex anceps | native | | | | X | | | | | | | | | |
| Leptogenys foreli* | native | | | | X | | X | | | | | | | |
| Leptogenys hebrideana* | native | | | | | | X | | | | | | | |
| Leptogenys spVAN01* | endemic | | | | | | X | | | | | | | |
| Lordomyrma spVAN01* | endemic | | | | | | X | | | | | | | |
| Metapone nivanuatu | endemic | | | | | | | | | X | | | | |
| Monomorium floricola* | introduced | | | | X | X | X | | | X | | | | |
| Monomorium pharaonis | introduced | | | | | | | | | X | | | | |
| Myrmecina spVAN01* | endemic | | | | | | X | | | | | | | |
| Myrmecina spVAN02* | endemic | | | | X | | | | | | | | | |
| Myrmecina spVAN03* | endemic | | | | | | X | | | | | | | |
| Nylanderia bourbonica* | introduced | | | | X | | X | | | | | | | |
| Nylanderia obscura | native | | | | | | X | | | | | | | |
| Nylanderia spVAN01* | endemic | | | | | | X | | | | | | | |
| Nylanderia stigmatica | native | | | | | | X | | | | | | | |
| Nylanderia vaga-glabrior* | introduced | | | X | X | X | X | | | X | | | X | |
| Ochetellus glaber | introduced | | | | X | | X | | | | | | | |
| Odontomachus malignus* | native | | | | | | X | | | | | | | |
| Odontomachus simillimus* | native | | | | X | X | X | X | X | X | X | | X | |
| Ooceraea spVAN01* | endemic | | | | | | X | | | | | | | |
| Paraparatrechina minutula* | native | | | | X | | X | | X | | | | | |
| Paraparatrechina minutula buxtoni* | endemic | | | | | | X | | | | | | | |

| | | | | | | | | | | | | | | |
|---|---|---|---|---|---|---|---|---|---|---|---|---|---|---|
| Paraparatrechina spVAN01* | endemic | | | | | | X | | | | | | | |
| Parasyscia spVAN01* | endemic | | | | | | X | | | | | | | |
| Parasyscia spVAN02* | endemic | | | | | | X | | | | | | | |
| Parasyscia spVAN03* | endemic | | | | | | X | | | | | | | |
| Paratrechina longicornis* | introduced | | | | X | X | X | X | X | | X | | | X |
| Parvaponera darwinii* | native | | | | X | | X | | | | | | | |
| Pheidole cf. flavens | introduced | | | | | | X | | | | | | | |
| Pheidole epaoensis* | endemic | | | | X | | | | | | | | | |
| Pheidole fervens* | native | | | | | | X | | | | | | | |
| Pheidole megacephala* | introduced | | X | | X | | X | | | | X | | X | |
| Pheidole nindi* | native | | | | X | | X | | | | | | | |
| Pheidole nivanuatu* | endemic | | | | | | X | | | | | | | |
| Pheidole oceanica* | native | X | | | X | X | X | | X | X | | X | X | X |
| Pheidole spVAN01* | endemic | | | | | | X | | | | | | | |
| Pheidole spVAN03* | endemic | | | | | | X | | | | | | | |
| Pheidole spVAN06* | endemic | | | | | | X | | | | | | | |
| Pheidole tanakarensis* | endemic | | | | | | X | | X | | | | | |
| Pheidole umbonata* | native | | X | | X | X | X | | X | | X | | | X |
| Philidris cordata | native | | | | | | X | | | | | | | |
| Plagiolepis alluaudi* | introduced | | | | X | | | | | | | | X | |
| Polyrhachis arcuata* | native | | | | | X | | | | | | | | |
| Polyrhachis aurea fiorii* | endemic | | X | | X | | X | | | | | X | X | |
| Polyrhachis opalescens | endemic | Island distribution unknown | | | | | | | | | | | | |
| Polyrhachis sericata | native | Island distribution unknown | | | | | | | | | | | | |
| Ponera clavicornis* | native | | | | X | | X | | | X | | | | |
| Ponera incerta* | native | | | | X | | X | | | | | | | |
| Ponera spVAN05* | endemic | | | | | | X | | | | | | | |
| Ponera spVAN06* | endemic | | | | X | | | | | | | | | |
| Ponera tenuis* | native | | | | X | | X | | | | | | | |
| Prionopelta kraepelini* | introduced | | | | X | | | | | | | | | |
| Pristomyrmex acerosus | endemic | | | | | | | | | X | | | | |
| Pristomyrmex spVAN01* | endemic | | | | X | | | | | | | | | |
| Pristomyrmex spVAN02* | endemic | | | | | | X | | | | | | | |
| Proceratium papuanum* | native | | | | | | X | | | | | | | |
| Pseudoponera stigma* | introduced | | | | | | X | | | | | | | |
| Rogeria stigmatica* | native | | | | X | | X | | | | | | | |
| Rostromyrmex pasohensis* | native | | | | X | | | | | | | | | |
| Solenopsis geminata* | introduced | | | | X | | | | | | | | | |
| Solenopsis papuana* | native | | | | | | X | | | | | | | |
| Solenopsis spVAN04* | native | | | | X | | X | | | | | | | |
| Strumigenys emmae* | introduced | | | | X | | X | | | | | | | |
| Strumigenys frivaldszkyi* | native | | | | X | | X | | | | | | | |
| Strumigenys godeffroyi* | introduced | | | | X | X | X | | | | | | | |
| Strumigenys karawajewi* | native | | | | X | | X | | | | | | | |
| Strumigenys membranifera* | introduced | | | | X | | | | | | | | | |
| Strumigenys rogeri* | introduced | | | | X | | X | | | | | | X | |
| Strumigenys spVAN01* | endemic | | | | X | | X | | | | | | | |
| Strumigenys spVAN10* | endemic | | | | | | X | | | | | | | |
| Strumigenys spVAN12* | endemic | | | | | | X | | | | | | | |
| Strumigenys spVAN13* | endemic | | | | | | X | | | | | | | |
| Strumigenys spVAN14* | endemic | | | | | | X | | | | | | | |
| Strumigenys spVAN15* | endemic | | | | | | X | | | | | | | |
| Strumigenys spVAN16* | endemic | | | | | | X | | | | | | | |
| Strumigenys szalayi* | native | | | | X | | X | | X | | | | | |
| Syllophopsis australica* | native | | | | X | | X | | | | | | | |
| Tapinoma indicum timidum* | native | | | | X | | X | | | | | | | |
| Tapinoma melanocephalum* | introduced | | | | X | X | X | | | | | | X | |
| Tapinoma spVAN01* | endemic | | | | | | X | | | | | | | |
| Technomyrmex vitiensis* | introduced | | | X | X | X | X | | | X | | | | |
| Tetramorium bicarinatum* | introduced | | | | X | X | | | X | X | | | | |
| Tetramorium insolens* | introduced | | X | | X | X | X | | | X | | | | |
| Tetramorium pacificum* | native | X | | X | X | X | X | | | X | | | X | |
| Tetramorium simillimum* | introduced | | | | X | X | X | | | X | | | X | |

| | | | | | | | | | | | | | | |
|---|---|---|---|---|---|---|---|---|---|---|---|---|---|---|
| Tetramorium smithi* | introduced | | | | X | | X | | | | | | | |
| Tetramorium spVAN01* | endemic | | | | | | X | | | | | | | |
| Tetramorium tonganum* | introduced | | | | X | X | | | | X | | | X | |
| Turneria dahlii-pacifica* | native | | X | | X | X | X | | | X | | | | |
| Vollenhovia denticulata* | native | | | | X | | X | | | | | | | X |
| Vollenhovia oblonga* | native | X | | | X | | X | | X | X | | | | |
| Vollenhovia spVAN01* | endemic | | | | X | | X | | | | | | | |
| Vollenhovia spVAN04* | endemic | | | | | | X | | | | | | | |
| Vollenhovia spVAN05* | endemic | | | | | | X | | | | | | | |
| Vollenhovia spVAN06* | endemic | | | | | | X | | | | | | | |
| Wasmannia auropunctata | introduced | | | | X | | X | X | | | X | | | X |

**Table S3:** UCE summary statistics of individual samples. Samples are alphabetized by sample name. Samples marked with an asterisk (*) were included in the species-level and time-calibrated UCE phylogeny. See Table S1 for collection and voucher information.

| subfamily | samples | contigs | total bp | mean length | 95 CI length | min length | max length | median length | contigs >1kb |
|---|---|---|---|---|---|---|---|---|---|
| Myrmicinae | Adelomyrmex-hirsutus-VAN001.unaligned.fasta | 2290 | 2491127 | 1087.828 | 7.830146 | 207 | 3093 | 1102 | 1380 |
| Myrmicinae | Adelomyrmex-hirsutus-VAN002.unaligned.fasta | 2314 | 3320448 | 1434.939 | 9.778603 | 206 | 3614 | 1435.5 | 1908 |
| Myrmicinae | Adelomyrmex-hirsutus-VAN004.unaligned.fasta | 2307 | 3107567 | 1347.016 | 9.740192 | 56 | 3110 | 1378 | 1788 |
| Myrmicinae | Adelomyrmex-hirsutus-VAN479.unaligned.fasta* | 2323 | 3648549 | 1570.619 | 10.09523 | 232 | 3857 | 1574 | 2059 |
| Myrmicinae | Adelomyrmex-hirsutus-VAN480.unaligned.fasta | 2334 | 3575578 | 1531.953 | 10.10091 | 57 | 6975 | 1524 | 2053 |
| Myrmicinae | Adelomyrmex-spVAN01-VAN007.unaligned.fasta | 2284 | 4298086 | 1881.824 | 13.82426 | 210 | 5723 | 1861.5 | 2107 |
| Myrmicinae | Adelomyrmex-spVAN01-VAN481.unaligned.fasta* | 2334 | 3731932 | 1598.943 | 11.14044 | 211 | 4602 | 1605 | 2042 |
| Myrmicinae | Adelomyrmex-spVAN01-VAN482.unaligned.fasta | 2239 | 4910226 | 2193.044 | 16.67571 | 58 | 7022 | 2125 | 2140 |
| Myrmicinae | Adelomyrmex-spVAN01-VAN483.unaligned.fasta | 2295 | 3896813 | 1697.958 | 11.81915 | 210 | 4703 | 1669 | 2068 |
| Myrmicinae | Adelomyrmex-spVAN01-VAN484.unaligned.fasta | 2295 | 3849274 | 1677.244 | 11.57241 | 56 | 4033 | 1660 | 2052 |
| Myrmicinae | Adelomyrmex-spVAN01-VAN485.unaligned.fasta | 2278 | 4053390 | 1779.363 | 12.52403 | 135 | 4669 | 1759.5 | 2085 |
| Amblyoponinae | Amblyopone-australis-VAN013.unaligned.fasta | 2292 | 3306562 | 1442.654 | 10.14308 | 216 | 3925 | 1450.5 | 1904 |
| Amblyoponinae | Amblyopone-australis-VAN014.unaligned.fasta | 2167 | 3148923 | 1453.126 | 11.34195 | 206 | 3874 | 1439 | 1750 |
| Amblyoponinae | Amblyopone-australis-VAN486.unaligned.fasta* | 2235 | 4372864 | 1956.539 | 14.05124 | 210 | 5031 | 1964 | 2075 |
| Amblyoponinae | Amblyopone-australis-VAN487.unaligned.fasta | 2218 | 4266486 | 1923.573 | 13.90193 | 206 | 7701 | 1915 | 2060 |
| Ponerinae | Anochetus-graeffei-VAN016.unaligned.fasta* | 2338 | 3020636 | 1291.974 | 9.284373 | 206 | 7554 | 1324 | 1799 |
| Ponerinae | Anochetus-graeffei-VAN017.unaligned.fasta | 2229 | 1714330 | 769.1027 | 5.251779 | 206 | 1922 | 776 | 358 |
| Ponerinae | Anochetus-graeffei-VAN018.unaligned.fasta | 2356 | 3203679 | 1359.796 | 9.449798 | 212 | 5832 | 1361 | 1893 |
| Ponerinae | Anochetus-graeffei-VAN020.unaligned.fasta | 2340 | 3524037 | 1505.999 | 10.11932 | 130 | 3906 | 1519 | 2015 |
| Ponerinae | Anochetus-graeffei-VAN021.unaligned.fasta | 2378 | 2387934 | 1004.177 | 6.554253 | 64 | 3949 | 1006.5 | 1220 |
| Ponerinae | Anochetus-graeffei-VAN022.unaligned.fasta | 2209 | 1918644 | 868.5577 | 6.297856 | 207 | 2212 | 884 | 750 |
| Ponerinae | Anochetus-spVAN01-VAN019.unaligned.fasta* | 2287 | 1948724 | 852.0875 | 5.829805 | 206 | 3765 | 854 | 656 |
| Formicinae | Anoplolepis-gracilipes-VAN023.unaligned.fasta | 2202 | 3969758 | 1802.797 | 14.73237 | 207 | 5748 | 1729 | 1989 |
| Formicinae | Anoplolepis-gracilipes-VAN024.unaligned.fasta | 2146 | 6001939 | 2796.803 | 28.20021 | 165 | 10095 | 2605 | 2050 |
| Formicinae | Anoplolepis-gracilipes-VAN025.unaligned.fasta | 2261 | 4876245 | 2156.676 | 18.31233 | 219 | 7083 | 2087 | 2108 |

| | | | | | | | | | |
|---|---|---|---|---|---|---|---|---|---|
| Formicinae | Anoplolepis-gracilipes-VAN026.unaligned.fasta | 2310 | 3075765 | 1331.5 | 10.34618 | 111 | 4003 | 1293 | 1764 |
| Formicinae | Anoplolepis-gracilipes-VAN027.unaligned.fasta | 2316 | 3070877 | 1325.94 | 10.27071 | 66 | 3525 | 1322 | 1760 |
| Formicinae | Anoplolepis-gracilipes-VAN028.unaligned.fasta | 2299 | 3709024 | 1613.321 | 12.33381 | 210 | 4772 | 1596 | 1992 |
| Formicinae | Anoplolepis-gracilipes-VAN029.unaligned.fasta | 2306 | 2524154 | 1094.603 | 7.875795 | 200 | 2889 | 1098 | 1397 |
| Formicinae | Anoplolepis-gracilipes-VAN030.unaligned.fasta | 2298 | 3962609 | 1724.373 | 13.22797 | 165 | 5380 | 1687 | 2031 |
| Formicinae | Anoplolepis-gracilipes-VAN031.unaligned.fasta | 2227 | 2983398 | 1339.649 | 9.738865 | 212 | 3414 | 1350 | 1727 |
| Formicinae | Anoplolepis-gracilipes-VAN032.unaligned.fasta* | 2283 | 4521600 | 1980.552 | 15.67791 | 165 | 7693 | 1924 | 2113 |
| Formicinae | Brachymyrmex-obscurior-VAN034.unaligned.fasta | 2237 | 3781412 | 1690.394 | 13.23371 | 208 | 4765 | 1670 | 1950 |
| Formicinae | Brachymyrmex-obscurior-VAN035.unaligned.fasta | 2314 | 4506162 | 1947.347 | 16.05231 | 224 | 8098 | 1860 | 2122 |
| Formicinae | Brachymyrmex-obscurior-VAN036.unaligned.fasta | 2306 | 4274622 | 1853.696 | 15.41212 | 208 | 6522 | 1791 | 2069 |
| Formicinae | Brachymyrmex-obscurior-VAN037.unaligned.fasta* | 2208 | 5825752 | 2638.475 | 23.81941 | 212 | 7962 | 2502.5 | 2117 |
| Formicinae | Brachymyrmex-obscurior-VAN478.unaligned.fasta | 2254 | 3462675 | 1536.236 | 11.88054 | 58 | 5921 | 1464 | 1917 |
| Formicinae | Camponotus-chloroticus-VAN038.unaligned.fasta | 2313 | 3816865 | 1650.179 | 12.39075 | 208 | 4329 | 1638 | 2005 |
| Formicinae | Camponotus-chloroticus-VAN039.unaligned.fasta | 2222 | 3717686 | 1673.126 | 12.32437 | 220 | 5313 | 1674 | 1970 |
| Formicinae | Camponotus-chloroticus-VAN040.unaligned.fasta | 2344 | 2898285 | 1236.47 | 8.981353 | 208 | 3557 | 1230 | 1669 |
| Formicinae | Camponotus-chloroticus-VAN041.unaligned.fasta | 2135 | 4781365 | 2239.515 | 20.63007 | 221 | 7187 | 2101 | 2014 |
| Formicinae | Camponotus-chloroticus-VAN042.unaligned.fasta | 2188 | 5043032 | 2304.859 | 20.33789 | 68 | 6641 | 2213.5 | 2057 |
| Formicinae | Camponotus-chloroticus-VAN043.unaligned.fasta | 2320 | 4013717 | 1730.05 | 13.30032 | 57 | 6402 | 1707 | 2057 |
| Formicinae | Camponotus-chloroticus-VAN044.unaligned.fasta* | 2252 | 4457942 | 1979.548 | 16.03311 | 206 | 5910 | 1920 | 2080 |
| Formicinae | Camponotus-micronesicus-VAN045.unaligned.fasta* | 2183 | 6110718 | 2799.23 | 28.05887 | 234 | 12193 | 2553 | 2108 |
| Formicinae | Camponotus-micronesicus-VAN046.unaligned.fasta | 1761 | 15181066 | 8620.708 | 152.3699 | 452 | 43580 | 6908 | 1742 |
| Formicinae | Camponotus-micronesicus-VAN047.unaligned.fasta | 2352 | 2458667 | 1045.352 | 8.181167 | 61 | 3512 | 995.5 | 1165 |
| Formicinae | Camponotus-micronesicus-VAN048.unaligned.fasta | 2248 | 4526514 | 2013.574 | 15.62584 | 207 | 7237 | 1973.5 | 2094 |
| Formicinae | Camponotus-micronesicus-VAN049.unaligned.fasta | 2310 | 2598219 | 1124.77 | 7.892943 | 206 | 3236 | 1146.5 | 1527 |
| Formicinae | Camponotus-micronesicus-VAN050.unaligned.fasta | 2266 | 3580813 | 1580.235 | 11.54859 | 221 | 5048 | 1566.5 | 1971 |
| Formicinae | Camponotus-micronesicus-VAN051.unaligned.fasta | 2252 | 4329376 | 1922.458 | 14.55467 | 56 | 6330 | 1905 | 2068 |
| Formicinae | Camponotus-spVAN01-VAN052.unaligned.fasta* | 2340 | 3754668 | 1604.559 | 11.67058 | 210 | 5359 | 1575.5 | 2047 |
| Formicinae | Camponotus-spVAN01-VAN053.unaligned.fasta | 2251 | 4365554 | 1939.384 | 15.48065 | 222 | 5329 | 1911 | 2036 |

| | | | | | | | | | |
|---|---|---|---|---|---|---|---|---|---|
| Formicinae | Camponotus-spVAN01-VAN054.unaligned.fasta | 1577 | 13154024 | 8341.169 | 162.0929 | 295 | 60883 | 6522 | 1552 |
| Formicinae | Camponotus-spVAN01-VAN055.unaligned.fasta | 2085 | 7299088 | 3500.762 | 39.75384 | 230 | 14346 | 3157 | 2035 |
| Myrmicinae | Cardiocondyla-emeryi-VAN056.unaligned.fasta* | 2120 | 5133377 | 2421.404 | 20.29052 | 214 | 7302 | 2342.5 | 2027 |
| Myrmicinae | Cardiocondyla-emeryi-VAN057.unaligned.fasta | 2341 | 2765804 | 1181.463 | 8.720879 | 207 | 2924 | 1180 | 1568 |
| Myrmicinae | Cardiocondyla-obscurior-VAN058.unaligned.fasta | 2162 | 5244081 | 2425.569 | 20.59179 | 63 | 11081 | 2309 | 2093 |
| Myrmicinae | Cardiocondyla-obscurior-VAN059.unaligned.fasta* | 2313 | 3942982 | 1704.705 | 13.42753 | 254 | 6009 | 1635 | 2061 |
| Myrmicinae | Carebara-atoma-VAN061.unaligned.fasta | 2183 | 4638506 | 2124.831 | 16.69375 | 223 | 7838 | 2041 | 2086 |
| Myrmicinae | Carebara-atoma-VAN062.unaligned.fasta | 2178 | 5656873 | 2597.279 | 20.80279 | 292 | 10198 | 2474 | 2132 |
| Myrmicinae | Carebara-atoma-VAN063.unaligned.fasta | 2032 | 4874292 | 2398.766 | 19.09796 | 211 | 11276 | 2299 | 1985 |
| Myrmicinae | Carebara-atoma-VAN064.unaligned.fasta* | 2295 | 4473208 | 1949.11 | 13.24046 | 214 | 6524 | 1926 | 2156 |
| Myrmicinae | Carebara-atoma-VAN070.unaligned.fasta | 2293 | 5031291 | 2194.196 | 17.40056 | 283 | 7206 | 2063 | 2215 |
| Myrmicinae | Carebara-atoma-VAN071.unaligned.fasta | 2354 | 3667871 | 1558.144 | 10.27883 | 216 | 7338 | 1541.5 | 2091 |
| Myrmicinae | Carebara-cf-atoma-VAN060.unaligned.fasta | 2169 | 5340619 | 2462.249 | 18.79411 | 219 | 6373 | 2390 | 2092 |
| Myrmicinae | Carebara-cf-atoma-VAN065.unaligned.fasta | 2308 | 3355286 | 1453.763 | 10.65299 | 248 | 4121 | 1408 | 1885 |
| Myrmicinae | Carebara-cf-atoma-VAN066.unaligned.fasta | 2203 | 5630003 | 2555.607 | 19.38055 | 221 | 8374 | 2437 | 2158 |
| Myrmicinae | Carebara-cf-atoma-VAN067.unaligned.fasta | 2284 | 4564626 | 1998.523 | 14.50192 | 208 | 7719 | 1949.5 | 2142 |
| Myrmicinae | Carebara-cf-atoma-VAN068.unaligned.fasta | 2268 | 4381774 | 1931.999 | 12.74918 | 250 | 7938 | 1941.5 | 2117 |
| Myrmicinae | Carebara-cf-atoma-VAN069.unaligned.fasta* | 2289 | 4012166 | 1752.803 | 11.5712 | 223 | 4054 | 1803 | 2077 |
| Myrmicinae | Carebara-crassiuscula-VAN306.unaligned.fasta* | 2229 | 4650036 | 2086.153 | 12.66399 | 228 | 6073 | 2075 | 2160 |
| Myrmicinae | Carebara-crassiuscula-VAN307.unaligned.fasta | 2223 | 4372921 | 1967.126 | 11.58278 | 218 | 4388 | 1947 | 2142 |
| Myrmicinae | Carebara-crassiuscula-VAN308.unaligned.fasta | 2221 | 4915768 | 2213.313 | 14.49526 | 222 | 7180 | 2139 | 2171 |
| Myrmicinae | Carebara-crassiuscula-VAN309.unaligned.fasta | 2271 | 4139307 | 1822.68 | 10.47749 | 212 | 4729 | 1815 | 2164 |
| Myrmicinae | Carebara-crassiuscula-VAN310.unaligned.fasta | 2227 | 4461379 | 2003.313 | 11.84683 | 208 | 4851 | 1983 | 2146 |
| Myrmicinae | Carebara-crassiuscula-VAN311.unaligned.fasta | 2134 | 5381298 | 2521.695 | 19.54597 | 211 | 11018 | 2422 | 2077 |
| Myrmicinae | Carebara-crassiuscula-VAN312.unaligned.fasta | 2201 | 4955476 | 2251.466 | 14.893 | 224 | 9081 | 2236 | 2133 |
| Formicinae | Colobopsis-cf-conithorax-yellowMorph-VAN072.unaligned.fasta | 2313 | 2434696 | 1052.614 | 8.516582 | 206 | 2537 | 1069 | 1294 |
| Formicinae | Colobopsis-cf-conithorax-yellowMorph-VAN073.unaligned.fasta | 2322 | 3795071 | 1634.398 | 12.29013 | 73 | 4569 | 1641.5 | 2005 |
| Formicinae | Colobopsis-cf-conithorax-yellowMorph-VAN074.unaligned.fasta | 2349 | 3608958 | 1536.381 | 11.19502 | 61 | 3931 | 1533 | 1996 |

| | | | | | | | | | |
|---|---|---|---|---|---|---|---|---|---|
| Formicinae | Colobopsis-cf-conithorax-yellowMorph-VAN075.unaligned.fasta | 2271 | 4709102 | 2073.581 | 15.87994 | 210 | 6309 | 2025 | 2131 |
| Formicinae | Colobopsis-cf-conithorax-yellowMorph-VAN076.unaligned.fasta | 2233 | 3454962 | 1547.229 | 11.10262 | 61 | 3711 | 1580 | 1902 |
| Formicinae | Colobopsis-cf-conithorax-yellowMorph-VAN077.unaligned.fasta | 2360 | 3622927 | 1535.139 | 11.68388 | 209 | 4788 | 1480 | 2002 |
| Formicinae | Colobopsis-cf-conithorax-yellowMorph-VAN078.unaligned.fasta | 2307 | 3848714 | 1668.277 | 11.63511 | 209 | 4456 | 1680 | 2050 |
| Formicinae | Colobopsis-cf-conithorax-yellowMorph-VAN497.unaligned.fasta | 2331 | 1513683 | 649.3707 | 4.24483 | 206 | 1509 | 653 | 93 |
| Formicinae | Colobopsis-conithorax-VAN079.unaligned.fasta* | 2238 | 4468042 | 1996.444 | 15.32575 | 213 | 5850 | 1952 | 2079 |
| Formicinae | Colobopsis-conithorax-VAN080.unaligned.fasta | 2266 | 3956061 | 1745.835 | 12.93312 | 230 | 4413 | 1760.5 | 1995 |
| Formicinae | Colobopsis-conithorax-VAN081.unaligned.fasta | 2331 | 3369674 | 1445.592 | 10.23319 | 206 | 3551 | 1470 | 1904 |
| Formicinae | Colobopsis-conithorax-VAN082.unaligned.fasta | 2323 | 2807169 | 1208.424 | 8.288316 | 206 | 2754 | 1245 | 1652 |
| Formicinae | Colobopsis-conithorax-VAN083.unaligned.fasta | 2294 | 3179919 | 1386.19 | 10.42624 | 61 | 3736 | 1431.5 | 1785 |
| Formicinae | Colobopsis-conithorax-VAN084.unaligned.fasta | 2321 | 2718813 | 1171.397 | 8.497581 | 208 | 2559 | 1207 | 1569 |
| Formicinae | Colobopsis-conithorax-VAN085.unaligned.fasta | 2278 | 3572510 | 1568.266 | 10.68411 | 214 | 5260 | 1619 | 1974 |
| Formicinae | Colobopsis-conithorax-VAN496.unaligned.fasta | 2328 | 1715768 | 737.0137 | 5.016915 | 211 | 2169 | 743 | 284 |
| Myrmicinae | Crematogaster-abrupta-VAN086.unaligned.fasta* | 2386 | 2455695 | 1029.21 | 6.24637 | 214 | 2160 | 1055 | 1359 |
| Myrmicinae | Crematogaster-bicolor-VAN087.unaligned.fasta* | 2292 | 3807472 | 1661.201 | 10.42138 | 210 | 4248 | 1646 | 2110 |
| Myrmicinae | Crematogaster-bicolor-VAN088.unaligned.fasta | 2301 | 3553571 | 1544.359 | 9.710101 | 217 | 3640 | 1585 | 2014 |
| Ponerinae | Cryptopone-fusciceps-VAN089.unaligned.fasta | 2327 | 3682566 | 1582.538 | 11.561 | 218 | 5020 | 1569 | 2006 |
| Ponerinae | Cryptopone-fusciceps-VAN090.unaligned.fasta* | 2312 | 3296681 | 1425.9 | 9.914867 | 58 | 4114 | 1470.5 | 1886 |
| Ponerinae | Cryptopone-fusciceps-VAN091.unaligned.fasta | 2312 | 2810375 | 1215.56 | 8.953741 | 206 | 3593 | 1255.5 | 1597 |
| Ponerinae | Cryptopone-fusciceps-VAN092.unaligned.fasta | 2290 | 1702938 | 743.641 | 5.145493 | 59 | 2510 | 755 | 339 |
| Ponerinae | Cryptopone-spVAN01-VAN093.unaligned.fasta* | 2353 | 2347436 | 997.6354 | 6.972351 | 61 | 2193 | 1021 | 1231 |
| Ponerinae | Cryptopone-spVAN01-VAN094.unaligned.fasta | 2135 | 1999535 | 936.5504 | 7.12041 | 208 | 2493 | 948 | 946 |
| Proceratiinae | Discothyrea-spVAN01-VAN100.unaligned.fasta | 2224 | 2007767 | 902.7729 | 6.653147 | 207 | 2262 | 913 | 896 |
| Proceratiinae | Discothyrea-spVAN01-VAN101.unaligned.fasta* | 2320 | 2474569 | 1066.625 | 7.907485 | 224 | 6280 | 1063 | 1313 |
| Proceratiinae | Discothyrea-spVAN02-VAN095.unaligned.fasta | 2139 | 2415398 | 1129.218 | 9.600156 | 163 | 3131 | 1158 | 1327 |
| Proceratiinae | Discothyrea-spVAN02-VAN097.unaligned.fasta | 2223 | 2314163 | 1041.009 | 8.334628 | 206 | 2722 | 1057 | 1248 |
| Proceratiinae | Discothyrea-spVAN02-VAN098.unaligned.fasta* | 2208 | 3028173 | 1371.455 | 11.00803 | 207 | 4334 | 1406.5 | 1680 |
| Proceratiinae | Discothyrea-spVAN02-VAN099.unaligned.fasta | 2223 | 1691690 | 760.9942 | 5.328906 | 206 | 1945 | 763 | 340 |

| | | | | | | | | | |
|---|---|---|---|---|---|---|---|---|---|
| Ponerinae | Ectomomyrmex-spVAN01-VAN102.unaligned.fasta | 2015 | 2596901 | 1288.785 | 9.729122 | 207 | 3213 | 1310 | 1534 |
| Ponerinae | Ectomomyrmex-spVAN01-VAN103.unaligned.fasta | 2357 | 2734802 | 1160.289 | 8.169637 | 207 | 2705 | 1183 | 1579 |
| Ponerinae | Ectomomyrmex-spVAN01-VAN492.unaligned.fasta* | 2393 | 2641843 | 1103.988 | 6.976924 | 231 | 2768 | 1111 | 1517 |
| Ponerinae | Ectomomyrmex-spVAN01-VAN493.unaligned.fasta | 2387 | 2359389 | 988.4328 | 6.343027 | 207 | 2935 | 1004 | 1208 |
| Myrmicinae | Eurhopalothrix-procera-VAN104.unaligned.fasta | 2353 | 2782130 | 1182.376 | 8.515125 | 212 | 7069 | 1216 | 1646 |
| Myrmicinae | Eurhopalothrix-procera-VAN105.unaligned.fasta* | 2362 | 3060329 | 1295.652 | 8.68296 | 210 | 3741 | 1338.5 | 1822 |
| Myrmicinae | Eurhopalothrix-procera-VAN106.unaligned.fasta | 2226 | 2919922 | 1311.735 | 9.511201 | 211 | 3108 | 1358 | 1708 |
| Myrmicinae | Eurhopalothrix-procera-VAN107.unaligned.fasta | 2336 | 2075245 | 888.3754 | 5.697577 | 206 | 2134 | 903.5 | 826 |
| Amblyoponinae | Fulakora-spVAN01-VAN316.unaligned.fasta | 2200 | 4259355 | 1936.07 | 14.55943 | 214 | 6026 | 1931 | 2019 |
| Amblyoponinae | Fulakora-spVAN01-VAN317.unaligned.fasta* | 2265 | 4350811 | 1920.888 | 14.02192 | 207 | 4869 | 1896 | 2090 |
| Ponerinae | Hypoponera-cf-confinis-VAN121.unaligned.fasta* | 2331 | 1644355 | 705.429 | 4.512072 | 207 | 2048 | 714 | 185 |
| Ponerinae | Hypoponera-confinis-VAN120.unaligned.fasta* | 2234 | 4405265 | 1971.918 | 14.15779 | 210 | 4871 | 1986 | 2058 |
| Ponerinae | Hypoponera-confinis-VAN122.unaligned.fasta | 2203 | 4235727 | 1922.709 | 14.40301 | 218 | 5980 | 1891 | 2044 |
| Ponerinae | Hypoponera-confinis-VAN123.unaligned.fasta | 2302 | 4489347 | 1950.194 | 13.9823 | 206 | 5288 | 1909 | 2148 |
| Ponerinae | Hypoponera-eutrepta-VAN110.unaligned.fasta* | 2362 | 3287404 | 1391.788 | 9.859806 | 211 | 4819 | 1414 | 1852 |
| Ponerinae | Hypoponera-pruinosa-VAN111.unaligned.fasta | 2281 | 3861883 | 1693.066 | 11.92999 | 236 | 4749 | 1695 | 2039 |
| Ponerinae | Hypoponera-pruinosa-VAN112.unaligned.fasta | 2307 | 2199077 | 953.2193 | 6.508311 | 210 | 2483 | 962 | 1031 |
| Ponerinae | Hypoponera-pruinosa-VAN113.unaligned.fasta | 2317 | 3450762 | 1489.323 | 10.98028 | 208 | 4676 | 1499 | 1913 |
| Ponerinae | Hypoponera-pruinosa-VAN114.unaligned.fasta* | 2215 | 3976274 | 1795.158 | 13.13832 | 208 | 4355 | 1795 | 2015 |
| Ponerinae | Hypoponera-pruinosa-VAN116.unaligned.fasta | 2333 | 3686555 | 1580.178 | 11.00293 | 206 | 4358 | 1600 | 2004 |
| Ponerinae | Hypoponera-pruinosa-VAN117.unaligned.fasta | 2302 | 4327171 | 1879.744 | 13.78038 | 208 | 7108 | 1866 | 2116 |
| Ponerinae | Hypoponera-punctatissima-VAN118.unaligned.fasta* | 2312 | 3780895 | 1635.335 | 11.1469 | 212 | 4566 | 1665 | 2030 |
| Ponerinae | Hypoponera-punctatissima-VAN119.unaligned.fasta | 2380 | 2951369 | 1240.071 | 8.723103 | 208 | 3300 | 1257 | 1728 |
| Ponerinae | Hypoponera-vitensis-VAN109.unaligned.fasta* | 2384 | 2058890 | 863.6284 | 5.537249 | 192 | 2492 | 868 | 707 |
| Ponerinae | Leptogenys-foreli-VAN127.unaligned.fasta | 2270 | 1664711 | 733.3529 | 5.10719 | 57 | 1717 | 749 | 311 |
| Ponerinae | Leptogenys-foreli-VAN128.unaligned.fasta | 2341 | 3678453 | 1571.317 | 10.95581 | 206 | 3834 | 1596 | 1995 |
| Ponerinae | Leptogenys-hebrideana-VAN129.unaligned.fasta* | 2211 | 5006455 | 2264.34 | 18.41425 | 58 | 8660 | 2169 | 2116 |
| Ponerinae | Leptogenys-hebrideana-VAN130.unaligned.fasta | 2342 | 2691368 | 1149.175 | 8.282627 | 206 | 2879 | 1128 | 1494 |

| | | | | | | | | | |
|---|---|---|---|---|---|---|---|---|---|
| Ponerinae | Leptogenys-hebrideana-VAN134.unaligned.fasta | 2358 | 1609165 | 682.4279 | 4.343504 | 61 | 1734 | 685 | 143 |
| Ponerinae | Leptogenys-spVAN01-VAN131.unaligned.fasta | 2410 | 2698940 | 1119.892 | 7.249682 | 206 | 3121 | 1097 | 1548 |
| Ponerinae | Leptogenys-spVAN01-VAN132.unaligned.fasta* | 2293 | 3734259 | 1628.547 | 11.69203 | 248 | 5550 | 1597 | 2060 |
| Ponerinae | Leptogenys-spVAN01-VAN133.unaligned.fasta | 2373 | 3626465 | 1528.22 | 10.10118 | 234 | 3710 | 1530 | 2048 |
| Myrmicinae | Lordomyrma-spVAN01-VAN294.unaligned.fasta* | 2361 | 3560573 | 1508.078 | 8.770426 | 221 | 3870 | 1511 | 2110 |
| Myrmicinae | Monomorium-floricola-VAN135.unaligned.fasta | 2370 | 2066576 | 871.973 | 5.671314 | 211 | 1938 | 890.5 | 767 |
| Myrmicinae | Monomorium-floricola-VAN136.unaligned.fasta* | 2369 | 2359600 | 996.0321 | 6.261903 | 210 | 2440 | 1002 | 1190 |
| Myrmicinae | Monomorium-floricola-VAN137.unaligned.fasta | 2216 | 4402195 | 1986.55 | 13.11388 | 210 | 5604 | 1975 | 2104 |
| Myrmicinae | Monomorium-floricola-VAN138.unaligned.fasta | 2398 | 2255573 | 940.6059 | 5.77358 | 212 | 2228 | 947.5 | 981 |
| Myrmicinae | Monomorium-floricola-VAN139.unaligned.fasta | 2231 | 5538761 | 2482.636 | 21.08483 | 259 | 9231 | 2406 | 2114 |
| Myrmicinae | Myrmecina-spVAN01-VAN143.unaligned.fasta* | 2230 | 4814242 | 2158.853 | 15.84637 | 71 | 7010 | 2095.5 | 2134 |
| Myrmicinae | Myrmecina-spVAN01-VAN144.unaligned.fasta | 2277 | 4634857 | 2035.51 | 15.56527 | 217 | 6071 | 1955 | 2159 |
| Myrmicinae | Myrmecina-spVAN01-VAN145.unaligned.fasta | 2275 | 4500244 | 1978.129 | 14.80423 | 57 | 8190 | 1917 | 2153 |
| Myrmicinae | Myrmecina-spVAN01-VAN146.unaligned.fasta | 2276 | 4332329 | 1903.484 | 14.20474 | 247 | 8329 | 1833 | 2138 |
| Myrmicinae | Myrmecina-spVAN01-VAN147.unaligned.fasta | 2303 | 4298656 | 1866.546 | 14.27131 | 251 | 5537 | 1790 | 2129 |
| Myrmicinae | Myrmecina-spVAN02-VAN148.unaligned.fasta | 2333 | 4030399 | 1727.561 | 12.52872 | 223 | 6550 | 1681 | 2128 |
| Myrmicinae | Myrmecina-spVAN02-VAN149.unaligned.fasta* | 2259 | 4432976 | 1962.362 | 13.53087 | 207 | 6686 | 1948 | 2123 |
| Myrmicinae | Myrmecina-spVAN03-VAN150.unaligned.fasta | 2257 | 4236781 | 1877.174 | 12.91077 | 197 | 5343 | 1903 | 2089 |
| Myrmicinae | Myrmecina-spVAN03-VAN151.unaligned.fasta* | 2298 | 4414416 | 1920.982 | 14.58276 | 290 | 5404 | 1829 | 2164 |
| Myrmicinae | Myrmecina-spVAN03-VAN152.unaligned.fasta | 2273 | 4278621 | 1882.367 | 12.64172 | 225 | 4312 | 1872 | 2137 |
| Formicinae | Nylanderia-bourbonica-VAN153.unaligned.fasta* | 2290 | 4448884 | 1942.744 | 14.01148 | 224 | 5531 | 1936 | 2129 |
| Formicinae | Nylanderia-cf-bourbonica-VAN154.unaligned.fasta | 2357 | 3509130 | 1488.812 | 10.79136 | 233 | 3745 | 1491 | 1954 |
| Formicinae | Nylanderia-glabrior-VAN155.unaligned.fasta | 2353 | 3451090 | 1466.677 | 10.44206 | 214 | 4440 | 1434 | 1979 |
| Formicinae | Nylanderia-spVAN01-VAN159.unaligned.fasta | 2323 | 3313089 | 1426.211 | 9.921733 | 208 | 3149 | 1480 | 1884 |
| Formicinae | Nylanderia-spVAN01-VAN160.unaligned.fasta | 2316 | 3534248 | 1526.014 | 10.51288 | 211 | 4722 | 1557 | 1973 |
| Formicinae | Nylanderia-vaga-VAN156.unaligned.fasta | 2247 | 4968886 | 2211.342 | 16.91172 | 260 | 5573 | 2159 | 2127 |
| Formicinae | Nylanderia-vaga-VAN157.unaligned.fasta | 2245 | 4651724 | 2072.037 | 14.93714 | 207 | 5561 | 2077 | 2104 |
| Formicinae | Nylanderia-vaga-VAN162.unaligned.fasta | 2159 | 4261297 | 1973.736 | 15.63228 | 209 | 9621 | 1943 | 1992 |

| | | | | | | | | | |
|---|---|---|---|---|---|---|---|---|---|
| Formicinae | Nylanderia-vaga-VAN163.unaligned.fasta | 2233 | 5034583 | 2254.627 | 17.2284 | 207 | 8157 | 2187 | 2128 |
| Formicinae | Nylanderia-vaga-VAN164.unaligned.fasta | 2238 | 4789755 | 2140.194 | 15.58261 | 221 | 6179 | 2117.5 | 2128 |
| Formicinae | Nylanderia-vaga-VAN165.unaligned.fasta | 2221 | 4471605 | 2013.33 | 14.62631 | 226 | 5975 | 2002 | 2088 |
| Formicinae | Nylanderia-vaga-VAN166.unaligned.fasta* | 2285 | 4283388 | 1874.568 | 13.36404 | 211 | 5659 | 1881 | 2092 |
| Formicinae | Nylanderia-vaga-VAN167.unaligned.fasta | 2347 | 1408101 | 599.9578 | 4.442843 | 207 | 1982 | 572 | 93 |
| Ponerinae | Odontomachus-malignus-VAN169.unaligned.fasta* | 2336 | 3945152 | 1688.849 | 11.01401 | 211 | 4345 | 1689 | 2127 |
| Ponerinae | Odontomachus-simillimus-VAN170.unaligned.fasta | 2344 | 3963016 | 1690.706 | 10.53261 | 217 | 4412 | 1700.5 | 2150 |
| Ponerinae | Odontomachus-simillimus-VAN171.unaligned.fasta | 2412 | 3063243 | 1270.001 | 8.234248 | 213 | 3312 | 1279 | 1839 |
| Ponerinae | Odontomachus-simillimus-VAN172.unaligned.fasta | 2377 | 3030544 | 1274.945 | 8.60777 | 191 | 3647 | 1311 | 1790 |
| Ponerinae | Odontomachus-simillimus-VAN173.unaligned.fasta | 2381 | 2980084 | 1251.61 | 8.625964 | 208 | 4910 | 1275 | 1757 |
| Ponerinae | Odontomachus-simillimus-VAN174.unaligned.fasta* | 2372 | 3123179 | 1316.686 | 8.51997 | 206 | 4561 | 1338.5 | 1861 |
| Ponerinae | Odontomachus-simillimus-VAN175.unaligned.fasta | 2383 | 3065238 | 1286.294 | 8.698173 | 214 | 8551 | 1286 | 1852 |
| Ponerinae | Odontomachus-simillimus-VAN176.unaligned.fasta | 2284 | 3354994 | 1468.912 | 10.1915 | 208 | 5758 | 1479 | 1915 |
| Ponerinae | Odontomachus-simillimus-VAN177.unaligned.fasta | 2316 | 3536978 | 1527.193 | 9.677293 | 208 | 3771 | 1536 | 2035 |
| Ponerinae | Odontomachus-simillimus-VAN178.unaligned.fasta | 2264 | 3186439 | 1407.438 | 9.223284 | 206 | 3232 | 1398.5 | 1886 |
| Ponerinae | Odontomachus-simillimus-VAN179.unaligned.fasta | 2416 | 1818814 | 752.8204 | 4.632801 | 212 | 1965 | 744 | 286 |
| Dorylinae | Ooceraea-spVAN01-VAN379.unaligned.fasta* | 2213 | 1617332 | 730.8324 | 5.016247 | 57 | 2591 | 736 | 254 |
| Formicinae | Paraparatrechina-minutula-VAN161.unaligned.fasta | 2282 | 3634197 | 1592.549 | 12.72188 | 206 | 7031 | 1528.5 | 1989 |
| Formicinae | Paraparatrechina-minutula-VAN180.unaligned.fasta | 2267 | 3591346 | 1584.184 | 11.04036 | 209 | 4510 | 1592 | 1991 |
| Formicinae | Paraparatrechina-minutula-VAN181.unaligned.fasta | 2278 | 3238802 | 1421.774 | 10.86036 | 218 | 5496 | 1372.5 | 1873 |
| Formicinae | Paraparatrechina-minutula-VAN182.unaligned.fasta | 2353 | 3557645 | 1511.961 | 10.72051 | 212 | 5301 | 1510 | 2002 |
| Formicinae | Paraparatrechina-minutula-VAN183.unaligned.fasta* | 2298 | 4153896 | 1807.614 | 13.40882 | 219 | 5002 | 1782.5 | 2091 |
| Formicinae | Paraparatrechina-minutula-VAN185.unaligned.fasta | 2317 | 3933036 | 1697.469 | 12.19335 | 231 | 5041 | 1699 | 2059 |
| Formicinae | Paraparatrechina-minutula-VAN186.unaligned.fasta | 2345 | 3345840 | 1426.797 | 9.786551 | 161 | 3366 | 1462 | 1930 |
| Formicinae | Paraparatrechina-minutula-VAN187.unaligned.fasta | 1889 | 591330 | 313.0386 | 2.103738 | 59 | 865 | 293 | 0 |
| Formicinae | Paraparatrechina-minutula-VAN190.unaligned.fasta | 2287 | 4296819 | 1878.801 | 13.9032 | 251 | 5729 | 1857 | 2098 |
| Formicinae | Paraparatrechina-spVAN01-VAN188.unaligned.fasta* | 2263 | 4860064 | 2147.62 | 16.4863 | 57 | 6002 | 2090 | 2137 |
| Formicinae | Paraparatrechina-spVAN01-VAN189.unaligned.fasta | 2069 | 4338288 | 2096.804 | 16.55676 | 56 | 6309 | 2060 | 1951 |

| | | | | | | | | | |
|---|---|---|---|---|---|---|---|---|---|
| Dorylinae | Parasyscia-spVAN01-VAN191.unaligned.fasta* | 2222 | 1748827 | 787.0509 | 6.157872 | 56 | 4437 | 791 | 465 |
| Dorylinae | Parasyscia-spVAN02-VAN192.unaligned.fasta | 2321 | 2712058 | 1168.487 | 9.115352 | 218 | 5883 | 1147 | 1518 |
| Dorylinae | Parasyscia-spVAN02-VAN193.unaligned.fasta* | 2277 | 3834784 | 1684.139 | 13.33152 | 208 | 7196 | 1678 | 1969 |
| Dorylinae | Parasyscia-spVAN03-VAN194.unaligned.fasta | 2284 | 2733984 | 1197.016 | 8.96272 | 206 | 3246 | 1223.5 | 1588 |
| Dorylinae | Parasyscia-spVAN03-VAN494.unaligned.fasta* | 2243 | 3891615 | 1735.004 | 12.91497 | 209 | 5719 | 1769 | 1989 |
| Formicinae | Paratrechina-longicornis-VAN195.unaligned.fasta* | 2353 | 3920777 | 1666.289 | 12.36772 | 219 | 5253 | 1654 | 2061 |
| Formicinae | Paratrechina-longicornis-VAN196.unaligned.fasta | 2307 | 3851712 | 1669.576 | 12.70402 | 210 | 4543 | 1663 | 2010 |
| Formicinae | Paratrechina-longicornis-VAN197.unaligned.fasta | 2279 | 4513996 | 1980.692 | 15.86384 | 204 | 7457 | 1934 | 2111 |
| Formicinae | Paratrechina-longicornis-VAN198.unaligned.fasta | 2365 | 3446738 | 1457.395 | 11.38063 | 192 | 4655 | 1393 | 1915 |
| Formicinae | Paratrechina-longicornis-VAN199.unaligned.fasta | 2308 | 3839354 | 1663.498 | 12.0485 | 205 | 4477 | 1673 | 2035 |
| Ponerinae | Parvaponera-darwinii-VAN279.unaligned.fasta* | 2313 | 2513849 | 1086.835 | 7.751732 | 202 | 3021 | 1070 | 1344 |
| Ponerinae | Parvaponera-darwinii-VAN280.unaligned.fasta | 2025 | 1382634 | 682.7822 | 4.935895 | 206 | 1953 | 691 | 138 |
| Myrmicinae | Pheidole-epaoensis-VAN218.unaligned.fasta* | 2304 | 4225315 | 1833.904 | 11.2865 | 215 | 5803 | 1805 | 2186 |
| Myrmicinae | Pheidole-epaoensis-VAN219.unaligned.fasta | 2282 | 2569383 | 1125.935 | 7.765666 | 219 | 3480 | 1119 | 1443 |
| Myrmicinae | Pheidole-fervens-VAN200.unaligned.fasta* | 2260 | 840584 | 371.9398 | 2.060131 | 193 | 1138 | 361.5 | 2 |
| Myrmicinae | Pheidole-megacephala-VAN201.unaligned.fasta | 2339 | 3812924 | 1630.151 | 9.077074 | 217 | 3544 | 1640 | 2161 |
| Myrmicinae | Pheidole-megacephala-VAN202.unaligned.fasta* | 2234 | 4901942 | 2194.244 | 14.09071 | 324 | 6412 | 2140 | 2191 |
| Myrmicinae | Pheidole-nindi-VAN226.unaligned.fasta | 1813 | 3403045 | 1877.024 | 13.32663 | 209 | 4391 | 1891 | 1703 |
| Myrmicinae | Pheidole-nindi-VAN227.unaligned.fasta | 2197 | 4029874 | 1834.262 | 13.69123 | 64 | 7136 | 1734 | 2080 |
| Myrmicinae | Pheidole-nindi-VAN228.unaligned.fasta* | 2192 | 4498293 | 2052.141 | 12.84334 | 220 | 6248 | 2035 | 2116 |
| Myrmicinae | Pheidole-nindi-VAN229.unaligned.fasta | 2291 | 4434673 | 1935.693 | 12.40453 | 298 | 4831 | 1887 | 2200 |
| Myrmicinae | Pheidole-nindi-VAN231.unaligned.fasta | 2110 | 5543386 | 2627.197 | 19.25787 | 420 | 7879 | 2503.5 | 2087 |
| Myrmicinae | Pheidole-nindi-VAN232.unaligned.fasta | 2242 | 3945996 | 1760.034 | 11.47609 | 244 | 4945 | 1709 | 2116 |
| Myrmicinae | Pheidole-nivanuatu-VAN235.unaligned.fasta | 2304 | 4319658 | 1874.852 | 11.13665 | 247 | 6638 | 1866 | 2199 |
| Myrmicinae | Pheidole-nivanuatu-VAN236.unaligned.fasta | 2199 | 4659216 | 2118.789 | 14.15016 | 228 | 10243 | 2056 | 2134 |
| Myrmicinae | Pheidole-nivanuatu-VAN237.unaligned.fasta | 2124 | 4904969 | 2309.307 | 15.52538 | 323 | 7081 | 2242 | 2077 |
| Myrmicinae | Pheidole-nivanuatu-VAN238.unaligned.fasta* | 2163 | 5065060 | 2341.683 | 15.45106 | 73 | 6888 | 2274 | 2123 |
| Myrmicinae | Pheidole-oceanica-VAN205.unaligned.fasta | 2115 | 704063 | 332.8903 | 1.78949 | 206 | 927 | 322 | 0 |

| | | | | | | | | | |
|---|---|---|---|---|---|---|---|---|---|
| Myrmicinae | Pheidole-oceanica-VAN206.unaligned.fasta | 2333 | 3755147 | 1609.579 | 9.19338 | 208 | 4496 | 1610 | 2145 |
| Myrmicinae | Pheidole-oceanica-VAN207.unaligned.fasta | 2362 | 3341602 | 1414.734 | 8.017748 | 214 | 3031 | 1444.5 | 2017 |
| Myrmicinae | Pheidole-oceanica-VAN208.unaligned.fasta* | 2306 | 4159089 | 1803.595 | 10.90319 | 188 | 5542 | 1801.5 | 2180 |
| Myrmicinae | Pheidole-oceanica-VAN209.unaligned.fasta | 2319 | 3980263 | 1716.37 | 10.25189 | 211 | 4216 | 1724 | 2146 |
| Myrmicinae | Pheidole-oceanica-VAN210.unaligned.fasta | 2310 | 3989955 | 1727.253 | 10.60702 | 216 | 5202 | 1738 | 2144 |
| Myrmicinae | Pheidole-oceanica-VAN211.unaligned.fasta | 2293 | 4366818 | 1904.413 | 11.93123 | 291 | 5314 | 1882 | 2183 |
| Myrmicinae | Pheidole-oceanica-VAN212.unaligned.fasta | 2330 | 3913544 | 1679.633 | 9.958539 | 227 | 4205 | 1678 | 2160 |
| Myrmicinae | Pheidole-oceanica-VAN213.unaligned.fasta | 2285 | 845884 | 370.1899 | 2.221372 | 206 | 1001 | 354 | 1 |
| Myrmicinae | Pheidole-oceanica-VAN214.unaligned.fasta | 2314 | 1003027 | 433.4602 | 2.729023 | 193 | 1318 | 416 | 6 |
| Myrmicinae | Pheidole-oceanica-VAN215.unaligned.fasta | 2372 | 3494851 | 1473.377 | 8.243472 | 249 | 3567 | 1500.5 | 2083 |
| Myrmicinae | Pheidole-oceanica-VAN216.unaligned.fasta | 2342 | 1008731 | 430.7135 | 2.694884 | 186 | 1415 | 414 | 7 |
| Myrmicinae | Pheidole-spVAN01-VAN225.unaligned.fasta* | 2244 | 4756681 | 2119.733 | 13.30993 | 354 | 5179 | 2085 | 2182 |
| Myrmicinae | Pheidole-spVAN03-VAN233.unaligned.fasta* | 2182 | 4921603 | 2255.547 | 13.84722 | 56 | 5547 | 2224 | 2133 |
| Myrmicinae | Pheidole-spVAN03-VAN234.unaligned.fasta | 2225 | 4389227 | 1972.686 | 12.25522 | 333 | 4802 | 1938 | 2153 |
| Myrmicinae | Pheidole-spVAN06-VAN250.unaligned.fasta* | 2419 | 2708311 | 1119.599 | 6.527926 | 221 | 3517 | 1106 | 1546 |
| Myrmicinae | Pheidole-tanakarensis-VAN220.unaligned.fasta | 2300 | 4153630 | 1805.926 | 11.04986 | 92 | 5145 | 1793 | 2171 |
| Myrmicinae | Pheidole-tanakarensis-VAN221.unaligned.fasta* | 2203 | 4623190 | 2098.588 | 14.26555 | 319 | 6325 | 2041 | 2125 |
| Myrmicinae | Pheidole-tanakarensis-VAN222.unaligned.fasta | 2180 | 4793714 | 2198.951 | 13.95598 | 210 | 5843 | 2178.5 | 2130 |
| Myrmicinae | Pheidole-tanakarensis-VAN223.unaligned.fasta | 2187 | 4553048 | 2081.869 | 13.08506 | 201 | 5405 | 2060 | 2125 |
| Myrmicinae | Pheidole-umbonata-VAN239.unaligned.fasta | 2171 | 4998700 | 2302.487 | 16.12042 | 231 | 7090 | 2217 | 2114 |
| Myrmicinae | Pheidole-umbonata-VAN241.unaligned.fasta | 2167 | 4585460 | 2116.041 | 13.85039 | 218 | 5639 | 2078 | 2106 |
| Myrmicinae | Pheidole-umbonata-VAN242.unaligned.fasta | 2217 | 3925910 | 1770.821 | 12.99451 | 240 | 5992 | 1688 | 2064 |
| Myrmicinae | Pheidole-umbonata-VAN243.unaligned.fasta* | 2152 | 5281154 | 2454.068 | 16.85392 | 216 | 7530 | 2410.5 | 2101 |
| Myrmicinae | Pheidole-umbonata-VAN244.unaligned.fasta | 2232 | 4925829 | 2206.913 | 14.02667 | 261 | 6681 | 2159.5 | 2168 |
| Myrmicinae | Pheidole-umbonata-VAN245.unaligned.fasta | 2300 | 4187207 | 1820.525 | 14.09308 | 71 | 5264 | 1690 | 2163 |
| Myrmicinae | Pheidole-umbonata-VAN247.unaligned.fasta | 2184 | 5406642 | 2475.569 | 18.19004 | 299 | 7243 | 2365.5 | 2138 |
| Myrmicinae | Pheidole-umbonata-VAN248.unaligned.fasta | 1354 | 378749 | 279.726 | 1.847846 | 59 | 716 | 263 | 0 |
| Myrmicinae | Pheidole-umbonata-VAN249.unaligned.fasta | 2057 | 645046 | 313.5858 | 1.814389 | 183 | 966 | 296 | 0 |

| | | | | | | | | | |
|---|---|---|---|---|---|---|---|---|---|
| Formicinae | Plagiolepis-alluaudi-VAN251.unaligned.fasta | 1169 | 330530 | 282.7459 | 2.072934 | 59 | 859 | 266 | 0 |
| Formicinae | Plagiolepis-alluaudi-VAN252.unaligned.fasta* | 2281 | 1293018 | 566.8645 | 4.315108 | 207 | 2268 | 524 | 77 |
| Formicinae | Polyrhachis-aurea-fiorii-VAN253.unaligned.fasta | 2249 | 5070126 | 2254.391 | 18.90559 | 237 | 7100 | 2112 | 2150 |
| Formicinae | Polyrhachis-aurea-fiorii-VAN254.unaligned.fasta* | 2299 | 4225999 | 1838.19 | 13.85004 | 221 | 5596 | 1769 | 2123 |
| Formicinae | Polyrhachis-aurea-fiorii-VAN255.unaligned.fasta | 2355 | 2150314 | 913.0845 | 6.178235 | 211 | 2998 | 890 | 767 |
| Formicinae | Polyrhachis-aurea-fiorii-VAN256.unaligned.fasta | 2309 | 4051363 | 1754.596 | 12.70985 | 231 | 6345 | 1742 | 2072 |
| Formicinae | Polyrhachis-aurea-fiorii-VAN257.unaligned.fasta | 2347 | 3416110 | 1455.522 | 10.88076 | 223 | 6831 | 1417 | 1988 |
| Formicinae | Polyrhachis-aurea-fiorii-VAN258.unaligned.fasta | 2288 | 3723899 | 1627.578 | 11.43082 | 206 | 3814 | 1645 | 1983 |
| Formicinae | Polyrhachis-aurea-fiorii-VAN259.unaligned.fasta | 2250 | 4408281 | 1959.236 | 13.59506 | 209 | 5848 | 1955.5 | 2117 |
| Formicinae | Polyrhachis-aurea-fiorii-VAN260.unaligned.fasta | 2326 | 3861314 | 1660.066 | 12.01918 | 228 | 7694 | 1650.5 | 2061 |
| Ponerinae | Ponera-clavicornis-VAN261.unaligned.fasta* | 2341 | 3641976 | 1555.735 | 10.68779 | 206 | 5946 | 1574 | 2030 |
| Ponerinae | Ponera-clavicornis-VAN262.unaligned.fasta | 2370 | 3346359 | 1411.966 | 10.00144 | 210 | 4310 | 1413 | 1922 |
| Ponerinae | Ponera-clavicornis-VAN263.unaligned.fasta | 2309 | 3627504 | 1571.028 | 10.70052 | 208 | 3579 | 1601 | 1986 |
| Ponerinae | Ponera-clavicornis-VAN264.unaligned.fasta | 2362 | 3311975 | 1402.191 | 9.599252 | 237 | 4519 | 1408.5 | 1933 |
| Ponerinae | Ponera-clavicornis-VAN265.unaligned.fasta | 2347 | 3509569 | 1495.343 | 9.952774 | 208 | 3458 | 1511 | 2000 |
| Ponerinae | Ponera-clavicornis-VAN266.unaligned.fasta | 2237 | 3049606 | 1363.257 | 9.427934 | 207 | 3365 | 1396 | 1789 |
| Ponerinae | Ponera-incerta-VAN267.unaligned.fasta | 2348 | 2270513 | 966.9987 | 6.522119 | 218 | 2469 | 964 | 1054 |
| Ponerinae | Ponera-incerta-VAN268.unaligned.fasta* | 2341 | 3673218 | 1569.081 | 10.78884 | 208 | 4972 | 1572 | 2045 |
| Ponerinae | Ponera-incerta-VAN269.unaligned.fasta | 2358 | 3452091 | 1463.991 | 9.969764 | 165 | 4533 | 1486.5 | 1972 |
| Ponerinae | Ponera-incerta-VAN271.unaligned.fasta | 2341 | 3147232 | 1344.396 | 9.232801 | 206 | 3304 | 1380 | 1836 |
| Ponerinae | Ponera-incerta-VAN272.unaligned.fasta | 2243 | 4173372 | 1860.621 | 13.24022 | 158 | 7008 | 1838 | 2089 |
| Ponerinae | Ponera-spVAN05-VAN276.unaligned.fasta* | 2307 | 4119691 | 1785.735 | 12.14181 | 206 | 4873 | 1758 | 2144 |
| Ponerinae | Ponera-spVAN05-VAN277.unaligned.fasta | 2306 | 3786545 | 1642.04 | 10.84249 | 207 | 6155 | 1651 | 2085 |
| Ponerinae | Ponera-spVAN05-VAN498.unaligned.fasta | 2342 | 3191510 | 1362.728 | 9.394084 | 178 | 4618 | 1373.5 | 1861 |
| Ponerinae | Ponera-spVAN06-VAN278.unaligned.fasta* | 2394 | 2505448 | 1046.553 | 6.370975 | 218 | 2669 | 1034 | 1338 |
| Ponerinae | Ponera-tenuis-VAN273.unaligned.fasta | 2227 | 1191421 | 534.9892 | 3.502862 | 206 | 1778 | 519 | 24 |
| Ponerinae | Ponera-tenuis-VAN274.unaligned.fasta* | 2112 | 1809487 | 856.7647 | 6.051388 | 213 | 2404 | 853 | 598 |
| Ponerinae | Poponera-clavicornis-VAN115.unaligned.fasta | 2297 | 3122490 | 1359.377 | 9.450809 | 206 | 3533 | 1381 | 1810 |

| | | | | | | | | | |
|---|---|---|---|---|---|---|---|---|---|
| Ponerinae | Poponera-incerta-VAN124.unaligned.fasta | 2351 | 3560314 | 1514.383 | 10.66855 | 211 | 5087 | 1525 | 1987 |
| Amblyoponinae | Prionopelta-kraepelini-VAN281.unaligned.fasta* | 2299 | 3855195 | 1676.901 | 11.91045 | 216 | 5011 | 1686 | 2033 |
| Myrmicinae | Pristomyrmex-spVAN01-VAN283.unaligned.fasta | 2167 | 4767882 | 2200.222 | 15.05229 | 215 | 6657 | 2141 | 2096 |
| Myrmicinae | Pristomyrmex-spVAN01-VAN284.unaligned.fasta | 2344 | 3846943 | 1641.187 | 9.966697 | 236 | 4347 | 1614 | 2159 |
| Myrmicinae | Pristomyrmex-spVAN01-VAN495.unaligned.fasta* | 2246 | 4646873 | 2068.955 | 13.82903 | 236 | 5150 | 2031 | 2149 |
| Myrmicinae | Pristomyrmex-spVAN02-VAN285.unaligned.fasta | 2350 | 3951846 | 1681.637 | 10.56143 | 220 | 4900 | 1636 | 2182 |
| Myrmicinae | Pristomyrmex-spVAN02-VAN286.unaligned.fasta* | 2229 | 5037793 | 2260.114 | 15.99868 | 225 | 8605 | 2178 | 2165 |
| Proceratiinae | Proceratium-papuanum-VAN287.unaligned.fasta | 2297 | 3575997 | 1556.812 | 12.28975 | 60 | 5077 | 1528 | 1944 |
| Proceratiinae | Proceratium-papuanum-VAN288.unaligned.fasta* | 2259 | 3637581 | 1610.262 | 12.56856 | 206 | 4526 | 1590 | 1937 |
| Proceratiinae | Proceratium-papuanum-VAN289.unaligned.fasta | 2270 | 3085444 | 1359.226 | 9.943309 | 206 | 3502 | 1385 | 1779 |
| Proceratiinae | Proceratium-papuanum-VAN290.unaligned.fasta | 2284 | 2676537 | 1171.864 | 8.133905 | 175 | 3276 | 1195 | 1581 |
| Ponerinae | Pseudoponera-stigma-VAN292.unaligned.fasta | 2346 | 3037827 | 1294.896 | 8.440344 | 206 | 3289 | 1302 | 1848 |
| Ponerinae | Pseudoponera-stigma-VAN293.unaligned.fasta* | 2317 | 3954078 | 1706.551 | 12.01638 | 210 | 5738 | 1717 | 2092 |
| Myrmicinae | Rogeria-stigmatica-VAN295.unaligned.fasta | 2297 | 4565538 | 1987.609 | 12.00687 | 123 | 5124 | 1954 | 2220 |
| Myrmicinae | Rogeria-stigmatica-VAN296.unaligned.fasta* | 2329 | 4396294 | 1887.632 | 12.10027 | 123 | 6454 | 1853 | 2230 |
| Myrmicinae | Rogeria-stigmatica-VAN297.unaligned.fasta | 2320 | 4213778 | 1816.284 | 10.90697 | 213 | 5082 | 1824 | 2186 |
| Myrmicinae | Rogeria-stigmatica-VAN298.unaligned.fasta | 2377 | 3555337 | 1495.724 | 8.978034 | 221 | 4009 | 1504 | 2100 |
| Myrmicinae | Rogeria-stigmatica-VAN299.unaligned.fasta | 2335 | 3930976 | 1683.501 | 9.922043 | 218 | 4320 | 1697 | 2160 |
| Myrmicinae | Solenopsis-geminata-VAN301.unaligned.fasta* | 2351 | 3772300 | 1604.551 | 9.528796 | 208 | 4181 | 1605 | 2135 |
| Myrmicinae | Solenopsis-geminata-VAN302.unaligned.fasta | 2314 | 3561539 | 1539.127 | 9.234937 | 232 | 5175 | 1544 | 2081 |
| Myrmicinae | Solenopsis-papuana-VAN303.unaligned.fasta* | 2344 | 3903285 | 1665.224 | 9.079099 | 224 | 3985 | 1693 | 2170 |
| Myrmicinae | Solenopsis-papuana-VAN304.unaligned.fasta | 2382 | 3272430 | 1373.816 | 7.89485 | 220 | 3942 | 1388 | 2031 |
| Myrmicinae | Solenopsis-papuana-VAN305.unaligned.fasta | 2332 | 4187104 | 1795.499 | 10.50091 | 228 | 4039 | 1822 | 2174 |
| Myrmicinae | Solenopsis-spVAN04-VAN313.unaligned.fasta* | 2293 | 3954223 | 1724.476 | 9.920329 | 210 | 3855 | 1747 | 2136 |
| Myrmicinae | Solenopsis-spVAN04-VAN314.unaligned.fasta | 2340 | 3122643 | 1334.463 | 7.929262 | 223 | 3674 | 1331.5 | 1925 |
| Myrmicinae | Solenopsis-spVAN04-VAN315.unaligned.fasta | 2324 | 3631883 | 1562.772 | 8.611218 | 203 | 3131 | 1591 | 2116 |
| Myrmicinae | Strumigenys-emmae-VAN318.unaligned.fasta | 2291 | 3582808 | 1563.862 | 9.92145 | 218 | 4948 | 1540 | 2070 |
| Myrmicinae | Strumigenys-emmae-VAN319.unaligned.fasta | 2277 | 3936673 | 1728.886 | 10.29201 | 224 | 5219 | 1730 | 2138 |

| | | | | | | | | | |
|---|---|---|---|---|---|---|---|---|---|
| Myrmicinae | Strumigenys-emmae-VAN320.unaligned.fasta | 2202 | 3396929 | 1542.656 | 9.974545 | 286 | 4315 | 1511 | 1967 |
| Myrmicinae | Strumigenys-emmae-VAN321.unaligned.fasta* | 2385 | 3112724 | 1305.125 | 7.944442 | 247 | 3858 | 1282 | 1919 |
| Myrmicinae | Strumigenys-frivaldszkyi-VAN322.unaligned.fasta* | 2208 | 5360247 | 2427.648 | 17.11376 | 276 | 8577 | 2335.5 | 2168 |
| Myrmicinae | Strumigenys-frivaldszkyi-VAN323.unaligned.fasta | 2266 | 5011925 | 2211.794 | 15.33895 | 352 | 8477 | 2161 | 2206 |
| Myrmicinae | Strumigenys-frivaldszkyi-VAN324.unaligned.fasta | 2257 | 4629130 | 2051.01 | 12.40164 | 265 | 5504 | 2033 | 2177 |
| Myrmicinae | Strumigenys-frivaldszkyi-VAN325.unaligned.fasta | 2194 | 5145006 | 2345.035 | 15.37106 | 272 | 6310 | 2291 | 2148 |
| Myrmicinae | Strumigenys-frivaldszkyi-VAN326.unaligned.fasta | 2199 | 5181153 | 2356.141 | 15.50876 | 243 | 6612 | 2316 | 2139 |
| Myrmicinae | Strumigenys-frivaldszkyi-VAN327.unaligned.fasta | 2213 | 4900334 | 2214.34 | 14.42178 | 211 | 6565 | 2172 | 2153 |
| Myrmicinae | Strumigenys-frivaldszkyi-VAN489.unaligned.fasta | 2350 | 4041253 | 1719.682 | 12.47219 | 269 | 6691 | 1623 | 2182 |
| Myrmicinae | Strumigenys-godeffroyi-VAN328.unaligned.fasta* | 2252 | 4735798 | 2102.93 | 12.63895 | 216 | 5507 | 2067.5 | 2189 |
| Myrmicinae | Strumigenys-godeffroyi-VAN329.unaligned.fasta | 2251 | 4483278 | 1991.683 | 11.95224 | 212 | 6021 | 2017 | 2147 |
| Myrmicinae | Strumigenys-godeffroyi-VAN331.unaligned.fasta | 2169 | 4650433 | 2144.045 | 13.18089 | 243 | 6037 | 2157 | 2076 |
| Myrmicinae | Strumigenys-godeffroyi-VAN332.unaligned.fasta | 2267 | 4065050 | 1793.141 | 9.974167 | 232 | 4741 | 1789 | 2165 |
| Myrmicinae | Strumigenys-godeffroyi-VAN333.unaligned.fasta | 2233 | 4990352 | 2234.82 | 14.22332 | 240 | 7295 | 2180 | 2189 |
| Myrmicinae | Strumigenys-godeffroyi-VAN334.unaligned.fasta | 2320 | 3940727 | 1698.589 | 9.564064 | 237 | 5520 | 1696 | 2175 |
| Myrmicinae | Strumigenys-karawajewi-VAN335.unaligned.fasta* | 2229 | 4662583 | 2091.782 | 12.88381 | 216 | 4977 | 2070 | 2158 |
| Myrmicinae | Strumigenys-karawajewi-VAN336.unaligned.fasta | 2392 | 2643704 | 1105.227 | 6.235735 | 206 | 2321 | 1131 | 1586 |
| Myrmicinae | Strumigenys-rogeri-VAN338.unaligned.fasta* | 2174 | 5778686 | 2658.089 | 19.54418 | 310 | 9694 | 2514 | 2145 |
| Myrmicinae | Strumigenys-rogeri-VAN339.unaligned.fasta | 2176 | 4661613 | 2142.285 | 13.01299 | 226 | 7010 | 2132 | 2099 |
| Myrmicinae | Strumigenys-rogeri-VAN340.unaligned.fasta | 2229 | 4895945 | 2196.476 | 13.54889 | 211 | 6077 | 2163 | 2174 |
| Myrmicinae | Strumigenys-rogeri-VAN341.unaligned.fasta | 2191 | 5495695 | 2508.304 | 17.33439 | 216 | 7190 | 2404 | 2156 |
| Myrmicinae | Strumigenys-rogeri-VAN342.unaligned.fasta | 2125 | 6875704 | 3235.625 | 27.57593 | 315 | 9428 | 2976 | 2109 |
| Myrmicinae | Strumigenys-rogeri-VAN343.unaligned.fasta | 2217 | 5140570 | 2318.705 | 16.28932 | 244 | 10415 | 2210 | 2183 |
| Myrmicinae | Strumigenys-spVAN01-VAN344.unaligned.fasta | 2361 | 3115389 | 1319.521 | 7.839821 | 102 | 4529 | 1329 | 1932 |
| Myrmicinae | Strumigenys-spVAN01-VAN345.unaligned.fasta | 2291 | 4319723 | 1885.519 | 11.75303 | 58 | 5800 | 1846 | 2193 |
| Myrmicinae | Strumigenys-spVAN01-VAN346.unaligned.fasta* | 2237 | 4808989 | 2149.749 | 13.76369 | 218 | 7694 | 2134 | 2163 |
| Myrmicinae | Strumigenys-spVAN01-VAN347.unaligned.fasta | 2193 | 4564282 | 2081.296 | 13.17304 | 57 | 4956 | 2053 | 2108 |
| Myrmicinae | Strumigenys-spVAN01-VAN348.unaligned.fasta | 2227 | 4880708 | 2191.607 | 14.26903 | 221 | 6650 | 2143 | 2156 |

| | | | | | | | | | |
|---|---|---|---|---|---|---|---|---|---|
| Myrmicinae | Strumigenys-spVAN10-VAN349.unaligned.fasta* | 2213 | 4842761 | 2188.324 | 14.26906 | 210 | 6526 | 2129 | 2159 |
| Myrmicinae | Strumigenys-spVAN10-VAN350.unaligned.fasta | 2370 | 3141437 | 1325.501 | 8.37848 | 223 | 5206 | 1300 | 1916 |
| Myrmicinae | Strumigenys-spVAN12-VAN351.unaligned.fasta | 2299 | 4012945 | 1745.518 | 11.28708 | 221 | 6271 | 1712 | 2155 |
| Myrmicinae | Strumigenys-spVAN12-VAN352.unaligned.fasta* | 2182 | 5377553 | 2464.506 | 16.1981 | 292 | 7709 | 2385 | 2152 |
| Myrmicinae | Strumigenys-spVAN12-VAN363.unaligned.fasta | 2332 | 4002522 | 1716.347 | 11.80365 | 242 | 5607 | 1637.5 | 2183 |
| Myrmicinae | Strumigenys-spVAN13-VAN353.unaligned.fasta | 2288 | 4324780 | 1890.201 | 12.57015 | 135 | 5733 | 1819 | 2207 |
| Myrmicinae | Strumigenys-spVAN13-VAN354.unaligned.fasta* | 2240 | 4615824 | 2060.636 | 14.66296 | 262 | 8387 | 1981 | 2156 |
| Myrmicinae | Strumigenys-spVAN13-VAN355.unaligned.fasta | 2287 | 4286683 | 1874.369 | 11.90625 | 223 | 5428 | 1844 | 2179 |
| Myrmicinae | Strumigenys-spVAN13-VAN356.unaligned.fasta | 2320 | 3991810 | 1720.608 | 11.50368 | 306 | 5001 | 1674 | 2158 |
| Myrmicinae | Strumigenys-spVAN13-VAN357.unaligned.fasta | 2341 | 3962703 | 1692.739 | 10.68201 | 261 | 4522 | 1647 | 2191 |
| Myrmicinae | Strumigenys-spVAN13-VAN488.unaligned.fasta | 2403 | 2626094 | 1092.84 | 6.741126 | 212 | 4282 | 1061 | 1430 |
| Myrmicinae | Strumigenys-spVAN14-VAN358.unaligned.fasta* | 2294 | 4427848 | 1930.187 | 12.89315 | 221 | 6475 | 1868 | 2202 |
| Myrmicinae | Strumigenys-spVAN14-VAN359.unaligned.fasta | 2336 | 3779173 | 1617.797 | 9.798406 | 228 | 5499 | 1601.5 | 2171 |
| Myrmicinae | Strumigenys-spVAN15-VAN360.unaligned.fasta | 2292 | 4777407 | 2084.384 | 17.21525 | 267 | 9041 | 1923.5 | 2191 |
| Myrmicinae | Strumigenys-spVAN15-VAN361.unaligned.fasta* | 2231 | 5221298 | 2340.34 | 19.99639 | 196 | 12701 | 2182 | 2162 |
| Myrmicinae | Strumigenys-spVAN16-VAN362.unaligned.fasta* | 2281 | 4532030 | 1986.861 | 14.59522 | 220 | 5743 | 1906 | 2176 |
| Myrmicinae | Strumigenys-szalayi-VAN365.unaligned.fasta | 2264 | 4582059 | 2023.878 | 12.95784 | 258 | 5528 | 1999 | 2171 |
| Myrmicinae | Strumigenys-szalayi-VAN366.unaligned.fasta | 2234 | 4533638 | 2029.381 | 12.58283 | 244 | 5495 | 2007 | 2162 |
| Myrmicinae | Strumigenys-szalayi-VAN367.unaligned.fasta | 2274 | 4375320 | 1924.063 | 11.83757 | 293 | 5390 | 1883.5 | 2176 |
| Myrmicinae | Strumigenys-szalayi-VAN368.unaligned.fasta | 2237 | 4954778 | 2214.921 | 15.03565 | 334 | 7179 | 2148 | 2177 |
| Myrmicinae | Strumigenys-szalayi-VAN369.unaligned.fasta* | 2232 | 4838205 | 2167.655 | 14.92785 | 259 | 7587 | 2103.5 | 2165 |
| Myrmicinae | Strumigenys-szalayi-VAN370.unaligned.fasta | 2286 | 4482871 | 1961.011 | 12.38089 | 261 | 5450 | 1927 | 2197 |
| Myrmicinae | Strumigenys-szalayi-VAN371.unaligned.fasta | 2305 | 4051227 | 1757.582 | 10.27384 | 221 | 4363 | 1758 | 2163 |
| Myrmicinae | Syllophopsis-australica-VAN372.unaligned.fasta* | 2224 | 4310588 | 1938.214 | 11.6909 | 240 | 4431 | 1931 | 2130 |
| Myrmicinae | Syllophopsis-australica-VAN373.unaligned.fasta | 2259 | 4667883 | 2066.349 | 11.73451 | 209 | 4885 | 2058 | 2184 |
| Myrmicinae | Syllophopsis-australica-VAN374.unaligned.fasta | 2146 | 4255716 | 1983.092 | 11.88728 | 212 | 5566 | 1969.5 | 2069 |
| Myrmicinae | Syllophopsis-australica-VAN375.unaligned.fasta | 2310 | 4196752 | 1816.776 | 11.13634 | 239 | 4319 | 1777 | 2201 |
| Myrmicinae | Syllophopsis-australica-VAN376.unaligned.fasta | 2235 | 4518166 | 2021.551 | 11.97812 | 224 | 5325 | 2017 | 2157 |

| | | | | | | | | | |
|---|---|---|---|---|---|---|---|---|---|
| Myrmicinae | Syllophopsis-australica-VAN377.unaligned.fasta | 2258 | 4614017 | 2043.409 | 11.70286 | 246 | 4868 | 2026 | 2192 |
| Myrmicinae | Syllophopsis-australica-VAN378.unaligned.fasta | 2278 | 4424468 | 1942.26 | 11.56516 | 228 | 5712 | 1910 | 2206 |
| Dolichoderinae | Tapinoma-indicum-timidum-VAN387.unaligned.fasta* | 2291 | 2006444 | 875.794 | 6.204949 | 213 | 2812 | 850 | 651 |
| Dolichoderinae | Tapinoma-indicum-timidum-VAN491.unaligned.fasta | 2306 | 2734099 | 1185.646 | 8.658686 | 222 | 3716 | 1167 | 1565 |
| Dolichoderinae | Tapinoma-melanocephalum-VAN380.unaligned.fasta* | 2199 | 4845508 | 2203.505 | 15.11092 | 223 | 6148 | 2203 | 2106 |
| Dolichoderinae | Tapinoma-melanocephalum-VAN381.unaligned.fasta | 2168 | 4706433 | 2170.864 | 16.34301 | 169 | 11368 | 2130 | 2060 |
| Dolichoderinae | Tapinoma-melanocephalum-VAN382.unaligned.fasta | 2267 | 4442968 | 1959.845 | 13.79494 | 206 | 6583 | 1912 | 2134 |
| Dolichoderinae | Tapinoma-melanocephalum-VAN383.unaligned.fasta | 2175 | 4638470 | 2132.63 | 16.30709 | 216 | 11996 | 2089 | 2063 |
| Dolichoderinae | Tapinoma-melanocephalum-VAN384.unaligned.fasta | 2156 | 4222650 | 1958.558 | 14.17335 | 56 | 6364 | 1954 | 2014 |
| Dolichoderinae | Tapinoma-melanocephalum-VAN385.unaligned.fasta | 2193 | 5047416 | 2301.603 | 16.4945 | 230 | 7563 | 2278 | 2097 |
| Dolichoderinae | Tapinoma-melanocephalum-VAN490.unaligned.fasta | 2349 | 3249595 | 1383.395 | 10.49672 | 234 | 6074 | 1322 | 1893 |
| Dolichoderinae | Tapinoma-spVAN01-VAN386.unaligned.fasta* | 2236 | 4046705 | 1809.797 | 13.24801 | 206 | 6392 | 1805.5 | 2033 |
| Dolichoderinae | Technomyrmex-vitiensis-VAN389.unaligned.fasta* | 2293 | 3422968 | 1492.79 | 9.846577 | 206 | 3993 | 1518 | 1965 |
| Dolichoderinae | Technomyrmex-vitiensis-VAN390.unaligned.fasta | 2270 | 3552223 | 1564.856 | 10.50484 | 214 | 6538 | 1588 | 1991 |
| Dolichoderinae | Technomyrmex-vitiensis-VAN391.unaligned.fasta | 2274 | 3362288 | 1478.579 | 10.1107 | 210 | 3450 | 1508 | 1910 |
| Dolichoderinae | Technomyrmex-vitiensis-VAN393.unaligned.fasta | 2305 | 3726487 | 1616.697 | 10.85129 | 222 | 4856 | 1618 | 2060 |
| Myrmicinae | Tetramorium-bicarinatum-VAN396.unaligned.fasta* | 2336 | 3350275 | 1434.193 | 9.47365 | 216 | 3863 | 1398.5 | 1990 |
| Myrmicinae | Tetramorium-bicarinatum-VAN400.unaligned.fasta | 2239 | 4565811 | 2039.219 | 13.98338 | 238 | 7533 | 1964 | 2157 |
| Myrmicinae | Tetramorium-insolens-VAN395.unaligned.fasta | 2351 | 3792747 | 1613.248 | 10.35609 | 75 | 6045 | 1562 | 2170 |
| Myrmicinae | Tetramorium-insolens-VAN397.unaligned.fasta | 2395 | 2463850 | 1028.747 | 7.02312 | 225 | 8917 | 1021 | 1292 |
| Myrmicinae | Tetramorium-insolens-VAN398.unaligned.fasta* | 2347 | 4230099 | 1802.343 | 12.63346 | 221 | 8351 | 1732 | 2211 |
| Myrmicinae | Tetramorium-insolens-VAN399.unaligned.fasta | 2328 | 3815683 | 1639.039 | 9.9856 | 209 | 4422 | 1624.5 | 2161 |
| Myrmicinae | Tetramorium-insolens-VAN402.unaligned.fasta | 2416 | 2158608 | 893.4636 | 5.714461 | 194 | 2316 | 877 | 778 |
| Myrmicinae | Tetramorium-pacificum-VAN404.unaligned.fasta | 2201 | 5794512 | 2632.672 | 21.19056 | 228 | 10570 | 2507 | 2149 |
| Myrmicinae | Tetramorium-pacificum-VAN405.unaligned.fasta | 2078 | 7230018 | 3479.316 | 32.47766 | 338 | 12563 | 3242.5 | 2042 |
| Myrmicinae | Tetramorium-pacificum-VAN406.unaligned.fasta | 2255 | 4929716 | 2186.127 | 15.76534 | 153 | 9363 | 2107 | 2176 |
| Myrmicinae | Tetramorium-pacificum-VAN407.unaligned.fasta* | 2164 | 6802428 | 3143.451 | 28.78312 | 168 | 14457 | 2920 | 2131 |
| Myrmicinae | Tetramorium-pacificum-VAN408.unaligned.fasta | 2213 | 5532320 | 2499.919 | 20.82185 | 246 | 10010 | 2361 | 2148 |

| | | | | | | | | | |
|---|---|---|---|---|---|---|---|---|---|
| Myrmicinae | Tetramorium-pacificum-VAN409.unaligned.fasta | 2331 | 3911978 | 1678.24 | 10.22035 | 219 | 3705 | 1702 | 2121 |
| Myrmicinae | Tetramorium-pacificum-VAN410.unaligned.fasta | 2322 | 1349143 | 581.0263 | 3.796387 | 207 | 1631 | 559 | 62 |
| Myrmicinae | Tetramorium-simillimum-VAN411.unaligned.fasta* | 2168 | 6193583 | 2856.819 | 25.66574 | 293 | 11412 | 2660.5 | 2134 |
| Myrmicinae | Tetramorium-simillimum-VAN412.unaligned.fasta | 2109 | 5942443 | 2817.659 | 22.88965 | 233 | 10254 | 2732 | 2052 |
| Myrmicinae | Tetramorium-simillimum-VAN413.unaligned.fasta | 2214 | 4954429 | 2237.773 | 18.03419 | 186 | 10239 | 2158 | 2106 |
| Myrmicinae | Tetramorium-simillimum-VAN414.unaligned.fasta | 2367 | 2956384 | 1249 | 8.666829 | 230 | 3837 | 1215 | 1752 |
| Myrmicinae | Tetramorium-simillimum-VAN415.unaligned.fasta | 2288 | 3617907 | 1581.253 | 10.6286 | 187 | 3679 | 1601 | 2007 |
| Myrmicinae | Tetramorium-simillimum-VAN416.unaligned.fasta | 2353 | 2268876 | 964.2482 | 7.421899 | 222 | 2553 | 904 | 922 |
| Myrmicinae | Tetramorium-smithi-VAN422.unaligned.fasta* | 2225 | 4860664 | 2184.568 | 15.05489 | 210 | 6125 | 2147 | 2144 |
| Myrmicinae | Tetramorium-smithi-VAN423.unaligned.fasta | 2253 | 4827249 | 2142.587 | 14.97492 | 230 | 5266 | 2089 | 2170 |
| Myrmicinae | Tetramorium-spVAN01-VAN417.unaligned.fasta | 1707 | 6554801 | 3839.954 | 45.01003 | 276 | 17969 | 3473 | 1683 |
| Myrmicinae | Tetramorium-spVAN01-VAN418.unaligned.fasta | 2279 | 4823462 | 2116.482 | 14.96196 | 56 | 10576 | 2063 | 2204 |
| Myrmicinae | Tetramorium-spVAN01-VAN419.unaligned.fasta* | 2162 | 6125122 | 2833.081 | 23.94746 | 56 | 16875 | 2661 | 2123 |
| Myrmicinae | Tetramorium-spVAN01-VAN420.unaligned.fasta | 2178 | 4219490 | 1937.323 | 12.90746 | 262 | 4469 | 1919.5 | 2064 |
| Myrmicinae | Tetramorium-tonganum-VAN424.unaligned.fasta | 2379 | 1336386 | 561.7427 | 3.660651 | 206 | 2008 | 544 | 46 |
| Myrmicinae | Tetramorium-tonganum-VAN425.unaligned.fasta* | 2118 | 6805920 | 3213.371 | 32.57247 | 57 | 11485 | 2893.5 | 2066 |
| Myrmicinae | Tetramorium-tonganum-VAN426.unaligned.fasta | 2399 | 1585998 | 661.108 | 4.26712 | 208 | 1904 | 644 | 150 |
| Myrmicinae | Tetramorium-tonganum-VAN427.unaligned.fasta | 2234 | 4923978 | 2204.108 | 16.737 | 251 | 8010 | 2141.5 | 2151 |
| Dolichoderinae | Turneria-dahlii-VAN428.unaligned.fasta | 2288 | 4032359 | 1762.395 | 12.8981 | 210 | 12709 | 1760 | 2075 |
| Dolichoderinae | Turneria-dahlii-VAN429.unaligned.fasta* | 2120 | 6163039 | 2907.094 | 25.99169 | 289 | 13479 | 2741 | 2069 |
| Dolichoderinae | Turneria-dahlii-VAN431.unaligned.fasta | 2271 | 4100083 | 1805.409 | 13.06427 | 214 | 7382 | 1774 | 2095 |
| Dolichoderinae | Turneria-dahlii-VAN432.unaligned.fasta | 2210 | 4835611 | 2188.059 | 16.87901 | 56 | 7336 | 2178.5 | 2072 |
| Dolichoderinae | Turneria-dahlii-VAN433.unaligned.fasta | 2304 | 3896397 | 1691.145 | 12.44757 | 207 | 6875 | 1698.5 | 2044 |
| Dolichoderinae | Turneria-pacifica-VAN436.unaligned.fasta | 2301 | 3805608 | 1653.893 | 11.84237 | 209 | 4411 | 1667 | 2022 |
| Dolichoderinae | Turneria-pacifica-VAN437.unaligned.fasta | 2296 | 3907694 | 1701.957 | 11.69221 | 210 | 4986 | 1741 | 2050 |
| Myrmicinae | Vollenhovia-denticulata-VAN438.unaligned.fasta* | 2353 | 3155168 | 1340.913 | 10.90122 | 218 | 12440 | 1280 | 1850 |
| Myrmicinae | Vollenhovia-denticulata-VAN439.unaligned.fasta | 2326 | 3077625 | 1323.141 | 8.593566 | 185 | 4430 | 1302.5 | 1897 |
| Myrmicinae | Vollenhovia-denticulata-VAN440.unaligned.fasta | 2237 | 4752765 | 2124.616 | 15.15621 | 240 | 5767 | 2054 | 2157 |

| | | | | | | | | | |
|---|---|---|---|---|---|---|---|---|---|
| Myrmicinae | Vollenhovia-denticulata-VAN441.unaligned.fasta | 2280 | 3921749 | 1720.065 | 11.33193 | 214 | 4754 | 1720.5 | 2078 |
| Myrmicinae | Vollenhovia-oblonga-VAN443.unaligned.fasta | 1379 | 376842 | 273.2719 | 1.433914 | 59 | 570 | 264 | 0 |
| Myrmicinae | Vollenhovia-oblonga-VAN444.unaligned.fasta | 2181 | 818468 | 375.2719 | 2.264818 | 152 | 1011 | 363 | 1 |
| Myrmicinae | Vollenhovia-oblonga-VAN445.unaligned.fasta | 2328 | 1301041 | 558.8664 | 3.367962 | 207 | 1653 | 559 | 18 |
| Myrmicinae | Vollenhovia-oblonga-VAN446.unaligned.fasta | 2275 | 3927438 | 1726.346 | 11.24896 | 217 | 5506 | 1729 | 2086 |
| Myrmicinae | Vollenhovia-oblonga-VAN447.unaligned.fasta* | 2288 | 4051338 | 1770.69 | 11.92789 | 219 | 7071 | 1757.5 | 2104 |
| Myrmicinae | Vollenhovia-oblonga-VAN448.unaligned.fasta | 2316 | 3665753 | 1582.795 | 10.39862 | 207 | 4771 | 1607.5 | 2040 |
| Myrmicinae | Vollenhovia-oblonga-VAN449.unaligned.fasta | 2288 | 4179267 | 1826.603 | 12.95584 | 227 | 6793 | 1773.5 | 2121 |
| Myrmicinae | Vollenhovia-oblonga-VAN450.unaligned.fasta | 2301 | 3963273 | 1722.413 | 11.52574 | 220 | 5435 | 1707 | 2114 |
| Myrmicinae | Vollenhovia-oblonga-VAN451.unaligned.fasta | 2380 | 2851049 | 1197.92 | 7.618421 | 208 | 3400 | 1203 | 1740 |
| Myrmicinae | Vollenhovia-oblonga-VAN452.unaligned.fasta | 2351 | 1884212 | 801.4513 | 5.150388 | 215 | 2005 | 798 | 464 |
| Myrmicinae | Vollenhovia-oblonga-VAN453.unaligned.fasta | 999 | 258147 | 258.4054 | 1.477008 | 110 | 585 | 248 | 0 |
| Myrmicinae | Vollenhovia-oblonga-VAN454.unaligned.fasta | 1809 | 568051 | 314.0138 | 1.934428 | 59 | 1224 | 299 | 1 |
| Myrmicinae | Vollenhovia-oblonga-VAN456.unaligned.fasta | 1864 | 590680 | 316.8884 | 1.760997 | 206 | 1210 | 306 | 1 |
| Myrmicinae | Vollenhovia-spVAN01-VAN457.unaligned.fasta | 2275 | 3872306 | 1702.113 | 11.54905 | 210 | 4489 | 1725 | 2031 |
| Myrmicinae | Vollenhovia-spVAN01-VAN458.unaligned.fasta | 2277 | 4148406 | 1821.874 | 12.12762 | 222 | 5522 | 1821 | 2110 |
| Myrmicinae | Vollenhovia-spVAN01-VAN459.unaligned.fasta* | 2265 | 4266683 | 1883.745 | 12.59482 | 271 | 4932 | 1868 | 2121 |
| Myrmicinae | Vollenhovia-spVAN01-VAN460.unaligned.fasta | 2300 | 3910479 | 1700.208 | 10.86849 | 259 | 4261 | 1702 | 2099 |
| Myrmicinae | Vollenhovia-spVAN01-VAN461.unaligned.fasta | 2300 | 3873232 | 1684.014 | 10.86759 | 153 | 4656 | 1702.5 | 2072 |
| Myrmicinae | Vollenhovia-spVAN01-VAN462.unaligned.fasta | 2282 | 3958248 | 1734.552 | 11.22863 | 230 | 4630 | 1732 | 2098 |
| Myrmicinae | Vollenhovia-spVAN01-VAN463.unaligned.fasta | 2392 | 2676699 | 1119.021 | 7.063238 | 206 | 3546 | 1122 | 1542 |
| Myrmicinae | Vollenhovia-spVAN01-VAN464.unaligned.fasta | 2302 | 3691808 | 1603.739 | 10.22931 | 227 | 4277 | 1613 | 2051 |
| Myrmicinae | Vollenhovia-spVAN01-VAN465.unaligned.fasta | 2375 | 2977520 | 1253.693 | 8.063801 | 216 | 3426 | 1240 | 1791 |
| Myrmicinae | Vollenhovia-spVAN01-VAN466.unaligned.fasta | 2356 | 2709968 | 1150.241 | 7.365412 | 207 | 2964 | 1163.5 | 1619 |
| Myrmicinae | Vollenhovia-spVAN01-VAN467.unaligned.fasta | 2264 | 4238605 | 1872.175 | 12.87917 | 244 | 5149 | 1844 | 2114 |
| Myrmicinae | Vollenhovia-spVAN04-VAN468.unaligned.fasta* | 2257 | 4727178 | 2094.452 | 15.38823 | 231 | 7697 | 2047 | 2143 |
| Myrmicinae | Vollenhovia-spVAN04-VAN469.unaligned.fasta | 2272 | 4295985 | 1890.838 | 12.49128 | 229 | 4884 | 1890 | 2114 |
| Myrmicinae | Vollenhovia-spVAN04-VAN471.unaligned.fasta | 2306 | 3982420 | 1726.982 | 11.6396 | 217 | 4700 | 1734 | 2083 |

| | | | | | | | | | |
|---|---|---|---|---|---|---|---|---|---|
| Myrmicinae | Vollenhovia-spVAN04-VAN472.unaligned.fasta | 2260 | 4725216 | 2090.804 | 14.89007 | 210 | 6255 | 2049 | 2150 |
| Myrmicinae | Vollenhovia-spVAN05-VAN473.unaligned.fasta | 2286 | 4082035 | 1785.667 | 12.31492 | 209 | 6438 | 1777 | 2101 |
| Myrmicinae | Vollenhovia-spVAN05-VAN474.unaligned.fasta | 2298 | 2993128 | 1302.493 | 8.494264 | 213 | 3088 | 1329 | 1808 |
| Myrmicinae | Vollenhovia-spVAN05-VAN475.unaligned.fasta* | 2268 | 4421934 | 1949.706 | 14.41189 | 233 | 5361 | 1889 | 2110 |
| Myrmicinae | Vollenhovia-spVAN06-VAN470.unaligned.fasta* | 2262 | 4675639 | 2067.038 | 15.15697 | 214 | 6010 | 2016.5 | 2131 |

**Table S4:** UCE summary statistics of subfamily alignments using AMAS (Borowiec, 2016).

| Alignment_name | No_of_taxa | Alignment_length | Total_matrix_cells | Undetermined_characters | Missing_percent | No_variable_sites | Proportion_variable_sites | Parsimony_informative_sites | Proportion_parsimony_informative | AT_content | GC_content |
|---|---|---|---|---|---|---|---|---|---|---|---|
| Amblyoponinae-90p.phylip | 7 | 3056162 | 21393134 | 2290482 | 10.707 | 895149 | 0.293 | 606380 | 0.198 | 0.563 | 0.437 |
| Dolichoderinae-90p.phylip | 22 | 3206112 | 70534464 | 10916323 | 15.477 | 925419 | 0.289 | 705033 | 0.22 | 0.583 | 0.417 |
| Dorylinae-90p.phylip | 6 | 2274052 | 13644312 | 1854411 | 13.591 | 310617 | 0.137 | 54037 | 0.024 | 0.554 | 0.446 |
| Formicinae-90p.phylip | 90 | 2724312 | 245188080 | 45074151 | 18.384 | 1253385 | 0.46 | 1020843 | 0.375 | 0.601 | 0.399 |
| Myrmicinae-90p.phylip | 252 | 2684502 | 676494504 | 128189969 | 18.949 | 1855073 | 0.691 | 1602567 | 0.597 | 0.567 | 0.433 |
| Ponerinae-90p.phylip | 75 | 2125477 | 159410775 | 26915499 | 16.884 | 1164311 | 0.548 | 1010163 | 0.475 | 0.537 | 0.463 |
| Proceratiinae-90p.phylip | 11 | 2069743 | 22767173 | 3099452 | 13.614 | 720680 | 0.348 | 643403 | 0.311 | 0.558 | 0.442 |

**Table S5:** The 50 most “clock-like” UCE loci based on the “kinda_date.R” script (Borowiec et al., 2025) that were used for the time-calibrated phylogeny using MCMCTree. UCE loci are sorted by the “Weighted_Sum_Ranks” column from smallest to largest values.

| Locus | Clocklikeness | Average_branch_length | RF_distance | Clocklikeness_rank | RF_rank | Br_length_rank | Sum_Ranks | Weighted_Sum_Ranks |
| --- | --- | --- | --- | --- | --- | --- | --- | --- |
| uce-100 | 15.92227 | 0.026951 | 94 | 24 | 223 | 202 | 449 | 117.2 |
| uce-1006 | 17.37782 | 0.043613 | 64 | 49 | 33.5 | 32 | 114.5 | 40.8 |
| uce-10072 | 21.32363 | 0.020574 | 88 | 172 | 194.5 | 248 | 614.5 | 199.3 |
| uce-10078 | 22.8886 | 0.02996 | 78 | 214 | 127 | 166 | 507 | 182.2 |
| uce-10089 | 20.70266 | 0.027395 | 90 | 153 | 203.5 | 194 | 550.5 | 175.4 |
| uce-1012 | 19.09084 | 0.030379 | 62 | 106 | 20 | 161 | 287 | 105.3 |
| uce-10175 | 18.34999 | 0.034934 | 96 | 80 | 230.5 | 104 | 414.5 | 117.3 |
| uce-10187 | 20.14858 | 0.04019 | 82 | 135 | 154.5 | 48 | 337.5 | 112.8 |
| uce-10215 | 23.67863 | 0.033912 | 76 | 224 | 116.5 | 114 | 454.5 | 169.5 |
| uce-10222 | 20.18683 | 0.024222 | 82 | 138 | 154.5 | 227 | 519.5 | 168 |
| uce-10223 | 19.0072 | 0.023262 | 76 | 104 | 116.5 | 236 | 456.5 | 146.1 |
| uce-10227 | 17.13703 | 0.014754 | 62 | 44 | 20 | 264 | 328 | 105.2 |
| uce-1023 | 25.97093 | 0.0288 | 72 | 256 | 85 | 180 | 521 | 199 |
| uce-10230 | 23.51967 | 0.033673 | 78 | 222 | 127 | 118 | 467 | 171.8 |
| uce-10231 | 18.2774 | 0.036073 | 86 | 74 | 185 | 84 | 343 | 99.2 |
| uce-10236 | 21.26216 | 0.026444 | 72 | 168 | 85 | 207 | 460 | 163.1 |
| uce-10244 | 22.10652 | 0.034421 | 82 | 191 | 154.5 | 109 | 454.5 | 159.1 |
| uce-10245 | 21.3218 | 0.026657 | 72 | 171 | 85 | 204 | 460 | 163.7 |
| uce-10266 | 16.56071 | 0.033131 | 70 | 35 | 71.5 | 128 | 234.5 | 70.2 |
| uce-10270 | 19.77861 | 0.033558 | 68 | 125 | 58.5 | 121 | 304.5 | 110.5 |
| uce-10274 | 17.96896 | 0.034873 | 80 | 64 | 138.5 | 105 | 307.5 | 91.2 |
| uce-10286 | 26.75006 | 0.045268 | 84 | 261 | 171.5 | 23 | 455.5 | 171.7 |
| uce-1031 | 21.82849 | 0.021984 | 76 | 185 | 116.5 | 242 | 543.5 | 188.4 |
| uce-10327 | 16.33861 | 0.020435 | 64 | 30 | 33.5 | 252 | 315.5 | 97.3 |
| uce-10355 | 15.25919 | 0.037611 | 96 | 16 | 230.5 | 73 | 319.5 | 76 |
| uce-10378 | 26.13017 | 0.029784 | 80 | 259 | 138.5 | 167 | 564.5 | 207.3 |
| uce-10384 | 16.12875 | 0.027446 | 68 | 26 | 58.5 | 193 | 277.5 | 82.6 |

| | | | | | | | | |
|---|---|---|---|---|---|---|---|---|
| uce-104 | 19.8316 | 0.04548 | 94 | 128 | 223 | 21 | 372 | 114.9 |
| uce-10401 | 16.43033 | 0.02608 | 74 | 31 | 102.5 | 212 | 345.5 | 99.6 |
| uce-10412 | 15.00737 | 0.044722 | 52 | 14 | 7 | 26 | 47 | 16.2 |
| uce-10413 | 18.95182 | 0.039631 | 82 | 101 | 154.5 | 54 | 309.5 | 97.6 |
| uce-10429 | 24.44434 | 0.032681 | 102 | 240 | 244 | 137 | 621 | 209.9 |
| uce-10452 | 21.8899 | 0.0303 | 64 | 188 | 33.5 | 162 | 383.5 | 149.3 |
| uce-10492 | 17.9766 | 0.032952 | 72 | 65 | 85 | 131 | 281 | 88.8 |
| uce-1050 | 21.80789 | 0.036117 | 106 | 183 | 256 | 83 | 522 | 167.6 |
| uce-106 | 17.27326 | 0.044455 | 70 | 46 | 71.5 | 28 | 145.5 | 45.7 |
| uce-10606 | 20.19902 | 0.037865 | 62 | 139 | 20 | 68 | 227 | 93.9 |
| uce-10607 | 18.03022 | 0.027388 | 76 | 66 | 116.5 | 195 | 377.5 | 114.8 |
| uce-10608 | 20.56085 | 0.039668 | 74 | 149 | 102.5 | 53 | 304.5 | 110.9 |
| uce-10663 | 17.1089 | 0.037215 | 88 | 43 | 194.5 | 75 | 312.5 | 82.9 |
| uce-10677 | 13.17809 | 0.035453 | 70 | 5 | 71.5 | 94 | 170.5 | 45 |
| uce-10699 | 18.19674 | 0.03187 | 80 | 71 | 138.5 | 148 | 357.5 | 107.6 |
| uce-107 | 20.15378 | 0.026341 | 84 | 136 | 171.5 | 209 | 516.5 | 165 |
| uce-1071 | 20.50537 | 0.029111 | 90 | 145 | 203.5 | 177 | 525.5 | 166.3 |
| uce-10783 | 19.53473 | 0.044647 | 72 | 116 | 85 | 27 | 228 | 83.1 |
| uce-1080 | 24.21156 | 0.027051 | 92 | 238 | 214 | 199 | 651 | 221.5 |
| uce-10847 | 22.4446 | 0.020536 | 80 | 203 | 138.5 | 249 | 590.5 | 203.9 |
| uce-10852 | 21.81821 | 0.041572 | 100 | 184 | 239 | 40 | 463 | 151.8 |
| uce-10856 | 22.13231 | 0.033594 | 72 | 193 | 85 | 120 | 398 | 149.5 |
| uce-10861 | 19.07893 | 0.042688 | 64 | 105 | 33.5 | 36 | 174.5 | 70 |

### Supplementary figures

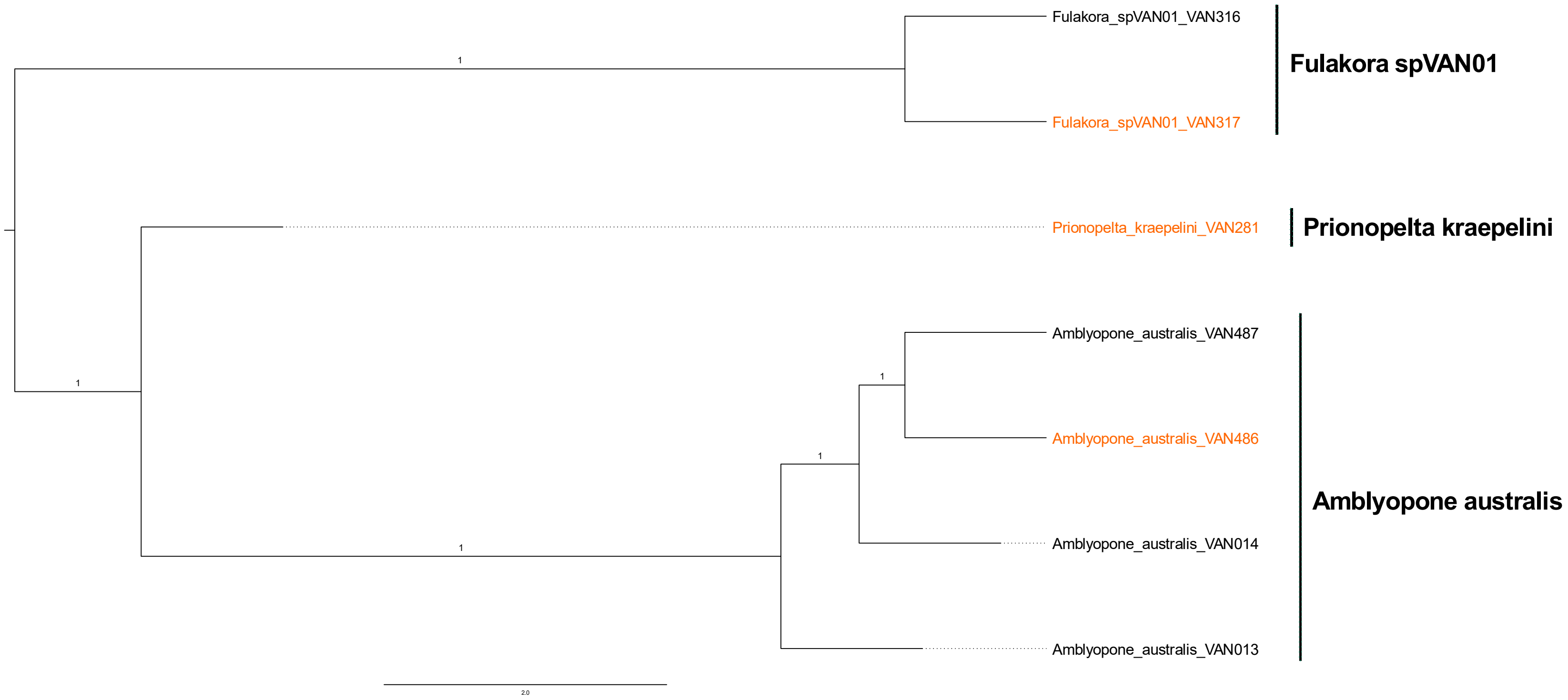


**Figure S1:** Population-level UCE phylogeny of Vanuatuan Amblyoponinae ant species. The phylogeny is rooted using a mid-point root. Orange-colored tips are samples that were included in the species-level time-calibrated phylogeny (Figure S8). The bolded text is the final taxon decision. LPP support values from ASTRAL are shown for every branch. See Tables S1 & S3 for individual sample information.

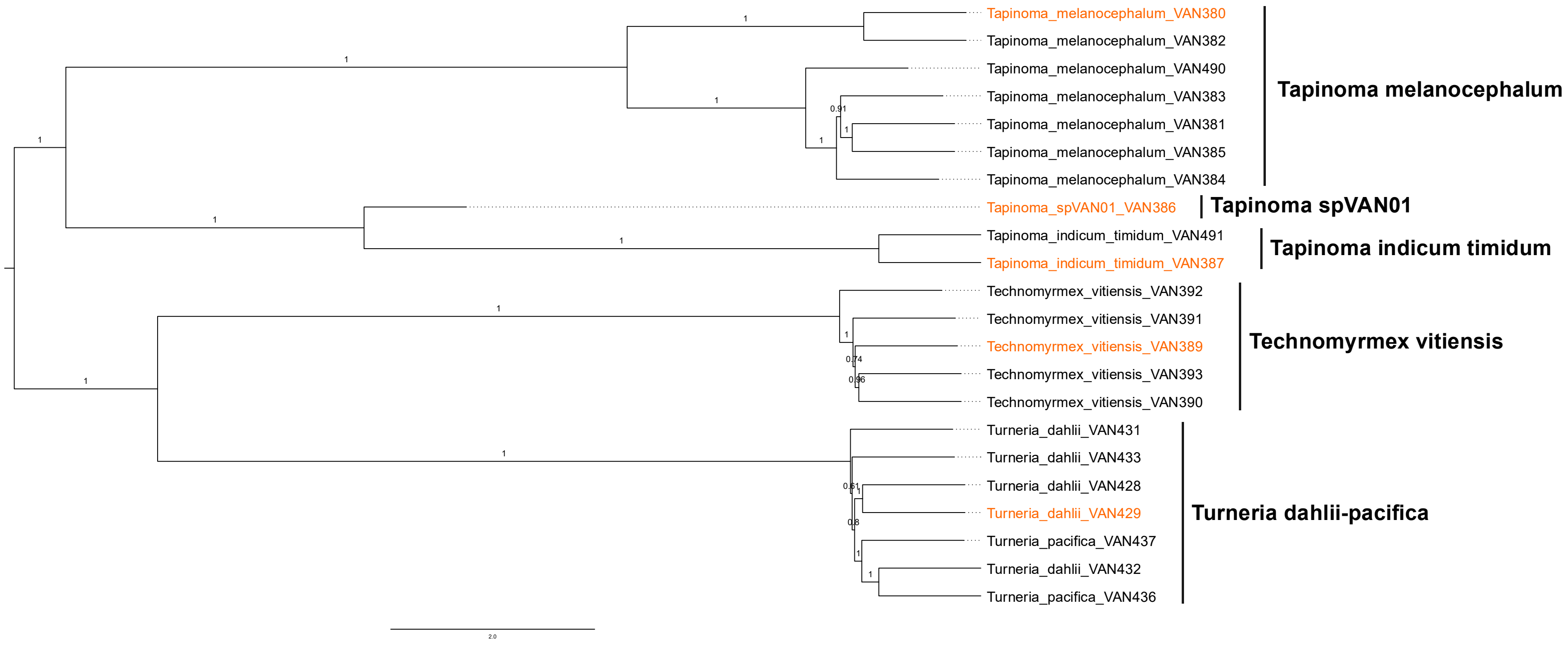


**Figure S2:** Population-level UCE phylogeny of Vanuatuan Dolichoderinae ant species. The phylogeny is rooted using a mid-point root. Orange-colored tips are samples that were included in the species-level time-calibrated phylogeny (Figure S8). The bolded text is the final taxon decision. LPP support values from ASTRAL are shown for every branch. See Tables S1 & S3 for individual sample information.

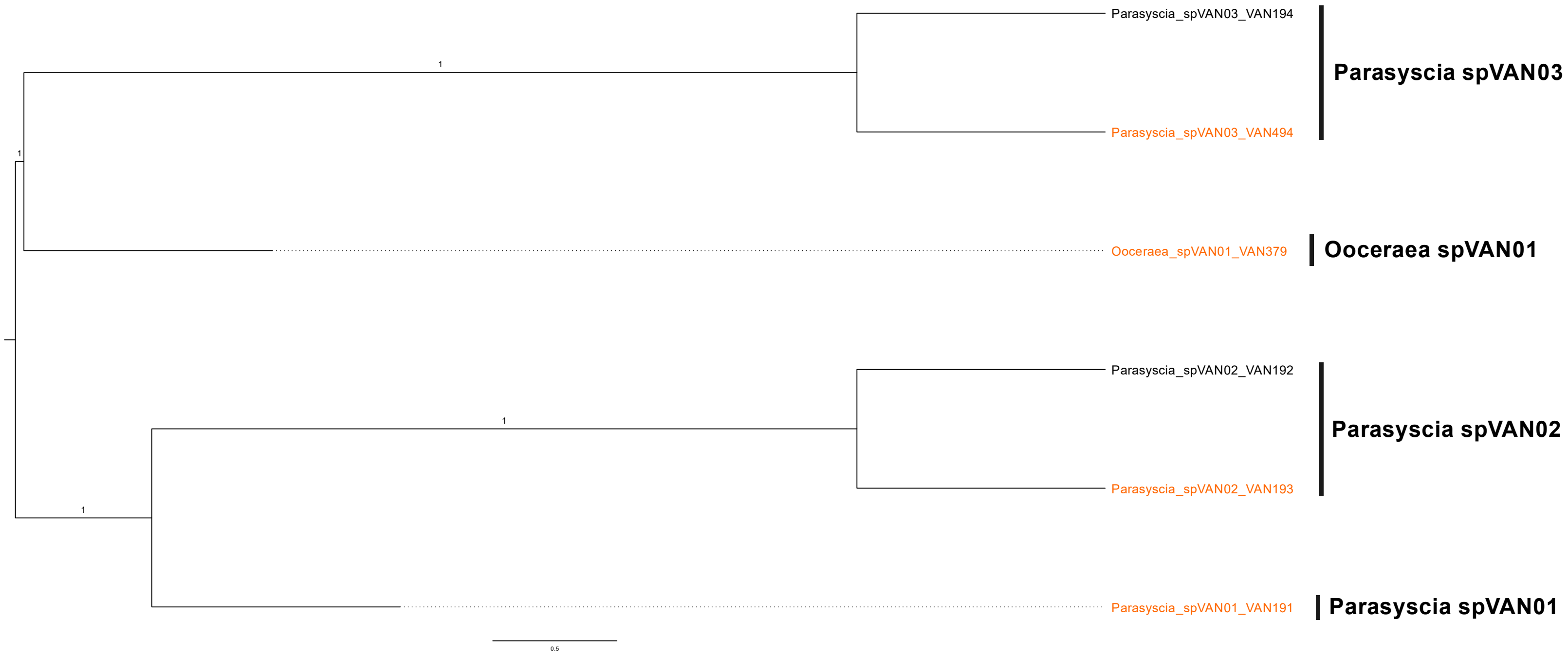


**Figure S3:** Population-level UCE phylogeny of Vanuatuan Dorylinae ant species. The phylogeny is rooted using a mid-point root. Orange-colored tips are samples that were included in the species-level time-calibrated phylogeny (Figure S8). The bolded text is the final taxon decision. LPP support values from ASTRAL are shown for every branch. See Tables S1 & S3 for individual sample information.

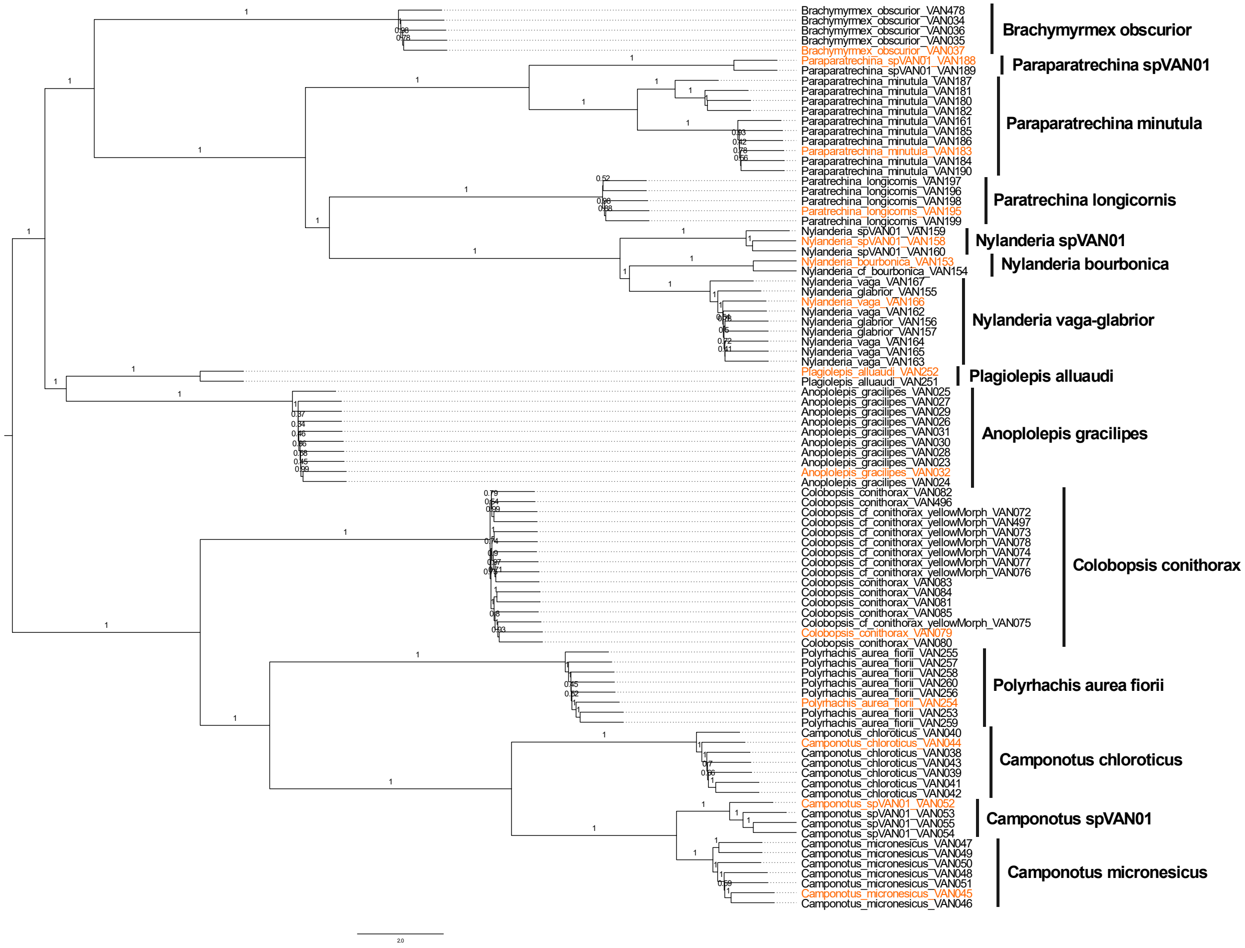


**Figure S4:** Population-level UCE phylogeny of Vanuatuan Formicinae ant species. The phylogeny is rooted using a mid-point root. Orange-colored tips are samples that were included in the species-level time-calibrated phylogeny (Figure S8). The bolded text is the final taxon decision. LPP support values from ASTRAL are shown for every branch. See Tables S1 & S3 for individual sample information.

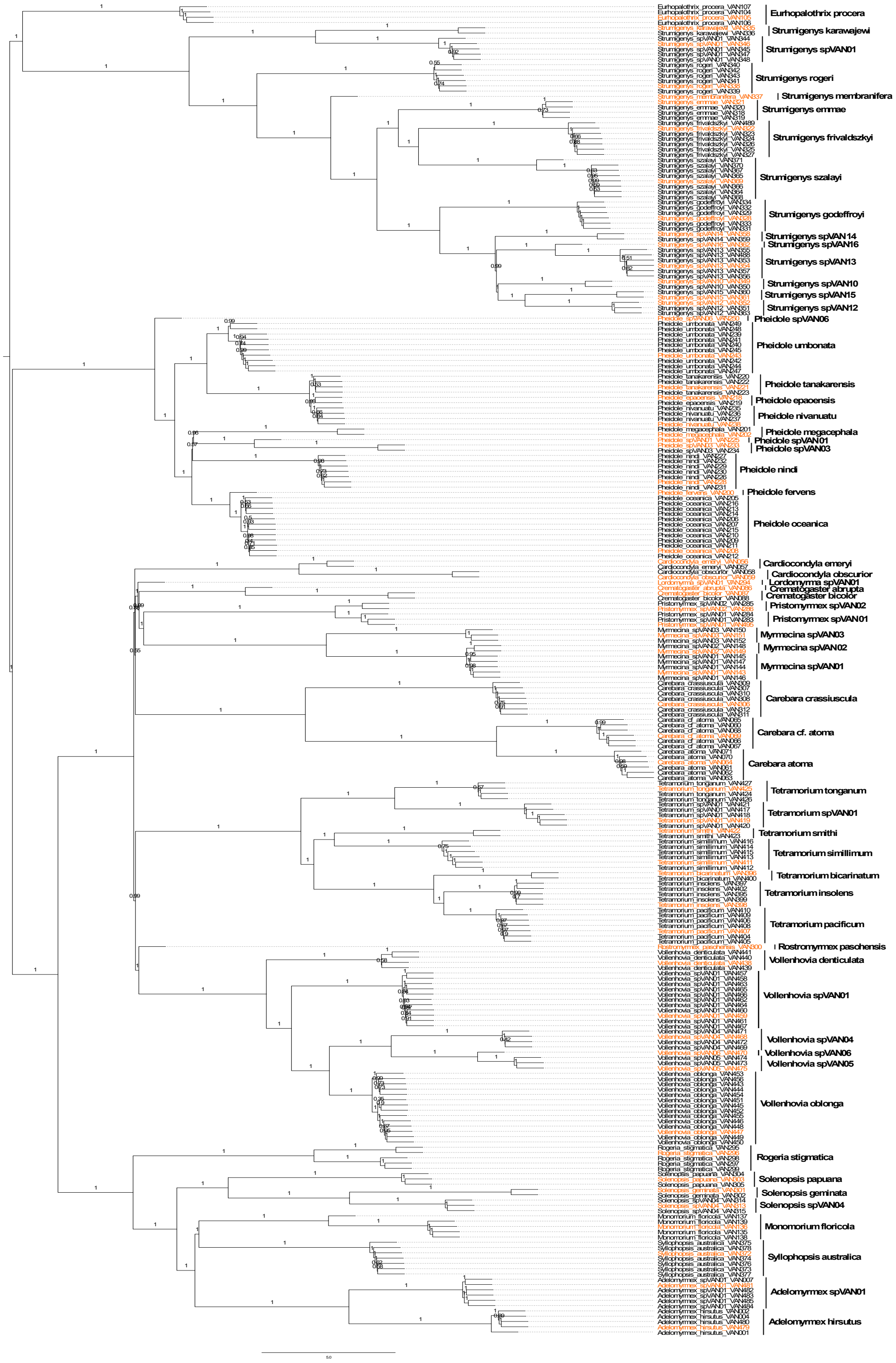


**Figure S5:** Population-level UCE phylogeny of Vanuatuan Myrmicinae ant species. The phylogeny is rooted using a mid-point root. Orange-colored tips are samples that were included in the species-level time-calibrated phylogeny (Figure S8). The bolded text is the final taxon decision. LPP support values from ASTRAL are shown for every branch. See Tables S1 & S3 for individual sample information.

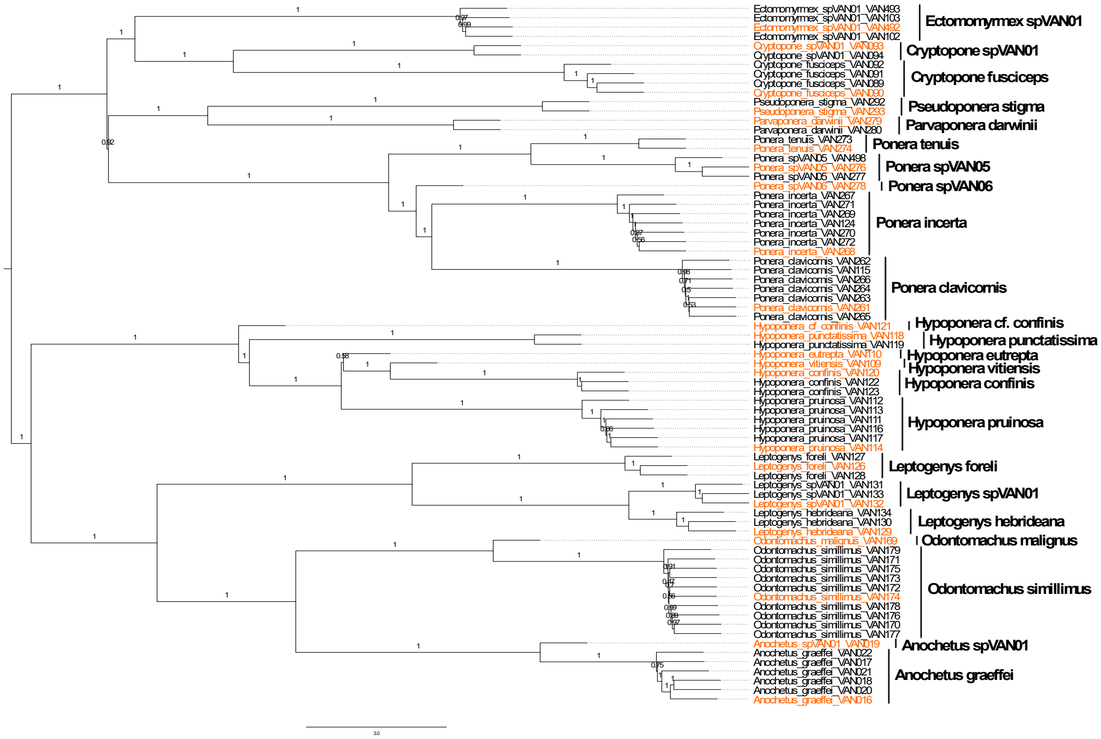


**Figure S6:** Population-level UCE phylogeny of Vanuatuan Ponerinae ant species. The phylogeny is rooted using a mid-point root. Orange-colored tips are samples that were included in the species-level time-calibrated phylogeny (Figure S8). The bolded text is the final taxon decision. LPP support values from ASTRAL are shown for every branch. See Tables S1 & S3 for individual sample information.

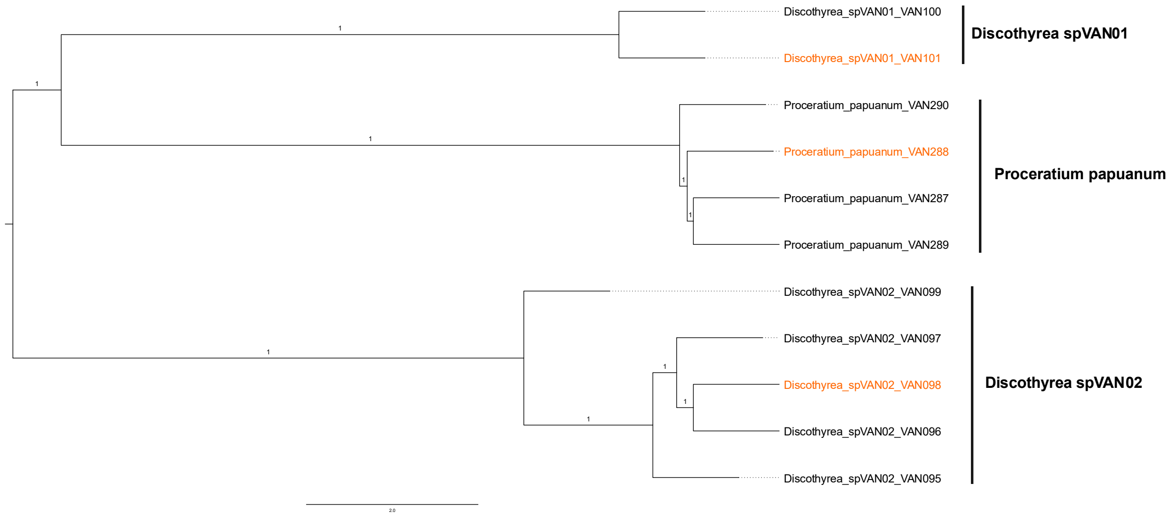


**Figure S7:** Population-level UCE phylogeny of Vanuatuan Proceratiinae ant species. The phylogeny is rooted using a mid-point root. Orange-colored tips are samples that were included in the species-level time-calibrated phylogeny (Figure S8). The bolded text is the final taxon decision. LPP support values from ASTRAL are shown for every branch. See Tables S1 & S3 for individual sample information.

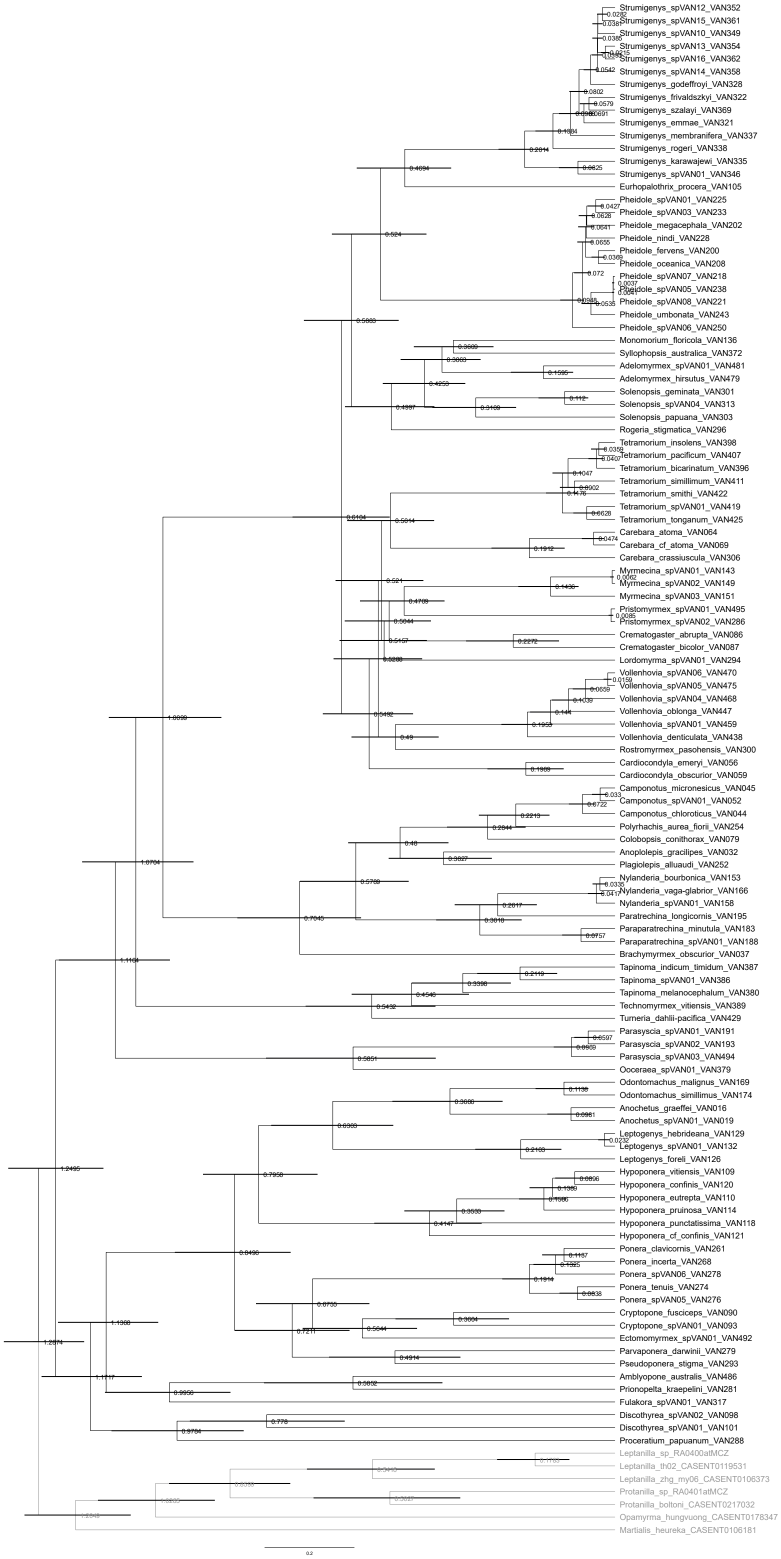


**Figure S8:** Species-level and time-calibrated UCE phylogeny of Vanuatuan ant species with outgroup samples in grey. Node labels are divergence times in a 100-million-year scale. Node bars indicate the 95% highest posterior density. See Tables S1 & S3 for individual sample information.

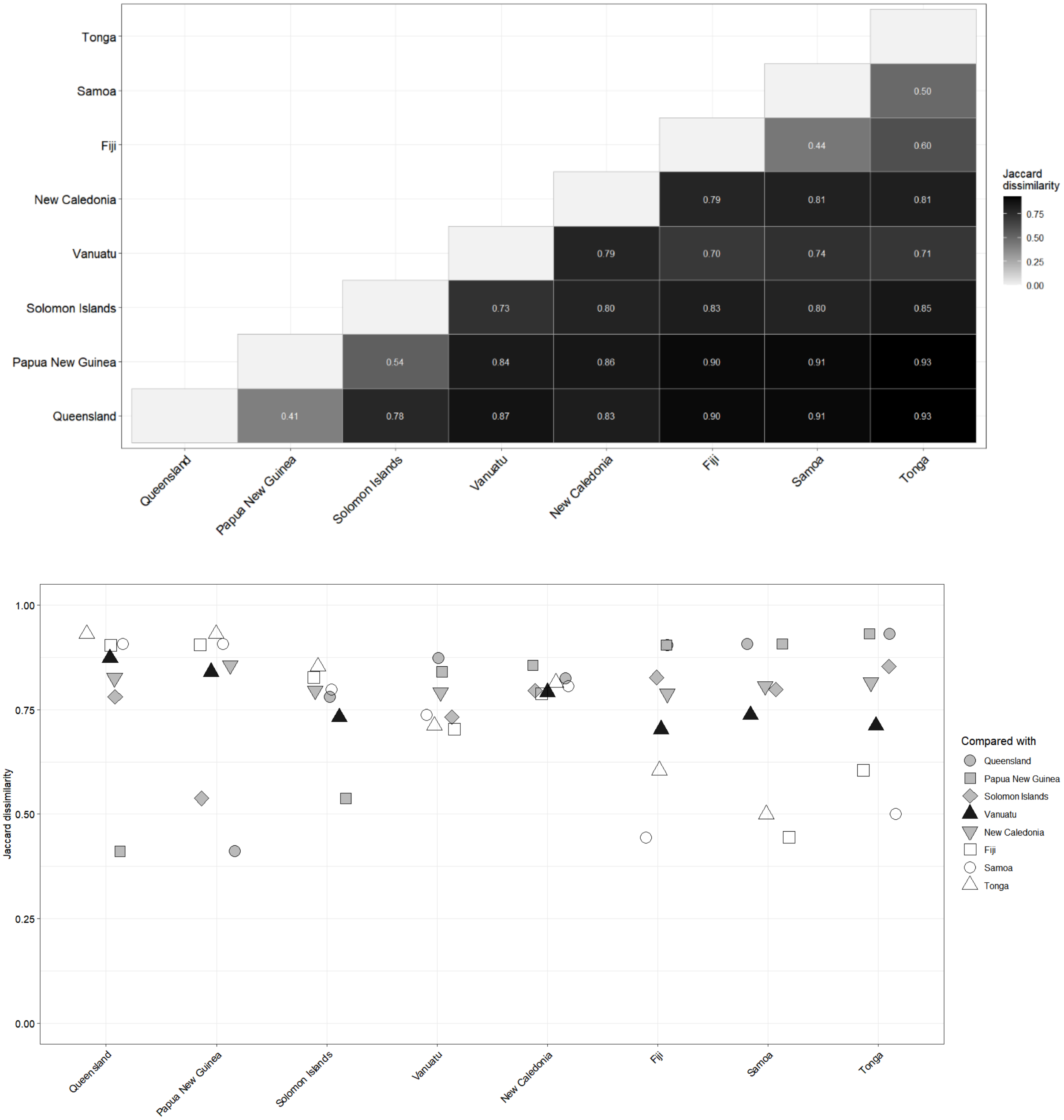


**Figure S9:** Jaccard dissimilarity across southwestern Pacific regions using widespread native ant species with darker cells showing increasingly different assemblages (top). Dot plot of the same Jaccard dissimilarity matrix with Vanuatu comparisons indicated by a black triangle (bottom). Value of 1 indicates total assemblage dissimilarity and 0 indicates complete similarity. See Appendix S1, Dataset S2 for the underlying ant species dataset across regions.
